# BreWeRY: fast and accurate ancient DNA mapping using a Burrows-Wheeler encoding of RYmers

**DOI:** 10.64898/2026.11.28.769906

**Authors:** Gabriel Renaud

## Abstract

**Summary:** Many ancient DNA studies align reads with `bwa aln` and high-sensitivity parameters, which treat damage as any other mismatch. We present BreWeRY, which reproduces `bwa aln`’s search on a Burrows-Wheeler index of RYmers, purine/pyrimidine sequences impervious to deamination, and verifies candidates with a damage model estimated from the reads. On nine GRCh38 simulations, it was 2.3 to 3.2 times faster than `bwa aln -n 0.01 -o 2 -l 16500`, even placed 0.47% more endogenous reads correctly with a mapping quality of at least 25, and recovered the damage pattern twice as closely with medium and high damage. With high damage, it aligned more bacterial reads, yet under one in 10,000. It needs no GPU and 6.4 GB of memory on GRCh38, and was 7 times faster on the giant sequoia. On three ancient teeth, it mapped as many reads on two and 10.3% more on the most damaged.

**Availability and implementation:** BreWeRY is written in C++17 and released under the GPLv3 at https://github.com/grenaud/brewery (commit 16a9bed).

**Supplementary information:** Supplementary data are provided with this preprint.

## 1 Introduction

After the death of an organism, its DNA breaks into short molecules and its cytosines deaminate into uracils, mostly in the single-stranded overhangs at the ends of the molecules. In double-stranded libraries, this results in an excess of C to T substitutions at the 5’ end and of G to A substitutions at the 3’ end of the reads (Briggs et al., 2007). Furthermore, ancient DNA (aDNA) extracts are generally dominated by environmental DNA, mostly bacterial (Carpenter et al., 2013).

Many aDNA studies align their reads with `bwa aln` (Li and Durbin, 2009) and the parameters “`-n 0.01 -o 2 -l 16500`”, which allow more differences than the defaults and disable seeding, since the seed region is where damage accumulates (Oliva et al., 2021; Schubert et al., 2012). Bowtie2 (Langmead and Salzberg, 2012) with sensitive presets has been proposed as a faster alternative (Poullet and Orlando, 2020), and `bwa aln` has been ported to GPUs (Sharif et al., 2026). These aligners, however, score a C to T or a G to A like any other mismatch. Most of the budget of differences is, therefore, spent on damage, and reads that also carry true differences to the reference tend to be discarded. Damage-aware scores have been proposed (Heide and Kelso, 2025; Kerpedjiev et al., 2014), but these aligners search an index built on the four bases, in which a damaged base still requires a difference in the search.

We present BreWeRY, an aligner for aDNA that searches a Burrows-Wheeler index built on a two-letter alphabet of purines and pyrimidines. Seeds that tolerate transitions have long been used in homology search (Noé and Kucherov, 2004). Sequences written in this alphabet, RYmers (A and G become R, C and T become Y), were introduced in CarpeDeam (Kraft et al., 2025) for the de novo assembly of heavily damaged ancient metagenomes, and were then used by SAFARI, built on vg giraffe (Sirén et al., 2021), for pangenome mapping (Rubin et al., 2025) and by strobealign (Tolstoganov and Sahlin, 2026). SAFARI and strobealign-HRY use RYmers for their seeds only, while BreWeRY runs its whole search on them. Since deamination does not change the class of a base, damage does not consume the budget of differences of the search.

## 2 Methods

### 2.1 Search on the RY index

BreWeRY follows the algorithm of `bwa aln` (Li and Durbin, 2009). Its index is the Burrows-Wheeler transform of the RY image of both strands of the reference (see Supplementary Section S1.1). The reverse complement of a read is searched backward with the bounded best-first backtracking of `bwa aln` or, by default, with a search with exact pieces (Kucherov et al., 2016) that returns the same hits. Since a transition does not change the RY class of a base, the search only counts transversions, read Ns and gaps. Their budget *k*_*RY*_ is computed with the Poisson tail that `bwa aln` uses for its budget of differences *D*, at a rate of 0.005 RY differences per base, and is at most *D*. Damage never consumes it (see Supplementary Section S1.2).

### 2.2 Verification and damage score

Every candidate position is compared with the 2-bit reference in nucleotide space. A “C to T” or a “G to A” is a damage event at distance *x* from the molecule end where this type of damage is raised. It costs min(*s*_*mm*_, round(−10 log_10_ *δ* (*x*))), with

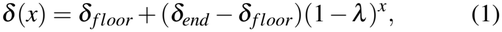

while other mismatches and gaps cost as in `bwa aln`, multiplied by 10 so that scores are on the phred scale (a mismatch costs *s*_*mm*_ = 30). An alignment is accepted if its non-damage differences fit within *D* and if either all its differences fit within *D*, as in `bwa aln`, or its number of damage events *d* is plausible under the model, *P*(*X ≥ d*) *≥ fnr*, where *X* is the Poisson-binomial number of damage events over the reference C and G of the alignment and *fnr* is the `-n` fraction (see Supplementary Section S1.3).

### 2.3 Damage model estimated from the reads

In its current form, by default, (*δ*_*end*_, *λ, δ* _*floor*_) are estimated by maximum likelihood from the C to T and G to A events of unique alignments with a mapping quality of at least 25. Reads are first aligned with a fixed model (*δ*_*end*_ = 0.3, *λ* = 0.1, *δ* _*floor*_ = 0.1), and further reads at each estimate until it converges; every read is then aligned at the final estimate. Below 10,000 informative reads, the fixed model is used, a potential limitation for small libraries (see Supplementary Section S1.5).

### 2.4 Mapping quality and work budget

As in `bwa samse`, the mapping quality is computed from the number of loci at the best score and within one mismatch of it. A locus that differs from the read only by damage events therefore counts as a suboptimal hit (see Supplementary Section S1.4). A unique hit whose non-damage mismatches use the whole budget *D* gets a mapping quality of 0 instead of the 25 of bwa (kept with `–bwa-compat` ), since this class held no correctly placed read on development data (see Supplementary Section S2.7). Each read has a work budget of 2^22^ units of about one candidate position (near-homopolymers on the RY alphabet can have 10^7^), beyond which it is reported at its best locus so far with a mapping quality of 0, or unmapped; on development data, this changed at most 0.02% of the reads with a mapping quality of at least 25 (see Supplementary Section S2.6).

### 2.5 Implementation

BreWeRY is written in C++17 and uses htslib (Bonfield et al., 2021). Its output does not depend on the number of threads. BreWeRY reads BAM, SAM, CRAM, FASTQ or FASTA from a file, the standard input or a file descriptor, including the merged reads and pairs written by leeHom (Renaud et al., 2014), and writes SAM or BAM with the tags of `bwa samse` and `sampe` . By default, it uses `-n 0.02 -o 2 -l 16500`, since its budget need only cover divergence and sequencing errors.

### 2.6 Benchmark

We simulated nine datasets from GRCh38 with three levels of divergence (7 *×*10^−4^, 8 *×*10^−4^ and 1.5 *×*10^−3^ substitutions per site, as for a present-day Eurasian, a 45,000-year-old Eurasian and a Neanderthal) and three empirical damage profiles (low: Ust’-Ishim, medium: cth842, high: ATP2). Each dataset has 2,000,000 endogenous and 8,000,000 bacterial molecules, simulated with gargammel (Renaud et al., 2017) and ART (Huang et al., 2012) and merged with leeHom. Nine datasets each from yeast and the giant sequoia (highest divergences ten and 2.7 times that of a Neanderthal) and from T2T-CHM13 are in the Supplement (see Supplementary Section S3). We also aligned to GRCh38 4,000,000 reads of each of three teeth (Hansen et al., 2017), from two historical individuals from Denmark (about 1650 to 1850 AD) and a Viking Age individual, with C to T frequencies at the first base of 0.15, 0.18 and 0.31 (Hansen et al., 2017; see Supplementary Section S3.2). We compared BreWeRY with `bwa aln` v0.7.19 with default and aDNA parameters, Bowtie2 v2.5.5 (`–end-to-end –sensitive`, Poullet and Orlando, 2020) and strobealign-HRY v0.18.0-alpha with the parameters its authors recommend for aDNA (`-k 17 -s 15` ) and their filter on the alignment score (Tolstoganov and Sahlin, 2026) (see Supplementary Section S3.3). An endogenous read was placed correctly if its start or end was within 10 bp of the truth. The damage pattern of the aligned reads was measured with bam2prof. Every aligner had six threads on GRCh38, and the CPU time (user plus system) is our main measure of speed; to compare the algorithms themselves, every main aligner was also run with a single thread on 500,000 reads of three datasets (see Supplementary Section S3.4).

## 3 Results

### 3.1 Simulated data

On GRCh38, damage was the main source of differences to the reference: with the medium and high damage profiles, it caused 0.51 and 0.97 differences per read on average, against at most 0.084 for divergence and 0.013 for sequencing errors (see Supplementary Figure S5). Over the nine datasets, BreWeRY placed 85.3% of the endogenous reads correctly with a mapping quality of at least 25, against 84.9% for `bwa aln -n 0.01 -o 2 -l 16500`, 84.2% for `bwa aln` with default parameters, 78.7% for Bowtie2 and 78.2% for strobealign-HRY (Figure 1b), whose mapping qualities may be on another scale, but with a threshold of 1 it placed 89.0% of the reads correctly and 437,759 wrongly, against 89.1% and 60,407 for `bwa aln` and 89.7% and 58,564 for BreWeRY (see Supplementary Section S4.6). The gain over `bwa aln` with aDNA parameters grew with damage, from 2,247 reads over the three datasets with low damage to 42,998 with high damage, where BreWeRY placed correctly 76.3% of the reads with four damage events or more, against 64.6% (see Supplementary Figure S7). It placed fewer reads wrongly with high and medium damage (0.89 against 1.73, and 0.23 against 0.26 per 10,000), and slightly more with low damage (0.03 against 0.02; Figure 1c). BreWeRY aligned 612 bacterial reads against 490: fewer with low damage (51 against 202) and more with high damage (391 against 116; Figure 1d). These counts depend on the threshold: `bwa aln` gives a mapping quality of 25 to the 103,218 unique hits whose mismatches use its whole budget of differences, which a threshold of 30 removes. At 30, BreWeRY still placed more reads correctly (85.3% against 84.3%), but more wrongly (670 against 465) and aligned more bacterial reads (612 against 204; Supplementary Figure S11).

**Figure 1:**
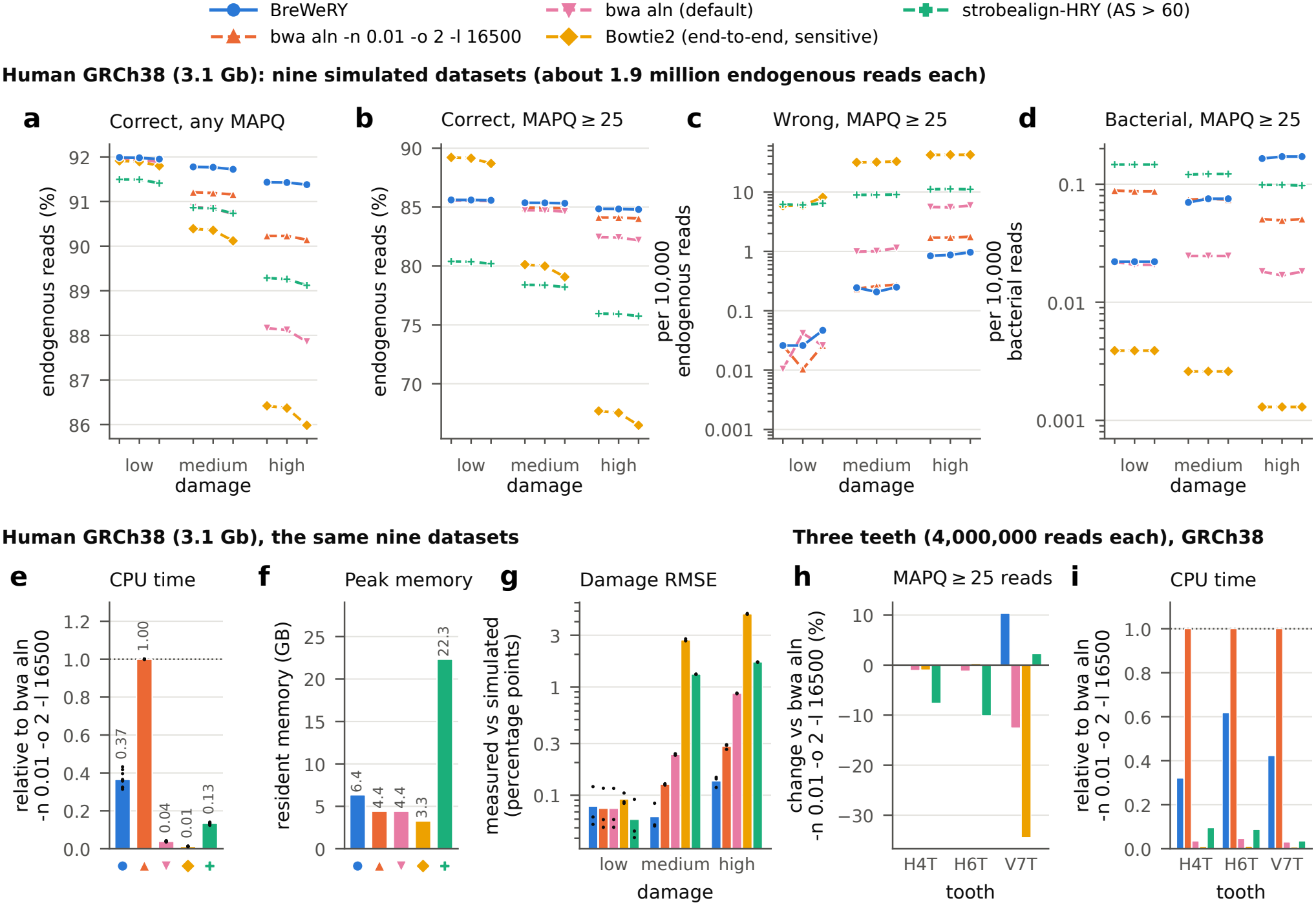
Five aligners on GRCh38. (a to g) Nine simulated datasets, grouped in a to d by damage profile, with the divergence rising within each group (present-day Eurasian, 45,000-year-old Eurasian, Neanderthal). Endogenous reads placed correctly (a) whatever their mapping quality (MAPQ) and (b) with a MAPQ of at least 25. (c) Endogenous reads placed wrongly and (d) bacterial reads aligned with a MAPQ of at least 25 (log scale; 0 would be drawn at 0.001). With low damage, several aligners give nearly the same values, so that their markers overlap; no aligner is omitted. (e) CPU time relative to `bwa aln -n 0.01 -o 2 -l 16500` (bars: mean; dots: datasets). (f) Peak resident memory (maximum over the datasets). (g) Root mean square error between the damage pattern of the reads aligned with a MAPQ of at least 25 and the simulated profile, over 20 positions from each end (bars: mean of the three divergence levels; dots: the levels). (h, i) Three ancient teeth: (h) change in the number of reads mapped with a MAPQ of at least 25 relative to `bwa aln -n 0.01` `-o 2 -l 16500`, which is the zero line, and (i) CPU time relative to it. strobealign-HRY: alignment score above 60 (Tolstoganov and Sahlin, 2026), `-k 17 -s 15` . The values are given in Supplementary Table S16 and Supplementary Section S4.12.

BreWeRY required 0.37 times the CPU time of `bwa aln` with aDNA parameters (Figure 1e), including the estimation of the damage model, and 0.39 times with a single thread (see Supplementary Section S4.4). Bowtie2 and strobealign-HRY, which use seeds, required 0.01 and 0.13 times. The peak memory of BreWeRY was 6.4 GB, against 4.4 GB for `bwa aln` (Figure 1f).

The damage pattern of the aligned reads is used to authenticate aDNA, and with medium and high damage the pattern measured on the alignments of BreWeRY was the closest to the simulated one, with a root mean square error half that of `bwa aln` with aDNA parameters (0.06 against 0.13, and 0.14 against 0.28 percentage points). With low damage, the two were similar (0.08 and 0.08). With high damage, Bowtie2, which lost the most damaged reads, reached 4.71, and strobealign-HRY 1.70 (Figure 1g).

On yeast, with up to ten times the divergence of a Neanderthal, BreWeRY placed more reads correctly than `bwa aln` in total, but fewer on five of the nine datasets, and more wrongly (0.21 against 0.14 per 10,000), and its damage pattern was further from the simulated one (0.50 against 0.37 with high damage), consistent with C to T caused by divergence being scored as damage (see Supplementary Section S4.9). On the giant sequoia (8.1 Gb) and on T2T-CHM13, aligned with 16 threads, it placed more reads correctly than `bwa aln` (110,449 and 65,521 more) and fewer wrongly in total, with a damage pattern closer to the simulated one with medium and high damage, in 0.14 and 0.33 times its CPU time (see Supplementary Sections S4.10 and S4.11). Other settings and thresholds are in Supplementary Section S4.

On GRCh38, the mapping qualities of BreWeRY were conservative in every range, unlike those of the other aligners, and it lost more than `bwa aln` of the 841 reads with three or more divergence substitutions (71.9% against 80.3% placed correctly; see Supplementary Section S4.13).

### 3.2 Ancient teeth

On the most damaged tooth, V7T, BreWeRY mapped 1,186,976 reads with a mapping quality of at least 25, against 1,076,004 for `bwa aln` with aDNA parameters (Figure 1h), in 0.42 times its CPU time (Figure 1i); as these reads have no truth, part of the difference may be spurious. Reads mapped by BreWeRY alone were slightly richer in GC than those mapped by `bwa aln` alone (by 1.9 to 2.8 percentage points), which changed the coverage by GC only on V7T, where they were 10.5% of the mapped reads (see Supplementary Section S4.14). On H4T and H6T, both mapped about as many reads, BreWeRY in 0.32 and 0.62 times the CPU time, and every aligner identified the three individuals as male (see Supplementary Section S4.12).

## 4 Discussion

Since damage was the main source of differences in our simulations with medium and high damage, the budget of differences should be spent on what damage cannot explain, and we recommend aligning aDNA with an aligner that scores damage apart from other differences.

Several limitations should be noted (see Supplementary Section S5). First, the divergence we simulated only includes substitutions, the bacterial reads carried the same damage as the endogenous reads, and the teeth have no truth. Second, BreWeRY aligned more bacterial reads than `bwa aln` with high damage and at a mapping-quality threshold of 30 (612 against 204), and placed more endogenous reads wrongly with low damage, on yeast and at a threshold of 30, though under 0.4 per 10,000. Third, its default budget of differences is smaller than that of `bwa aln` with aDNA parameters, and reads with more true differences are lost, as at the highest divergence on yeast, where `–adna` recovered most of them. Fourth, the damage model is estimated once per input, so that libraries with different treatments should be aligned separately, the fixed model is used below 10,000 informative reads, and a C to T caused by divergence cannot be told apart from damage. Lastly, BreWeRY remains slower than seeded aligners.

In conclusion, an index built on RYmers, combined with a damage model estimated from the reads, aligned aDNA in 0.37 times the CPU time of `bwa aln` with aDNA parameters while placing more endogenous reads correctly on every GRCh38 and T2T-CHM13 dataset, with a damage pattern closer to the simulated one with medium and high damage on GRCh38, T2T-CHM13 and the giant sequoia.

## Acknowledgements

BreWeRY builds on `bwa aln`, developed by Heng Li and Richard Durbin (Li and Durbin, 2009), whose backtracking search it reimplements. Some of the ideas in BreWeRY came from Udo Stenzel (Max Planck Institute for Evolutionary Anthropology, Leipzig), for example converting the reads to BAM and trimming them while mapping. We thank Ivan Tolstoganov for recommending the parameters of strobealign-HRY, and the Digital Research Alliance of Canada and Université Laval for computing resources. While the original idea is from the author, the code of BreWeRY was written with Claude (Anthropic) under the author’s direction, and the author verified the main results independently.

## Funding and availability

G.R. is funded by Université Laval. The scripts of this study (simulation, alignment, evaluation and figures) are in `manuscript/pipeline` in the repository, with the substitutions of each genome as VCF files.

