## Supplementary Material for "BreWeRY: fast and accurate ancient DNA mapping using a Burrows-Wheeler encoding of RYmers"

#### Contents

**S1 The BreWeRY algorithm** **3**
- S1.1 The RY FM-index 3
- S1.2 Inexact search on the RY alphabet 5
- S1.3 Verification, damage scoring and acceptance 7
- S1.4 Best hit, repeats and mapping quality 8
- S1.5 Estimation of the damage model from the reads 10
- S1.6 Implementation and complexity 11

**S2 Defaults, development choices and validation** **12**
- S2.1 Index 12
- S2.2 Budgets of differences 13
- S2.3 Choice of the fixed damage model 13
- S2.4 Accuracy and limits of the estimate 13
- S2.5 Input, output and multithreading 14
- S2.6 Per-read work budget 14
- S2.7 Mapping quality of a unique hit at the edge of the budget 15
- S2.8 Tests 15

**S3 Benchmark design** **16**
- S3.1 Simulated data 17
  - S3.1.1 Reference genomes 17
  - S3.1.2 Divergence between the sample and the reference 18
  - S3.1.3 Molecules 21
  - S3.1.4 Damage 22
  - S3.1.5 Sequencing and merging 23
- S3.2 Empirical data 24
- S3.3 Aligners, versions and command lines 25
- S3.4 Evaluation 27
- S3.5 Reproducibility 29

**S4 Results** **29**
- S4.1 Damage is the main source of differences to the reference 29
- S4.2 Endogenous reads placed correctly 30
- S4.3 Bacterial reads and computational cost 35

**S5 Extended discussion 70**

### S1 The BreWeRY algorithm

This section describes BreWeRY as benchmarked (git commit `16a9bed`) and gives the details of the algorithm summarized in Section 2 of the main text. The development choices behind the default values, the per-read work budget and the validation are described in Supplementary Section S2.

BreWeRY follows the algorithm of `bwa aln` (Li and Durbin, 2009). The reverse complement of a read is matched against the prefix trie of the reference by a bounded backtracking search, simulated by backward search on an FM-index (Ferragina and Manzini, 2000), and the suffix array intervals found are turned into alignments. We write bwa for the package and `bwa aln`, `bwa samse` and `bwa sampe` for its programs.

BreWeRY departs from `bwa aln` at two points. First, the index is built on the purine/pyrimidine (RY) image of the reference (Cornish-Bowden, 1985). The search, therefore, does not see transitions and does not spend its budget of differences on C to T and G to A substitutions caused by deamination. Second, since the RY alphabet hides every transition, each candidate locus is verified in DNA space. There, substitutions that can be explained by deamination are scored with a damage probability that depends on their position in the molecule. Penalties are those of `bwa aln` multiplied by 10. Scores are then on the phred scale, a mismatch (30) being an event of probability $10^{-3}$, and the cost of a damage event can lie between 0 and the cost of a mismatch. Symbols are listed in Table S1.

#### S1.1 The RY FM-index

Let $F$ be the forward reference, its contigs concatenated and packed by the code of `bwa index` (2 bits per base, A=0, C=1, G=2, T=3), so that coordinates are those of bwa, and let $\bar{F}$ be its reverse complement. The RY class of a base is the lowest bit of its code, 0 for a purine (R: A or G) and 1 for a pyrimidine (Y: C or T). The indexed text is

$$T = RY(F) \cdot RY(\bar{F}) \cdot \$, \tag{S1}$$

of length $n + 1$ with $n = 2|F|$. As in bwa from version 0.6 onward, $T$ holds both strands, so that a single backward search finds the hits on both. RY suffixes are not sorted in the order of DNA suffixes, so the index has its own transform and suffix array samples, and no DNA FM-index is built.

Following Li and Durbin (2009), let $\mathrm{SA}(i)$ be the start of the $i$-th smallest suffix of $T$ in the order $\$ < \mathrm{R} < \mathrm{Y}$ (rows $i = 0, \ldots, n$) and $B[i] = T[\mathrm{SA}(i) - 1]$ the Burrows-Wheeler transform (Burrows and Wheeler, 1994), with $B[\rho] = \$$ at the row $\rho$ for which $\mathrm{SA}(\rho) = 0$. The transform is built by the algorithms of bwa, unchanged, on the binary text: SA-IS (Nong et al., 2011) when $n \leq 5 \times 10^7$ and otherwise the construction of Hon et al. (2007), as implemented in `bwt_gen` of bwa. Let $C(a)$ be the number of symbols of $T[0..n - 1]$ (the $\$$ excluded) smaller than $a$, and $O(a, i)$ the number of occurrences of $a$ in $B[0..i]$. Then $C(\mathrm{R}) = 0$ and, since $T$ is closed under reverse complement, $C(\mathrm{Y}) = n/2$.

The transform is stored with one bit per row (1 for Y) in blocks of 64 bytes. Each block holds the number of Y in the previous blocks followed by 448 rows in seven 64-bit words. $O(\mathrm{Y}, i)$ is the count stored in the block of row $i$ plus the population counts of its words up to row $i$, the last one masked (the code counts all seven words, to avoid branches), and $O(\mathrm{R}, i) = i + 1 - O(\mathrm{Y}, i) - [i \geq \rho]$. A rank query, therefore, reads a single cache line, and the transform takes about 8/7 bits per symbol, against 4 bits per symbol for the DNA transform of bwa.

As in Li and Durbin (2009), the suffix array interval $[\underline{k}(X), \overline{k}(X)]$ of a string $X$ over $\{\mathrm{R}, \mathrm{Y}\}$ is the range of rows whose suffixes start with $X$. Each such interval is a node of the prefix trie of $T$,

**Table S1:** Notation used in Supplementary Sections S1 and S2. Default values are given in parentheses.

| Symbol | Definition |
| --- | --- |
| $F$, $\bar{F}$ | forward reference (contigs concatenated) and its reverse complement |
| $T$, $n$ | indexed text $RY(F) \cdot RY(\bar{F}) \cdot \$$, and $n = 2\lvert F\rvert$ |
| $\mathrm{SA}(i)$, $B[i]$, $\rho$ | suffix array, RY Burrows-Wheeler transform, row of \$ |
| $C(a)$, $O(a, i)$ | symbols of $T[0..n-1]$ smaller than $a$, occurrences of $a$ in $B[0..i]$ |
| $[\underline{k}(X), \overline{k}(X)]$ | suffix array interval of an RY string $X$ |
| $s_{SA}$, $b$ | suffix array sampling interval (8 for a human genome), bits per sample |
| $W$, $L$ | search string (reverse complement of the read) and its length |
| $D$ | difference budget of `bwa aln` (`-n`), DNA space |
| $fnr$ | tail threshold of `-n` (0.02) |
| $k_{RY}$, $\epsilon$ | budget of RY differences (transversions, read Ns, gap opens and extensions), rate of RY differences per base from which it is derived (`-ry-err`, 0.005) |
| $\beta(i)$ | lower bound on the differences in $W[0..i]$ (the D array of `bwa aln`) |
| $o$, $e$, $i_{end}$ | maximum gap opens (`-o`, 2) and extensions (`-e`, 6), no indel within $i_{end}$ bases of a read end (`-i`, 5) |
| $N_R$ | no suboptimal locus is counted above $N_R$ best loci (`-R`, 30) |
| $s_{mm}, s_{go}, s_{ge}$ | mismatch, gap open and gap extension penalties (30, 110 and 40) |
| $r$, $S$ | RY score of a search path, DNA score of an alignment |
| $n_{ins}$, $n_{del}$, $L_{ref}$ | inserted and deleted bases of a path, reference span $L + n_{del} - n_{ins}$ |
| $d$, $m$ | damage events (reference C read as T, G read as A), sites that can carry damage |
| $n_{other}$ | mismatches not explained by damage (transversions, T to C, A to G, read N) |
| $n_{tv}$ | transversions and read Ns |
| $n_{diff}$ | non-damage differences, $n_{other} + n_{go} + n_{ge}$ |
| $\delta(x)$ | probability of a damage event at distance $x$ from the end where it is raised |
| $\delta_{end}, \lambda, \delta_{floor}$ | parameters of the positional model (estimated; fixed model 0.3, 0.1 and 0.1) |
| $s^*$, $n^*_{diff}$ | best DNA score of a read, largest $n_{diff}$ of an alignment scoring $s^*$ |
| $c_1$, $c_2$ | loci scoring $s^*$, other loci in the reporting window |
| $\theta$, $\tau$, $N_{min}$ | $(\delta_{end}, \lambda, \delta_{floor})$, tolerance of the estimation (0.01), informative alignments per iteration (10,000) |
| $\hat{\delta}$ | constant damage rate estimated with `-damage auto-const` |
| $\Omega$ | per-read work budget (`-max-work`, $2^{22}$ units) |

and the string spelled from the node to the root is $X$. On the RY alphabet, a node has at most two children instead of four. The interval is $[0, n]$ for the empty string and, for $a \in \{\mathrm{R}, \mathrm{Y}\}$,

$$\underline{k}(aX) = C(a) + O\big(a, \underline{k}(X) - 1\big) + 1, \tag{S2}$$

$$\overline{k}(aX) = C(a) + O\big(a, \overline{k}(X)\big), \tag{S3}$$

where $aX$ occurs in $T$ if and only if $\underline{k}(aX) \leq \overline{k}(aX)$. Matching a string of length $L$ exactly (EXACTSEARCH in Figure S1) therefore costs $2L$ rank queries, as in Li and Durbin (2009). A read is searched through its RY image, so that deamination, and every other transition, leaves the interval unchanged.

For instance, the reference $F = \mathrm{GATCC}$ gives $RY(F) = \mathrm{RRYYY}$, $RY(\bar{F}) = RY(\mathrm{GGATC}) = \mathrm{RRRYY}$ and $T = \mathrm{RRYYYRRRYY\$}$, with $n = 10$. Its transform is $B = \mathrm{YYR\$RRYYRYR}$, with $\rho = 3$, $C(\mathrm{R}) = 0$ and $C(\mathrm{Y}) = 5$. Backward search of $X = \mathrm{RY}$ gives $[6, 10]$ for Y and then $[0 + O(\mathrm{R}, 5) + 1,\ 0 + O(\mathrm{R}, 10)] = [4, 5]$, the rows of the suffixes at positions 7 and 1. The strings GATCC, AATCC and GATTT, which differ by C to T and G to A, have the same image RRYYY and the same interval.

Let $\mathrm{LF}(i) = C(B[i]) + O(B[i], i)$ for $i \neq \rho$ and $\mathrm{LF}(\rho) = 0$, so that $\mathrm{SA}(\mathrm{LF}(i)) = \mathrm{SA}(i) - 1$ modulo

**Table S2:** Files of the RY FM-index for GRCh38 ($n = 6.18 \times 10^9$, $b = 33$, $s_{SA} = 8$). Sizes in GB ($10^9$ bytes) of the files built by `brewery index`; those marked $^\dagger$ are computed from the formula. The hi-plane is only loaded with `-hi-rows`. The `.pac` file is shared with bwa.

| File | Content | Size (bytes) | GRCh38 |
| --- | --- | --- | --- |
| `.rybwt` | 1-bit transform with rank counts | $64\lceil (n+1)/448 \rceil$ | 0.88 |
| `.rysa` | suffix array samples | $(\lfloor n/s_{SA} \rfloor + 1)\, b/8$ | 3.18 |
| `.ryhi` | hi-plane | $n/8$ | 0.77 |
| `.pac` | 2-bit reference | $n/8$ | 0.77 |
| bwa `.bwt` | 2-bit transform with counts | $n/2$ | $3.09^\dagger$ |
| bwa `.sa` | samples, $s_{SA} = 32$, 64 bits | $n/4$ | $1.54^\dagger$ |

$n + 1$. As in bwa, SA is sampled at the rows that are multiples of an interval $s_{SA}$, and a row is located by walking LF until a sampled row is reached:

$$\mathrm{SA}(i) = \big(\mathrm{SA}(\mathrm{LF}^t(i)) + t\big) \bmod (n+1), \qquad t = \min\{t' \geq 0 : \mathrm{LF}^{t'}(i) \equiv 0 \pmod{s_{SA}}\}. \tag{S4}$$

Each step is one rank query. If the rows visited are taken as random, each is sampled with probability $1/s_{SA}$, and $t$ has a mean of about $s_{SA} - 1$. The samples are stored with $b = \lceil \log_2(n+1) \rceil$ bits each (33 for a human genome) instead of 64. The default interval is the smallest power of two, up to 8, for which the samples fit in 64 MiB (1 for a mitochondrial genome, 2 for yeast and 8 for human). At $s_{SA} = 8$, they take about twice the memory of 64-bit samples at $s_{SA} = 32$, the interval of bwa, for walks about four times shorter. The rows of a batch of candidates are located in up to 16 interleaved walks, each of which prefetches the block of its next step.

The aligner loads the transform, the samples and the 2-bit reference used for verification. For GRCh38, these take 4.84 GB, against 3.09 GB for `bwa aln` (the transform) and 5.40 GB for `bwa samse` (the transform, the samples and the 2-bit reference; see Table S2).

#### S1.2 Inexact search on the RY alphabet

Let $W$ be the search string, the reverse complement of the read, and $L$ its length. In `bwa aln`, a state of the search holds the position $i$ such that $W[i..L-1]$ has been aligned and the interval $[k, l]$ of the rows prefixed by the reference string aligned to it. It also holds the numbers of mismatches $n_{mm}$, gap opens $n_{go}$ and gap extensions $n_{ge}$, and the last operation $\sigma$ (match, insertion or deletion). Its score is $r = s_{mm}n_{mm} + s_{go}n_{go} + s_{ge}n_{ge}$. As in the implementation of `bwa aln`, rather than the recursion of Li and Durbin (2009, Figure 3), states are kept in a priority queue, with one last-in, first-out stack per score, and popped in increasing order of the score. The traversal of the prefix trie is therefore breadth-first in the score, and a hit of lower score is always found first. A path may use at most $D$ differences, $o$ gap opens and $e$ gap extensions. When `-n` is a fraction $fnr$, $D$ is derived from a uniform error rate of 0.02,

$$D(L) = \min\left\{z : P\left(\mathrm{Poisson}(0.02L) > z\right) < fnr\right\}. \tag{S5}$$

BreWeRY takes the options of `bwa aln`. By default, it uses `-n 0.02 -o 2 -l 16500` (`-fast`), the values commonly used for aDNA with a smaller budget $D$. Since damage does not consume the budget of the search (see below), $D$ only needs to cover divergence and sequencing errors. For $fnr = 0.02$, $D$ is 3 for reads of 29 to 50 bases, 4 for 51 to 76, 5 for 77 to 104 and 6 for 105 to 134, against 3 for 22 to 41 bases, 4 for 42 to 63, 5 for 64 to 89 and 6 for 90 to 116 at `-n 0.01` (`-adna`). As in bwa, $D$ and $k_{RY}$ (Equation (S6)) are computed by `bwa_cal_maxdiff`, whose factorial overflows a 32-bit integer from $z = 13$ on. It gives Equation (S5) exactly up to 339 bases at `-n 0.01`, 371 at 0.02 and 409 at 0.04, and the Poisson term of $k_{RY}$ (`-ry-err 0.005`) exactly up to 1,356, 1,484 and 1,637 bases at these three values. Beyond these lengths, $D$ is lower (14 instead of 31 at 1,000 bases and `-n 0.01`), which BreWeRY keeps to reproduce the records of bwa.

States are pruned with the D array of Li and Durbin (2009), written $\beta$ here. If $W[0..i]$ is cut greedily, from $W[0]$, into the longest segments that occur in the reference, let $\beta(i)$ be the number of segments closed up to $i$. Each closed segment does not occur in the reference, so that any alignment of $W[0..i]$ has at least one difference within it. Since the segments are disjoint, $\beta(i)$ is a lower bound on the differences needed to align $W[0..i]$. A state at position $i$ with $z$ differences left is discarded if $z < \beta(i-1)$. Since $T$ holds both strands, $\beta$ is computed on the same index, by backward extension of the reverse complement (CalculateBound in Figure S1), whereas Li and Durbin (2009) used an index of the reversed reference. On the RY alphabet, $\beta$ is weaker than on DNA, as random strings occur in the reference up to about $\log_2 n$ symbols (32.5 for a human genome) instead of $\log_4 n$, but it remains a lower bound.

BreWeRY runs this traversal on $T$ (Figure S1). A state has one mismatch child and two deletion children. Since a transition does not change the RY class of a base, the search counts only transversions, read Ns, gap opens and gap extensions (the RY differences). Each RY difference is a DNA difference of the same cost, as a transversion or a read N is a non-damage mismatch and gaps are scored alike, while a transition adds a non-negative cost (Section S1.3). The RY score $r$ of a path is therefore a lower bound on the DNA score $S$ of every alignment that projects onto it. The search has its own budget,

$$k_{RY}(L) = \min\left(D(L),\ \min\left\{z : P\left(\mathrm{Poisson}(\epsilon L) > z\right) < \mathit{fnr}\right\}\right), \tag{S6}$$

where $\epsilon$ is a rate of RY differences per base (`-ry-err`, 0.005). For $\mathit{fnr} = 0.02$, $k_{RY}$ is 1 below 43 bases, 2 from 43 to 113 and 3 from 114 to 203, and damage never consumes it.

Ignoring gaps, the strings within $z$ substitutions of $W$ number $\sum_{j \le z} \binom{L}{j}$ on the RY alphabet and $\sum_{j \le z} \binom{L}{j} 3^j$ on DNA. The search visits at most $L$ trie nodes for each of them, and the bound $\beta$ removes most. For a 40-base read, there are 41 RY strings within $k_{RY} = 1$ substitution and 821 within 2, against 273,901 DNA strings within $D = 3$. With the backtracking search at `-n 0.01`, on simulated reads of human chromosome 1, $\epsilon = 0.005$ used 56 times less CPU time than $\epsilon = 0.02$ (for which $k_{RY} = D$), without losing any read placed correctly by `bwa aln`. On the damaged reads simulated from the human mitochondrial genome and from chromosome 21, it lost 0.02% and 0.10% of these reads. These development measurements predate the early stop (Section S1.4) and the positional damage model.

Each interval reached at $i = 0$ is verified at once (Section S1.3). This updates the best DNA score $s^*$ of an accepted alignment, the largest number $n^*_{diff}$ of non-damage differences among the alignments scoring $s^*$, and the number $c_1$ of loci scoring $s^*$. As in `bwa aln`, the alignments reported are those scoring at most $s^* + s_{mm}$ with at most $\min(D, n^*_{diff} + 1)$ non-damage differences, and no suboptimal one is reported if $c_1 > N_R$. `bwa aln` takes the differences of the first best hit it finds, while we take the largest, which does not depend on the order of the hits. The search, therefore, stops once the popped score exceeds $s^* + s_{mm}$, or exceeds $s^*$ while $c_1 > N_R$, and the states popped above $s^*$ have their budget capped at $\min(k_{RY}, n^*_{diff} + 1)$. Popped scores never decrease and bound the DNA scores of the alignments below them from below. No state left in the queue can, therefore, reach this window.

By default, a search with exact pieces replaces the backtracking. It is the pigeonhole search scheme of Kucherov et al. (2016), with $u + 1$ pieces in stratum $u$ (for search schemes in general, see Renders et al., 2025). An alignment with at most $u$ RY differences leaves at least one of $u+1$ disjoint pieces of $W$ exact, and damage never breaks an RY match. For $u = 0, 1, \ldots, \min(k_{RY}, D)$, each of the pieces is matched exactly and extended to both ends of $W$ with the bidirectional index (Lam et al., 2009). Since $T$ is closed under reverse complement, this is the same index, as in the FMD-index of Li (2012). Every alignment not found after stratum $u$ scores at least $(u+1)\min(s_{mm}, s_{go}, s_{ge})$. The hits found up to stratum $u$ are therefore kept in a priority queue, and only those scoring below this bound are delivered, so that hits leave in increasing RY score although a gap open (110) costs more than several mismatches. The same stop rules then apply. A deletion between two pieces counts against neither, and an insertion of $g$ bases, which counts $g$ differences, lies in at most $g$ pieces, so that the pigeonhole argument holds for gaps at piece boundaries. Each alignment is enumerated only from its lowest exact piece.

With full verification (`-full-counts`), the records are those of the backtracking, except for the reads that reach the cap `-m` of the search or the work budget (see Section S1.4). With the early stop of Section S1.4, the two searches can deliver hits of equal score in a different order, so that only `X0`, `X1`, `XT` and the choice among equally good best loci of stopped reads can differ. Before the early stop was added, the backtracking used 4% more CPU time on chromosome 1 (260.8 s against 251.1 s).

In a random text with equal frequencies of R and Y, the expected number of loci matching a read with at most $k_{RY}$ mismatches, ignoring gaps, is

$$H(L) = n \sum_{j=0}^{k_{RY}} \binom{L}{j} 2^{-L}, \tag{S7}$$

against $H_{DNA}(L) = n \sum_{j=0}^{D} \binom{L}{j} 3^j 4^{-L}$ on the DNA alphabet. For GRCh38 ($n = 6.18 \times 10^9$), $H(L)$ is about 180 at 30 bases, 6 at 35 and 0.2 at 40 ($k_{RY} = 1$), 0.7 at 43 bases, where $k_{RY}$ becomes 2, and below 0.01 from 50, against $H_{DNA}(30) = 6 \times 10^{-4}$ for $D = 3$. On a real genome, repeats and low-complexity sequence usually add loci. Locating and verifying these candidates, rather than the traversal, therefore dominates the cost of short reads on large genomes (see Section S1.6).

#### S1.3 Verification, damage scoring and acceptance

Every row of the intervals returned by the search is verified against the 2-bit DNA reference (see Figure S1). A row with suffix array value $p$, whose RY path has $n_{ins}$ inserted and $n_{del}$ deleted bases, covers $L_{ref} = L + n_{del} - n_{ins}$ bases. These start at forward position $p$ on the reverse strand if $p < |F|$, and at $2|F| - p - L_{ref}$ on the forward strand otherwise. Candidates that cross a contig end or the junction of $F$ and $\bar{F}$ are discarded.

For the 2-bit codes of a reference base and of the read base aligned to it, the exclusive or of the two codes is odd for a transversion and equal to 2 for a transition. A transition is a damage event if the reference base is C or G (C to T, G to A). Otherwise it is, like transversions and read Ns, a non-damage mismatch. A site that can carry damage is a reference C or G aligned to a read base of the same RY class. Ungapped candidates are compared 32 bases at a time, with exclusive or, masks and population counts on 64-bit words.

A gapped candidate is aligned end to end by banded dynamic programming with affine gaps and the gap constraints of `bwa aln`. The alignment is pinned at the leftmost forward position of the RY path, and its other end is free up to $o + e$ bases beyond the end of the path, within the contig. Windows in which the read needs more than $D$ differences when damage is free are first rejected with the bit-vector algorithm of Myers (1999).

The DNA score of an alignment (lower is better) is

$$S = s_{mm}\, n_{other} + \sum_{j=1}^{d} c\big(\delta(x_j)\big) + s_{go}\, n_{go} + s_{ge}\, n_{ge}, \qquad c(\delta) = \min\left(s_{mm},\, \mathrm{round}(-10\log_{10}\delta)\right), \tag{S8}$$

where $n_{other}$, $d$, $n_{go}$ and $n_{ge}$ are the numbers of non-damage mismatches, damage events, gap opens and gap extensions, $\delta(x_j)$ is the damage rate of the $j$-th event, at distance $x_j$ (Equation (S9)), and $s_{mm} = 30$, $s_{go} = 110$ and $s_{ge} = 40$. The score is not a full negative log-likelihood: the C and G sites without damage are not charged $-10\log_{10}(1-\delta)$, which is 1.5 at $\delta = 0.3$. On this phred scale, a mismatch is an event of probability $10^{-3}$. C to T and G to A, by contrast, are raised at the ends of ancient molecules (Briggs et al., 2007), where their rate at the first base was between 0.16 and 0.41 on the three teeth and in the medium and high damage profiles used here (Günther et al., 2015; Yaka et al., 2021) (Supplementary Table S8 and Section S4.12), a cost of 4 to 8. The probability of a damage event at distance $x$ from the molecule end where its type is raised is

$$\delta(x) = \delta_{floor} + (\delta_{end} - \delta_{floor})(1-\lambda)^x, \tag{S9}$$

where $\theta = (\delta_{end}, \lambda, \delta_{floor})$ is estimated from the reads by default (Section S1.5). The fixed model, $\delta_{end} = 0.3$, $\lambda = 0.1$ and $\delta_{floor} = 0.1$ (`-damage 0.3`; `-damage-decay` and `-damage-floor` set the other two parameters), is the starting point of the estimate and its fallback. Its values were chosen on development simulations that are not part of the benchmark (see Section S2.3), and $\lambda = 0$ gives a constant rate. For a site at read position $i$ (from 0) of a merged read of a double-stranded library, $x = i$ for C to T and $x = L - 1 - i$ for G to A (a site is C to T if its read base is C or T). $L$ is here the length of the read as sequenced, before trimming by `-q`. For single-stranded libraries (`-ss-library`), $x = \min(i, L-1-i)$ for C to T, and G to A has the rate $\delta_{floor}$. A mate has only its own 5’ end as a molecule end. C to T is raised there, or G to A for the second mate of a single-stranded library, and the other type has the rate $\delta_{floor}$. For instance, under the fixed model, a damage event costs 5 at the terminal base ($\delta(0) = 0.3$) and 10 from the 28th base on, where $\delta(x)$ is close to $\delta_{floor}$.

Let $n_{diff} = n_{other} + n_{go} + n_{ge}$ (as in bwa, gap extensions count unless a positive `-e` is given; then $n_{ge}$ is dropped here and from the RY budget) and let $n_{tv}$ be the number of transversions and read Ns. An alignment needs $n_{tv} + n_{go} + n_{ge} \leq k_{RY}$ and either rule (a) of `bwa aln`, $n_{diff} + d \leq D$, or rule (b), which requires $n_{diff} \leq D$ and $P(X \geq d) \geq \mathit{fnr}$, where $X$ is the number of damage events over the $m$ sites that can carry damage. Under a constant rate $\delta$, rule (b) is $d \leq d_{max}(m)$, the smallest $y$ with $P(\mathrm{Binomial}(m, \delta) > y) < \mathit{fnr}$, the binomial analogue of Equation (S5). For instance, for a 40 bp read with 18 sites that can carry damage, $\delta = 0.3$ allows 10 damage events at $\mathit{fnr} = 0.02$, while `bwa aln -n 0.01` allows 3 differences of any kind. Under the positional model, $X$ is a sum of independent Bernoulli variables whose parameters $\delta_1, \ldots, \delta_m$ are the rates of the $m$ sites. Its tail is computed exactly, only when rule (a) fails, by the recurrence $Q_j(t) = Q_{j-1}(t)(1-\delta_j) + Q_{j-1}(t-1)\,\delta_j$ for $t \leq d$, where $Q_j(t)$ is the probability of at least $t$ events over the first $j$ sites. Rule (b) tests the number of damage events, not their positions: the positions of the sites enter it through their rates, and it is the score (Equation (S8)) that makes an interior event cost more than a terminal one.

Damage cannot be free, however. If it were, only the C and G of the read would distinguish the many loci that are RY-identical to a short read. An exogenous read would also align as well as an exact match wherever its differences were all C to T and G to A.

#### S1.4 Best hit, repeats and mapping quality

As in `bwa samse` (Li and Durbin, 2009), the mapping quality is computed from the number of loci found at the best score and within one mismatch of it. Accepted candidates are merged into loci (strand and leftmost forward position). Let $c_1$ be the number of loci that reach the lowest score $s^*$ and $c_2$ the number of other loci with an accepted alignment of $S \leq s^* + s_{mm}$ and $n_{diff} \leq \min(D, n^*_{diff} + 1)$, set to 0 when $c_1 > N_R$. The primary alignment is drawn among the best loci with a random number generator seeded by the read name, and its mapping quality is that of `bwa_approx_mapQ`,

$$Q = \begin{cases} 0 & \text{if } c_1 > 1, \\ 0 & \text{if } n_{other} = D, \\ 37 & \text{if } c_2 = 0, \\ \max\left(0,\ 23 - \lfloor 4.343 \ln \min(c_2, 255) + 0.5 \rfloor\right) & \text{otherwise,} \end{cases} \tag{S10}$$

where $n_{other}$, that of the primary alignment, replaces the number of mismatches of bwa. bwa gives such a hit a mapping quality of 25, since a better locus may lie just beyond the reach of the search. Under the damage model, the damaged reads that `bwa aln` places in this class do not reach it, since their damage is not counted in $n_{other}$, and they receive 37. What remains is mostly spurious, and BreWeRY gives these hits a mapping quality of 0. With `-bwa-compat`, which counts every mismatch as bwa does, it gives 25 (see Supplementary Section S2.7). The tags `XT`, `X0` $= c_1$ and `X1` $= c_2$ are those of bwa, and `XT` is `U` (unique) if $c_1 = 1$ and `R` (repeat) otherwise.

In bwa, a C to T is a mismatch, so that a locus that differs from the read only by C to T and G to A usually falls outside the window. In BreWeRY, such a locus costs little and competes with the best hit. For instance, at a constant $\delta = 0.3$ (a cost of 5 per damage event), a read that matches one locus exactly and another except for two C to T receives a mapping quality of 37 from bwa but 23 from BreWeRY, for which the second locus scores 10.

Under the positional model, scores can separate two loci by a single unit, which Equation (S10) would still report as 23. We therefore cap the mapping quality of a unique best hit with $c_2 > 0$ at $\lfloor 10 \log_{10}(1 + 1/\Lambda) + 0.5 \rfloor$, where $\Lambda = \sum_w 10^{-(S_w - s^*)/10}$ over the other window loci $w$ and $S_w$ is the lowest score of $w$ in the window. Since scores are phred-scaled, $10^{-(S_w - s^*)/10}$ approximates the likelihood ratio of locus $w$ against the best locus. The score rounds the cost of each event and does not charge $-10 \log_{10}(1 - \delta)$ to the sites without damage, but this term cancels between loci except where one of them has another difference. The cap then approximates the phred-scaled probability, $\Lambda/(1 + \Lambda)$, that the best locus is wrong, given equal prior probabilities for the window loci and no better locus outside the window. For instance, an alternative locus one damage event away at $\delta = 0.3$ ($S_w - s^* = 5$) gives a cap of 6.

Hits are delivered in increasing RY score, a lower bound on the DNA score, by the priority queue of the backtracking or stratum by stratum in the search with exact pieces (see Section S1.2). Once the RY score of the next hit reaches $s^*$, no unverified candidate can become the best hit, and further loci can only add to $c_1$ or $c_2$. The dynamic programming of a gapped candidate can return an alignment that projects onto another RY path than the one that delivered it. Since it admits exactly the alignments the search can produce (the same gap limits, end margins and budgets), that path, whose RY score is at most the DNA score of the alignment, is delivered itself, and its candidate at the same leftmost position verified, before any hit of higher RY score. Every alignment scoring below $s^*$ has, therefore, been verified by then, except in reads that reach the cap `-m` or the work budget. By default, the read then stops verifying once its mapping quality is settled at 0 ($c_1 \geq 2$, or $c_1 = 1$ with $c_2$ large enough and fewer than $D$ non-damage differences, mismatches and gaps) and no further locus would be printed in the `XA` tag or kept for pairing. Only `X0` and `X1`, which become lower bounds, `XT` (`U` or `R`, which follows `X0`) and the primary alignment, drawn among the best loci verified before the stop, can differ from a full verification (`-full-counts`). This option turns off only the early stop. The work budget (Section S1.6) and the cap `-m` of the search still apply: 8,000,000 queue entries (`bwa aln`: 2,000,000) or, for the search with exact pieces, 16 expanded nodes per entry, beyond which the hits of a read may be incomplete. The cap was reached by no read on GRCh38, yeast and the giant sequoia, and by two reads in each of three T2T-CHM13 datasets.

On one set of damaged reads simulated from human chromosome 1, with the constant model and 64-bit samples at $s_{SA} = 32$, this early stop reduced the verified candidates from 65.0 to 36.6 million and the CPU time by 25%, without changing any mapping quality.

Merged reads are aligned as single-end reads covering both ends of the molecule. Unmerged pairs are handled as by `bwa sampe`, each mate being aligned on its own with damage expected only at its 5' end. An unpaired mate is rescued by Smith-Waterman alignment near a partner of mapping quality at least 17, where a C to T or G to A costs 1 instead of 3 at $\delta = 0.3$. Unlike bwa, loci on different contigs never form a pair.

#### S1.5 Estimation of the damage model from the reads

In the three damage profiles used here (Fu et al., 2014; Günther et al., 2015; Yaka et al., 2021), distributed with gargammel (Renaud et al., 2017), and on the three teeth, the rate of C to T was between 0.02 and 0.41 at the first base and between 0.003 and 0.06 in the interior of the molecules (Supplementary Table S8 and Section S4.12). The floor of 0.1 of the fixed model is, therefore, too high for these libraries and lets contaminant reads align through interior substitutions. By default (`-damage auto`), BreWeRY estimates $\theta = (\delta_{end}, \lambda, \delta_{floor})$ from aligned reads, as mapDamage does (Jónsson et al., 2013). Since the alignments themselves depend on $\theta$, the estimate is computed as a fixed point (Figure S3).

An alignment is informative if it is the primary alignment of a mapped read, is unique (`XT:U` and `X0`=1), has a mapping quality of at least 25 and was accepted by rule (a) or (b). Its sites that can carry damage and its damage events are read from the CIGAR and MD fields (Li et al., 2009) and assigned the distance $x$ at which the scoring evaluates their rate (Equation (S9)). Let $m_x$ and $d_x$ be the numbers of sites and of damage events at distance $x = 0, \ldots, 1023$ (longer distances are counted at 1023), and $m_\varnothing$ and $d_\varnothing$ those of the sites that have the rate $\delta_{floor}$ whatever their position. The estimate maximizes the binomial log-likelihood

$$\ell(\theta) = \sum_{x=0}^{1023} \Big[ d_x \log \delta(x) + (m_x - d_x) \log \big(1 - \delta(x)\big) \Big] + d_\varnothing \log \delta_{floor} + (m_\varnothing - d_\varnothing) \log(1 - \delta_{floor}) \tag{S11}$$

under the constraints $0 \leq \delta_{floor} \leq \delta_{end} \leq 0.95$, with $\lambda$ on the grid $0.005, 0.010, \ldots, 0.950$.

For a fixed $\lambda$, $\delta(x)$ is linear in $\delta_{floor}$ and $\alpha = \delta_{end} - \delta_{floor}$. Since the binomial log-likelihood is concave in $\delta(x)$, $\ell$ is concave in $(\delta_{floor}, \alpha)$. We maximize it by coordinate ascent. The first floor is the event rate of the interior sites, those with $x \geq 25$ or with the rate $\delta_{floor}$ at every position, or of all sites if there are fewer than 500 interior ones. Each round takes, for every $\lambda$ of the grid, the best $\alpha$ at the current floor and keeps the $\lambda$ of highest likelihood. It then finds the best floor. Both maximizations use golden-section search (Kiefer, 1953), and the rounds stop when the floor moves by less than $10^{-9}$. Coordinate ascent stops at a point that neither step improves. Since $\ell$ is concave only for a fixed $\lambda$, and $\lambda$ and the floor are never changed together, this point need not be the maximum over the grid, but on the damage profiles of this study it was the maximum or within 0.3 log-likelihood units of it. A fit takes about 0.13 s.

Starting from the fixed model, read units (a single read or a pair) are aligned in sub-chunks of 4,096 at the current $\theta$ until at least $N_{min} = 10{,}000$ informative alignments have been counted. Their fit $\hat{\theta}$ becomes the new $\theta$, and the alignment engine is restarted with it. This changes the scores and acceptance rules, but not the search on the RY index. Since the fixed model is far from most libraries and only a starting point is needed, the first iteration is coarse: it stops after 2,000 informative alignments and is never accepted as converged. A full iteration has converged when

$$\max_{0 \le x \le 1023} \left| \hat{\delta}(x) - \delta(x) \right| < \tau \quad \text{and} \quad \left| \hat{\delta}_{floor} - \delta_{floor} \right| < \tau/10, \tag{S12}$$

where $\delta$ is the curve at which the reads were aligned, $\hat{\delta}$ the curve of $\hat{\theta}$, and $\tau = 0.01$ (`-damage-tol`). The curves are compared rather than the parameters, since different values of $(\delta_{end}, \lambda)$ can give nearly the same curve. The floor has a tighter tolerance because it applies to most sites and can be estimated precisely (a root-mean-square error of 0.0003 with 10,000 simulated merged reads).

On convergence, the result is the $\theta$ at which the last iteration was aligned, so that the reads of this iteration keep their alignments. Every other unit is aligned at this $\theta$ (pairs are always aligned again, since their insert size distribution is estimated per batch). The output is, therefore, identical to that of a run with the printed parameters, which are written to the `@PG` header line. At most the first million units are used. After 20 iterations without convergence, the last estimate is used with a warning. If these units yield fewer than $N_{min}$ informative alignments before a full iteration is completed, the fixed model is used. The estimate does not depend on the number of threads or on the batch size. `-damage auto-const` estimates instead the single rate of the constant model, $\hat{\delta} = \sum d / \sum m$ over the informative alignments, with the same iteration and $N_{min} = 2{,}000$.

#### S1.6 Implementation and complexity

As for `bwa aln` (Li and Durbin, 2009), the time spent on a read has two parts, the traversal of the index and the conversion of its intervals into alignments,

$$t_{read} \approx N_{ext}\, t_{ext} + \sum_{h} (l_h - k_h + 1) \left( \bar{t}\, t_{LF} + t_{ref} + t_{cmp} \right), \tag{S13}$$

where $N_{ext}$ is the number of states expanded, $t_{ext}$ the cost of two rank queries and $[k_h, l_h]$ the interval of a verified hit $h$. In the second term, $\bar{t} \approx s_{SA} - 1$ is the mean number of LF steps to locate a row, $t_{LF}$ the cost of one rank query, and $t_{ref}$ and $t_{cmp}$ the costs of fetching and comparing the reference bytes of a candidate. `bwa aln` counts the occurrences of a hit as the width of its interval and locates only the row it reports, so that its cost does not grow with the number of copies of a repeat. BreWeRY cannot do so, since the rows of an RY interval can be different DNA strings, and the second term dominates. On one set of damaged reads simulated from human chromosome 1, aligned with the constant model and an index with 64-bit samples at $s_{SA} = 32$, the search took 5.5 s and the location and verification of the candidates 15.7 s of thread time.

Copies of a tandem repeat that differ only by transitions share one RY sequence. A read from such an array that carries damage has $s^* > 0$. Since the verification cannot stop before the RY score of the next hit reaches $s^*$, every row of its interval is located and verified, although its mapping quality will be 0. We, therefore, reduced $\bar{t}$ by packing the suffix array samples, so that the default interval is 8 instead of 32 (see Section S1.1), and $t_{ref}$ by prefetching the reference bytes of each batch of 64 located candidates.

The cost per read nevertheless remains very uneven. Reads whose RY image is close to a homopolymer, and reads from repeat copies that differ mostly by transitions, can have between $10^5$ and $10^7$ candidate positions, many of which need the gapped dynamic programming of rule (b). Each read, therefore, has a work budget (`-max-work`, $2^{22}$ units by default). A unit is the location and comparison of one candidate row (about 1.5 to 2 $\mu$s), a cell of the dynamic programming counts 1/640 of a unit and a label of rule (b) 1/128. A read that exceeds the budget stops its search and is reported at its best locus so far with a mapping quality of 0, or unmapped if it has none. The default was chosen on development data only (simulated reads from GRCh38 and a tooth that is not part of this study), on which it changed at most 0.02% of the reads with a mapping quality of at least 25. On tooth V7T, 0.03% of the reads reached the budget.

BreWeRY is written in C++17 and uses htslib (Bonfield et al., 2021). Reads are taken in batches of 262,144 units, as in `bwa aln`. A pool of threads, kept for the whole run, takes chunks of 64 units from the oldest batch that has any left, and up to three batches are in flight, so that threads do not wait at the end of a batch behind a slow read. Batches are written in input order. Since ties between best loci are broken with a random number generator seeded by the read name and the work budget is counted rather than timed, the output does not depend on the number of threads or, for unpaired reads, on the batch size. BreWeRY aligns in one pass, without an intermediate `.sai` file, reads BAM (as written by leeHom, Renaud et al., 2014), SAM, CRAM, FASTQ or FASTA, and writes SAM or BAM (Li et al., 2009) with the tags of `bwa samse` and `sampe`, plus `YD`, the number of damage events.

The search and verification were validated against an independent aligner, the oracle, that shares no code with BreWeRY and tries every position of the human mitochondrial genome (rCRS) in DNA space, under the same scoring and acceptance rules. On 662,748 merged reads from 10 simulated datasets, aligned under the constant model ($\delta = 0.3$) by an earlier version of BreWeRY that verified every candidate, it returned the same best scores, numbers of best and suboptimal loci and mapping qualities as the oracle. Under the positional model, it agreed with the oracle on all 24 runs of a second validation, on 8 merged and 4 lone-mate sets simulated from the rCRS, each aligned with `-damage-decay 0.3` and with `-damage 0.5 -damage-decay 0.1 -damage-floor 0.03`. These comparisons predate the packed samples and the estimation of the damage model, and the comparison of `X0` and `X1` holds only with full verification (`-full-counts`). The version used in this study (commit 16a9bed) was compared with the oracle on 12,000 reads simulated from a reference of near-identical gapped copies, with indels at or near the boundaries of the exact pieces (`-n 0.01 -o 2 -l 16500`, fixed positional model). In 16 runs, with both searches and with and without the early stop, it missed no best locus of the oracle and agreed with it on every best score and `X0`; with the early stop, only `X1`, a lower bound, differed.

With `-bwa-compat`, BreWeRY reproduced the records of `bwa aln` v0.7.17 followed by `samse` or `sampe`, every remaining difference being explained.

### S2 Defaults, development choices and validation

This section gives the details of BreWeRY that are not needed to follow Supplementary Section S1, together with the development data on which the default values were chosen. Symbols are listed in Supplementary Table S1. None of the development data are datasets of this study.

#### S2.1 Index

The FASTA file is packed by the code of `bwa index` (Li and Durbin, 2009), so that the `.pac`, `.ann` and `.amb` files are identical to those of bwa, including the replacement of N runs by pseudo-random bases. The transform is built with SA-IS (Nong et al., 2011) when the text has at most 50 million symbols (references of up to 25 Mb) and with the incremental `bwtsw` construction of bwa otherwise. By default, a plane of one bit per row (`.ryhi`, 2 bits per reference base) that gives the DNA base preceding each suffix is also written. It is only used by an optional filtering mode that was not used here, but its construction is included in the index times of Supplementary Table S14.

##### S2.2 Budgets of differences

BreWeRY takes the options of `bwa aln` v0.7.17 (`-n -o -e -i -d -l -k -M -O -E -R`, Li and Durbin, 2009), but the defaults differ. Without options, BreWeRY uses `-n 0.02 -o 2 -l 16500` (the `-fast` preset), that is, the gap and seed settings used for aDNA with a smaller budget of differences. `-adna` gives `-n 0.01 -o 2 -l 16500` and `-bwa-defaults` the defaults of `bwa aln` (`-n 0.04 -o 1 -l 32`). For the default `-n 0.02`, $D$ is 2 below 29 bp, and for `-n 0.01`, $k_{RY}$ is 1 below 30 bp, 2 from 30 to 87 bp and 3 from 88 to 164 bp (the other values are given in Supplementary Section S1.2). A rate of RY differences of 0.005 assumes that about a third of the true differences are transversions and that the sample belongs to the species of the reference. Reads that need more transversions or indels than $k_{RY}$ are lost. `-sensitive` (`-n 0.01` with `-ry-err 0.01`) and `-ry-err 0.02` ($k_{RY} = D$) recover them at a higher cost.

Since damage does not consume the budget of differences, the budget only needs to cover divergence and sequencing errors. The default `-n 0.02` was chosen on development data (simulations of human chromosomes 1 and 21, not the datasets of this study). On chromosome 1, it placed as many reads correctly as `-n 0.01`, with 40% fewer bacterial and random reads aligned with a mapping quality of at least 25 and two thirds of the CPU time. On divergent simulations of chromosome 21, it placed about 0.1% fewer reads correctly. Since *fnr* is also the threshold of the damage rule (rule (b) of Supplementary Section S1.3), `-n 0.02` also lowers the number of damage events allowed.

For gapped candidates, the dynamic programming keeps, in each cell, the Pareto set of labels $(d, m)$ and, under the positional model, the vector of tail probabilities, which makes the result of rule (b) exact since every test is monotone in $d$ and $m$. Rule (b) is only evaluated when rule (a) fails.

##### S2.3 Choice of the fixed damage model

The fixed model (`-damage 0.3`, the default of BreWeRY before the estimate) uses $\delta_{end} = 0.3$, $\lambda = 0.1$ and $\delta_{floor} = 0.1$. It is the starting point of the estimate and the model used when the input has too few informative reads for an estimate. With these values, a damage event costs 5 at the terminal base, 6 at positions 2 to 5, 7 at positions 6 to 9, 8 at positions 10 to 15, 9 at positions 16 to 27 and 10 further inside the read, that is, between one sixth and one third of a mismatch. Under the constant model ($\lambda = 0$), $\delta = 0.3$ gives a cost of 5, $\delta = 0.1$ a cost of 10 and $\delta = 0.05$ a cost of 13. These values were chosen among 39 settings ($\lambda$ from 0.05 to 0.7, $\delta_{floor}$ from 0.001 to 0.15 and $\delta_{end}$ from 0.2 to 0.5) on simulations of human chromosome 1 (hg38) made with gargammel, with fragment lengths similar to those of the Vindija Neanderthal and four damage levels (none, high, extreme and single-stranded extreme). These simulations used other molecules, damage parameters and reference sequences than the datasets of this study, but the same simulator. Floors of 0.03 or less lost endogenous reads on those simulations because they had a high rate of damage in the interior of the molecules (about 0.14 to 0.23). Real libraries usually have lower interior rates, which is why the model is estimated by default. A lower fixed floor was nevertheless not adopted: on the most damaged of these development sets, a floor of 0.002 lost 11% of the correct reads, had 20 times as many wrong ones and tripled the CPU time, and these are the inputs on which the fallback for small inputs must not fail.

##### S2.4 Accuracy and limits of the estimate

On simulated merged reads with a known curve ($\delta_{end} = 0.30$, $\lambda = 0.35$, $\delta_{floor} = 0.01$; 40 replicates), the root mean square error of the estimate from 10,000 reads was 0.0044 for $\delta_{end}$, 0.006 for $\lambda$ and 0.0003 for $\delta_{floor}$. Informative reads exclude the reads placed by the rescue of a mate. Since the acceptance of a read by rule (b) depends on the model, iterating to a fixed point makes the estimate consistent with the alignments it is computed from, rather than with those of the starting model. All units read during the estimation are kept in memory, so that standard input can be used. The sub-chunks of the estimation go through the pool of threads of the alignment, which aligns up to 16 of them ahead and cancels those an iteration did not need. Informative reads of bacterial origin also contribute their C to T and G to A mismatches as damage events. On development data this bias was within the tolerance for a constant rate, and for the positional model it falls mostly on the floor. With `-damage auto-const`, the constant rate $\hat{\delta}$ is estimated starting at 0.3, from 2,000 informative reads per iteration and without a coarse iteration, until $|\hat{\delta} - \delta| < 0.01$. Since $\hat{\delta}$ is an average over all positions, it underweights the damage at the ends of the reads.

#### S2.5 Input, output and multithreading

Pairs are processed as by `bwa sampe`, including the Smith-Waterman rescue of mates, with damage-aware scores. Auxiliary tags and QC flags are carried over and the output is written in the order of the input. A pool of `-t` threads shares the index without locks for the whole run. Pairs keep the per-batch insert size model of `bwa sampe`. Since the result of a read depends only on the read, the options and the damage parameters, and that of a pair also on the batches before it, the output is identical for any number of threads, and for unpaired reads for any batch size.

#### S2.6 Per-read work budget

On the RY index the cost of a read is extremely heavy-tailed. On tooth V7T aligned to GRCh38, per-read timing of the first 524,288 reads during development (`-adna`, fixed model, two threads) gave a median of 0.5 ms, a 99.99th percentile of 36 s and single reads that took up to 40 minutes. Reads that took more than 10 s were 0.02% (fixed model) to 0.05% (estimated model) of the reads and accounted for about 75% of the CPU time. They are near-homopolymers on the RY alphabet (at least 95% purines or pyrimidines) and copies of Alu-like repeats that differ mostly by transitions. Each has between $10^5$ and $10^7$ candidate positions, and for the slowest most candidates need the gapped dynamic programming of rule (b).

Each read, therefore, counts its verification work in units of one candidate position: a located and compared candidate counts 1, the dynamic programming counts its cells divided by 640 and the labels of rule (b) divided by 128. These weights were fitted by least squares on the times of 4,209 reads of V7T (slow reads over-sampled), and one unit is about 1.5 to 2 $\mu$s. A read whose work exceeds $\Omega$ units (`-max-work`) stops its search and is reported at its best locus so far with a mapping quality of 0 (`XT:A:R`, no `XA` tag), or unmapped if it has none. A stopped mate can still be rescued by a unique partner, as a mate with too many hits is in `bwa sampe`. The count does not use a clock, so the output does not depend on the number of threads, the batch size or the load of the machine. `-max-work 0` removes the budget, and the budget is off with `-bwa-compat`.

The default, $\Omega = 2^{22} = 4{,}194{,}304$ units, was chosen on development data only (Supplementary Table S3): three simulations of GRCh38 of 100,000 molecules with endogenous, bacterial and random reads, made with other molecules and damage parameters than the datasets of this study, and the first 500,000 reads of a fourth tooth from Hansen et al. (2017) that is not one of the teeth of this study (M2_T, ENA ERR1777527). Each was aligned once without a budget, with the estimated model on two threads, recording the work of every read. Each budget was then applied to these records: a read over the budget lost its mapping quality and its time was scaled by the ratio of the budget to its work. With $2^{22}$ units, at most 0.02% of the reads with a mapping quality of at least 25 changed, while the CPU time fell by between 3% and 18%. Smaller budgets lost more reads. At

$2^{20}$ units most of these were ordinary short human reads with a mapping quality of 37 whose RY sequence has millions of candidate positions. On tooth V7T, 0.03% of the reads reached the budget with the default settings.

**Table S3:** Choice of the per-read work budget on development data (not the datasets of this study). Simulated sets: 100,000 molecules simulated from GRCh38 with no damage, high damage and extreme damage; tooth M2_T: first 500,000 reads. For each budget: CPU time relative to the run without a budget, and change in the number of endogenous reads placed correctly (simulated sets) or of reads mapped (M2_T) with a mapping quality of at least 25. In parentheses: change in the number of endogenous reads placed wrongly with a mapping quality of at least 25 (no other budget changed the wrong or bacterial reads). Without a budget: 36,272, 35,242 and 34,498 reads placed correctly and 167,093 reads mapped. Estimated damage model, two threads; the budgets were applied to the per-read work of a single run without a budget.

| Budget (units) | No damage | High damage | Extreme damage | M2_T |
| --- | --- | --- | --- | --- |
| none | 1.00 | 1.00 | 1.00 | 1.00 |
| $2^{20}$ | 0.854, −40 | 0.822, −33 | 0.670, −32 (−4) | 0.728, −129 |
| $2^{21}$ | 0.913, −28 | 0.879, −23 | 0.736, −22 (−3) | 0.791, −104 |
| $2^{22}$ (default) | 0.967, −6 | 0.937, −3 | 0.824, −2 (−3) | 0.874, −31 |
| $2^{23}$ | 0.993, 0 | 0.968, 0 | 0.909, −1 (−1) | 0.942, −4 |

#### S2.7 Mapping quality of a unique hit at the edge of the budget

`bwa samse` gives a mapping quality of 25 to a unique hit whose number of mismatches equals the budget $D$, since a better locus may lie just beyond the reach of the search. BreWeRY applies the same rule to the non-damage mismatches $n_{other}$ (Equation (S10)). Damaged reads, which make up most of this class in `bwa aln`, therefore do not fall in it and receive a mapping quality of 37 when they are unique. The reads left at the edge of the budget are those whose divergence, sequencing errors or misplacement use the whole budget. This class was noticed in the calibration of the mapping quality (Supplementary Section S4.13) on the GRCh38 runs of an earlier version of BreWeRY (commit 08a1e0b), where it held 357 endogenous reads with a mapping quality of 25, 224 of them placed wrongly, and 456 of the 1,068 bacterial reads aligned with a mapping quality of at least 25.

The rule was then chosen on development data only: three simulations of GRCh38 of 100,000 molecules with endogenous, bacterial and random reads and no, high and extreme damage (the sets of Supplementary Section S2.6). On these sets, the class held no correctly placed read (8 endogenous reads placed wrongly and 1,466 bacterial or random reads). Since version 16a9bed, such a hit receives a mapping quality of 0, unless `-bwa-compat` is given. On the three development sets, the fraction of endogenous reads placed correctly with a mapping quality of at least 25 did not change (78.00%, 75.78% and 74.11%), while the bacterial and random reads aligned with a mapping quality of at least 25 fell from 303 to 202, from 1,259 to 658 and from 1,611 to 847. On the development tooth M2_T, the reads mapped with a mapping quality of at least 25 fell from 167,062 to 166,837, and the estimated damage model changed by less than 0.001. For pairs, an end with a mapping quality of 0 no longer rescues its mate (which requires 17) and is left out of the estimate of the insert size, as any end with a low mapping quality. Every run of this study was made with version 16a9bed.

#### S2.8 Tests

With `-bwa-compat`, damage is scored as any mismatch and BreWeRY reproduces the records of `bwa aln` followed by `samse` or `sampe` (version 0.7.17), every remaining difference being explained (e.g., ties broken at random). The validation against an exhaustive aligner is described in Supplementary Section S1.6. The source code includes 33 suites of unit tests and 6 command-line tests (CTest), which can also be built with the address and undefined behavior sanitizers. The command-line tests check, among others, that the output does not depend on the number of threads or the batch size, and that the estimated damage model gives the same records as a run with the estimated values.

### S3 Benchmark design

This section describes the simulated and empirical data, the aligners compared and the evaluation, summarized in Section 2 of the main text. We simulated 36 datasets: four reference genomes (GRCh38, T2T-CHM13, yeast and the giant sequoia), three levels of divergence between the sample and the reference and three levels of damage (Supplementary Table S4). The T2T-CHM13 datasets use the levels of GRCh38. Every step was run with the scripts of the `pipeline/` directory of the manuscript repository (`config.sh` holds every parameter and seed; Supplementary Section S3.5). All random seeds were fixed, so that every file can be regenerated exactly.

**Table S4:** Design of the 36 simulated datasets: four reference genomes, three levels of divergence and three levels of damage. Each dataset has 10 million molecules, 2,000,000 endogenous and 8,000,000 bacterial. The human references are the primary assembly of GRCh38 (Schneider et al., 2017), with chromosomes 1 to 22, X, Y and the mitochondrial genome (3,088,286,401 bp), and T2T-CHM13v2.0 (Nurk et al., 2022), with chromosomes 1 to 22, X and Y (3,117,275,501 bp), whose datasets use the divergence levels of GRCh38. The yeast reference is the *Saccharomyces cerevisiae* assembly CASBOM01.1 (O'Donnell et al., 2023), with its 16 nuclear chromosomes (12,193,818 bp). The giant sequoia reference is the assembly SEGI 2.0 (GCA_007115665.2, 8.13 Gb, Scott et al., 2020). Divergence is the expected number of substitutions per site between the sample and the reference, simulated with seq-gen under HKY85 with a ratio of transitions to transversions of 2.1 for human, 2.75 for yeast and 2.5 for the giant sequoia. The levels were chosen by analogy with a present-day individual, an ancient individual from a lineage separated tens of thousands of years ago and an archaic lineage. For yeast, these are a strain from the population of the reference, a strain from another lineage of the species and a strain from the most divergent known lineages, and for the giant sequoia a present-day tree from another grove, an ancient tree from a grove lineage separated at the last glacial and an archaic lineage (see Supplementary Section S3.1.2 for the derivations). The damage profiles are empirical profiles distributed with gargammel. Their rates are the C to T frequencies at the first base and averaged over positions 11 to 20 from the 5' end. Damage events per read are the means over the merged endogenous reads of the six GRCh38 and yeast datasets of each profile. The GRCh38 datasets are those of the main text, and the results on yeast, on the giant sequoia and on T2T-CHM13 are in Supplementary Sections S4.9, S4.10 and S4.11.

| | Low | Medium | High |
| --- | --- | --- | --- |
| *Divergence* | | | |
| Human, GRCh38 (3.09 Gb) | present-day Eurasian, $7.0 \times 10^{-4}$ | 45 ka Eurasian, 60 ky split, $8.0 \times 10^{-4}$ | Neanderthal, $1.5 \times 10^{-3}$ |
| Human, T2T-CHM13 (3.12 Gb) | as GRCh38, $7.0 \times 10^{-4}$ | as GRCh38, $8.0 \times 10^{-4}$ | as GRCh38, $1.5 \times 10^{-3}$ |
| Yeast, CASBOM01.1 (12.2 Mb) | same population, $1.0 \times 10^{-3}$ | other lineage, $5.0 \times 10^{-3}$ | wild East Asian lineage, $1.5 \times 10^{-2}$ |
| Giant sequoia, SEGI 2.0 (8.13 Gb) | another grove, $1.0 \times 10^{-3}$ | ancient grove lineage, 21 ky split, $1.2 \times 10^{-3}$ | archaic lineage, 2.3 My split, $4.0 \times 10^{-3}$ |
| *Damage* | | | |
| Profile | Ust'-Ishim (Fu et al., 2014) | cth842 (Yaka et al., 2021) | ATP2 (Günther et al., 2015) |
| C to T, first base | 0.022 | 0.409 | 0.313 |
| C to T, positions 11 to 20 | 0.003 | 0.013 | 0.056 |
| Damage events per read | 0.04 | 0.49 | 0.94 |

#### S3.1 Simulated data

##### S3.1.1 Reference genomes

**Human.** GRCh38 (UCSC hg38, GCA_000001405.15, Schneider et al., 2017): the chromosomes 1 to 22, X, Y and the mitochondrial genome, without alternative haplotypes, unplaced or unlocalized scaffolds and decoy sequences. These 25 sequences have 3,088,286,401 bp, of which 2,937,655,681 are not N (GC 40.9%). We used GRCh38 since aDNA studies of humans align their reads to GRCh37 or GRCh38. This is the genome of the main text.

**Yeast.** *Saccharomyces cerevisiae*, ENA CASBOM01.1 (NCBI assembly GCA_949126065.1, `CDG_`

`1a.nuclear_genome.ScRAP`), the telomere-to-telomere assembly of a monosporic derivative of strain CDG (N3.00-7A) from the *S. cerevisiae* Reference Assembly Panel (O'Donnell et al., 2023). It has 16 contigs, one per nuclear chromosome, and 12,193,818 bp without N (GC 38.4%). The strain was isolated from grapes of wild *Vitis amurensis* in the Russian Far East and belongs to a small clade. Its identity to the S288C reference is 99.09% (O'Donnell et al., 2023). This genome allows divergence levels much higher than those of humans to be tested (Supplementary Section S3.1.2).

**Giant sequoia.** *Sequoiadendron giganteum*, assembly SEGI 2.0 (GCA_007115665.2, Scott et al., 2020), whose contigs were built mostly from the haploid megagametophyte of a single seed of a 1,360-year-old tree and scaffolded into 11 chromosome-scale scaffolds. It has 8,125,603,272 bases that are not N (GC 35.4%), and 79% of the assembly is repetitive (Scott et al., 2020). This genome, more than twice the size of GRCh38, tests the aligners on a large and repetitive reference, in which a larger fraction of the short reads cannot be placed uniquely.

**Human (T2T).** T2T-CHM13v2.0 (GCF_009914755.1, Nurk et al., 2022), the telomere-to-telomere assembly of the CHM13 cell line, with the Y chromosome of HG002: 24 sequences (chromosomes 1 to 22, X and Y, without the mitochondrial genome) and 3,117,275,501 bp, none of them N (GC 40.8%). It tests whether the results on GRCh38 hold on a complete human reference, which adds about 200 Mb of centromeric and other repetitive sequence. Its datasets use the divergence levels and damage profiles of GRCh38.

The four FASTA files were used unmodified by every aligner.

##### S3.1.2 Divergence between the sample and the reference

The three levels of each genome were chosen by analogy with a present-day individual, an ancient individual from a lineage separated tens of thousands of years ago and an archaic lineage (Supplementary Table S4).

**Model.** For a haploid sample $X$ and the reference haplotype $Y$, the expected proportion of sites that differ under a split model with an ancestral diversity $\theta_{anc}$, a split $T$ years ago, a per-year mutation rate $\mu_y$ and a sample of age $t_a$ is

$$d_{XY} = \theta_{anc} + \mu_y(2T - t_a), \tag{S14}$$

since the lineage of an ancient sample accumulated mutations for $T - t_a$ years only. For a sample from the population of the reference ($T = 0$), $d_{XY}$ is the expected heterozygosity. Since reads sample a single haplotype, simulating a single haploid genome gives the correct number of differences per read.

**Human.** We used a mutation rate of $1.2 \times 10^{-8}$ per site per generation (Kong et al., 2012) and a generation time of 26.9 years (Wang et al., 2023). This gives $\mu_y = 4.5 \times 10^{-10}$ per site per year, which falls within the rate measured directly on the Ust'-Ishim genome (between $0.44 \times 10^{-9}$ and $0.63 \times 10^{-9}$, Fu et al., 2014). The heterozygosity of present-day non-Africans is between $5.5 \times 10^{-4}$ and $7.7 \times 10^{-4}$ (Fu et al., 2014), and the low level was set to $7.0 \times 10^{-4}$. For the medium level, we used $\theta_{anc} = 7.7 \times 10^{-4}$ (the heterozygosity of Ust'-Ishim), $T = 60{,}000$ years and $t_a = 45{,}000$ years in Equation (S14), which gives $8.0 \times 10^{-4}$. The split of 60,000 years is an assumption: the split between the ancestors of western and eastern non-Africans must be older than 40,000 years

(Lazaridis et al., 2014) and we used a more conservative value. The split itself only contributes about 4% of $d_{XY}$. The divergence of an ancient Eurasian to the reference is, therefore, dominated by the diversity that predates the split, and the low and medium levels differ by about 14%. For the high level, Green et al. (2010) estimated the divergence between Neanderthals and present-day humans as 12.7% of the human lineage since the ancestor of humans and chimpanzees. With a human-chimpanzee divergence of 1.23% (The Chimpanzee Sequencing and Analysis Consortium, 2005) and a Neanderthal of about 50,000 years, this gives $2 \times 0.127 \times 6.15 \times 10^{-3} - 2.3 \times 10^{-5} = 1.54 \times 10^{-3}$. Equation (S14) with the split time of Prüfer et al. (2014) and an ancestral diversity equal to the heterozygosity of present-day Africans ($9.6 \times 10^{-4}$ to $10.5 \times 10^{-4}$, Fu et al., 2014) agrees with this value. We used $1.5 \times 10^{-3}$. The ratio of transitions to transversions was set to 2.1, the value observed for polymorphisms in a human genome (2.05 to 2.15, DePristo et al., 2011).

**Yeast.** By analogy with humans, the three levels are a strain from the population of the reference, a strain from another lineage of the species (for instance an ancient wine or beer yeast) and a strain from the most divergent known lineages. The nucleotide diversity is $10^{-3}$ within the wine clade and $0.8 \times 10^{-3}$ within the sake clade (Peter et al., 2018). We used $10^{-3}$ for the low level, which represents an idealized population as homogeneous as the domesticated clades, since the reference itself belongs to a small clade whose only other sequenced member is 0.54% away. To place the other levels with respect to this particular reference, we aligned assemblies of other strains to it with minimap2 (`-cx asm20 -cs`, Li, 2018) and counted substitutions over the aligned bases (Table S5). The closest available relative of the reference (strain BBL, from the same clade) differs at 0.54% of the aligned sites and strains from the wine and laboratory lineages at 0.75% to 0.81%. We used $5 \times 10^{-3}$ for the medium level. The wild Taiwanese lineage is the most divergent known lineage of the species, with an average divergence of 1.1% to other strains (Peter et al., 2018), and the most divergent pairs of strains differ at up to 1.8% of the sites (Loegler et al., 2024). We measured 1.21% and 1.60% between the reference and wild CHN I and Taiwanese strains, and used $1.5 \times 10^{-2}$ for the high level. The sister species *S. paradoxus* differs at 11% of the alignable sites and 14% of the reference could not be aligned to it. It was not considered. The ratio of transitions to transversions was 2.69 to 2.95 in every comparison, and we used 2.75. Indel events were about 7% to 9% as frequent as substitutions between lineages. They were not simulated.

**Table S5:** Divergence between the yeast reference (CASBOM01.1) and other assemblies, measured with minimap2 over the aligned bases (substitutions only).

| Assembly | Strain | Lineage | Divergence | Ts/Tv | Indels per kb |
| --- | --- | --- | ---: | ---: | ---: |
| GCA_949124645.1 | BBL | same clade | 0.54% | 2.75 | 0.55 |
| GCA_949125475.1 | CCN | Far East Asian | 0.73% | 2.78 | 0.68 |
| GCF_000146045.2 | S288C | laboratory | 0.75% | 2.69 | 0.69 |
| GCA_949124245.1 | AGA_1a | Wine/European | 0.81% | 2.72 | 0.73 |
| GCA_002057805.1 | DBVPG6765 | Wine/European | 0.81% | 2.76 | 0.68 |
| GCA_903819125.2 | HN1 | CHN I (wild) | 1.21% | 2.95 | 0.85 |
| GCA_903819205.2 | EM14S01-3B | Taiwanese (wild) | 1.60% | 2.72 | 1.09 |
| GCF_002079055.1 | CBS432 | *S. paradoxus* | 11.0% | 2.69 | 4.66 |

**Giant sequoia.** The three levels are a present-day tree from another grove, an ancient tree, such as subfossil wood, from a grove lineage that has since disappeared, and an archaic lineage of the genus. No genome-wide estimate of the nucleotide diversity of the giant sequoia has been published. Exome capture gave $8.9 \times 10^{-5}$, which the authors describe as two orders of magnitude below that of most widespread gymnosperms (Neale et al., 2022), but it was computed in windows over capture data and is, therefore, likely a lower bound. We used $10^{-3}$ for the low level, the upper end of the plausible range ($10^{-4}$ to $10^{-3}$), which makes this level slightly harder for the aligners and of the same order as for humans. For the medium level, the regional groups of groves separated about 21,000 years ago (95% interval between 6,700 and 53,100 years, Dodd and DeSilva, 2016), the groves are strongly differentiated ($F_{ST} = 0.15$, DeSilva and Dodd, 2020) and the synonymous substitution rate of the Cupressaceae is $5.92 \times 10^{-10}$ per site per year (De La Torre et al., 2017). The divergence between grove lineages, $\theta/(1 - F_{ST}) = 1.18 \times 10^{-3}$, plus the mutations since the split, $2\mu_y T = 2.5 \times 10^{-5}$, gives $1.2 \times 10^{-3}$. As for humans, this level is dominated by the diversity that predates the split. For the high level, Dodd and DeSilva (2016) dated a species-wide decline to about 2.3 million years ago (95% interval between 0.6 and 3.0 million years), and Equation (S14) with $\theta_{anc} = 10^{-3}$ gives $3.7 \times 10^{-3}$, which we rounded to $4 \times 10^{-3}$. Over the interval of the split and the range of substitution rates of gymnosperms (De La Torre et al., 2017), this value lies between about $1.5 \times 10^{-3}$ and $8 \times 10^{-3}$. The closest other genus, the coast redwood, diverged about 52 million years ago (Fu et al., 2023), too far to be aligned at the DNA level (Neale et al., 2022), and was not used. No ratio of transitions to transversions has been published for the giant sequoia. We used 2.5, between the ratios measured in two other Cupressaceae, 2.49 in the Chinese fir (Hao et al., 2026) and 2.78 in *Cupressus chengiana* (Chen et al., 2025). The GC content of SEGI 2.0 is 35.4%.

**Simulation.** Substitutions were simulated with seq-gen v1.3.4 (Rambaut and Grassly, 1997) under HKY85 (Hasegawa et al., 1985). The reference was cut into blocks of 1 Mb, each block was given to seq-gen as the ancestral sequence (`-k1`) with the tree `(low:`$d_1$`,mid:`$d_2$`,high:`$d_3$`);`, in which the three levels are attached directly to the root with branch lengths equal to their divergence (expected substitutions per site), and with its own seed. The option `-t` of seq-gen is the expected ratio of transitions to transversions, from which seq-gen derives the parameter $\kappa$ of HKY85 using the base frequencies, which were set to the base composition of the reference. Positions that are not A, C, G or T were never mutated. We note that an earlier version of the tree, with the reference as a tip on a zero-length branch, occasionally produced a substitution on that branch (once in a 1 Mb block of human chromosome 12). Zero-length branches were, therefore, avoided. The realized divergences and ratios are given in Supplementary Table S6. Since only substitutions were simulated, the coordinates of the mutated genomes are those of the reference. The substitutions of each level are provided as a VCF file, from which the mutated genome can be rebuilt with `bcftools consensus`. The model ignores indels and the heterogeneity of mutation rates along the genome (e.g., the high rate of transitions at CpG sites in mammals, Kong et al., 2012).

**Table S6:** Substitutions simulated with seq-gen (HKY85). Expected: branch length (substitutions per site); realized: substitutions divided by the number of A, C, G and T of the reference; Ts/Tv: realized ratio of transitions to transversions; `-t`: value given to seq-gen; GC: GC content of the reference, used with the other base frequencies as the equilibrium frequencies.

| Genome | Level | Expected | Substitutions | Realized | Ts/Tv | `-t` | GC |
| --- | --- | ---: | ---: | ---: | ---: | ---: | ---: |
| GRCh38 | low | 0.0007 | 2,057,832 | 0.000701 | 2.100 | 2.10 | 0.409 |
| GRCh38 | mid | 0.0008 | 2,350,709 | 0.0008 | 2.100 | 2.10 | 0.409 |
| GRCh38 | high | 0.0015 | 4,401,992 | 0.0015 | 2.099 | 2.10 | 0.409 |
| yeast | low | 0.001 | 12,307 | 0.00101 | 2.750 | 2.75 | 0.384 |
| yeast | mid | 0.005 | 60,693 | 0.00498 | 2.696 | 2.75 | 0.384 |
| yeast | high | 0.015 | 180,764 | 0.0148 | 2.695 | 2.75 | 0.384 |
| giant sequoia | low | 0.001 | 8,094,846 | 0.000999 | 2.497 | 2.50 | 0.354 |
| giant sequoia | mid | 0.0012 | 9,713,108 | 0.0012 | 2.501 | 2.50 | 0.354 |
| giant sequoia | high | 0.004 | 32,307,024 | 0.00399 | 2.493 | 2.50 | 0.354 |
| T2T-CHM13 | low | 0.0007 | 2,180,145 | 0.000699 | 2.097 | 2.10 | 0.408 |
| T2T-CHM13 | mid | 0.0008 | 2,493,040 | 0.0008 | 2.101 | 2.10 | 0.408 |
| T2T-CHM13 | high | 0.0015 | 4,673,242 | 0.0015 | 2.097 | 2.10 | 0.408 |

##### S3.1.3 Molecules

Each dataset contains 10 million molecules: 2,000,000 endogenous (20%) and 8,000,000 bacterial (80%). Molecule lengths were drawn from the length distribution of cth842 (gargammel file `cth842.isize.gz`, 19.6 million molecules, between 35 and 291 bp, mean 56.05 bp, Yaka et al., 2021). Endogenous molecules were sampled from the unmodified reference with fragSim from gargammel (Renaud et al., 2017) (`-f` with the length distribution of cth842) and the substitutions of each level were then applied to them. Since only substitutions were simulated, this is equivalent to sampling the molecules from the mutated genome at the same coordinates, which we verified on the yeast genome (identical output for 20,000 molecules). Every molecule was checked against the reference before mutation. Within a genome, the endogenous molecules have the same coordinates at every level of divergence and damage, and the same 8,000,000 bacterial molecules were used in all 36 datasets, so that the differences between the datasets of a genome are due to the divergence and the damage alone. The endogenous and bacterial molecules of a dataset were shuffled together, so that the reads are in random order. An endogenous fraction of 20% is optimistic for most ancient bones, where it is often below 1% (Carpenter et al., 2013; Pinhasi et al., 2015), but it gives enough endogenous reads to measure sensitivity precisely while keeping exogenous reads in the majority.

**Bacteria.** The bacterial molecules were drawn from the microbial community of the Kostenki 14 bone (Seguin-Orlando et al., 2014), profiled with metaBIT (Louvel et al., 2016) and distributed with gargammel (`make bacterialex`). This profile was also the source of the bacterial background of the benchmark of strobealign-HRY (Tolstoganov and Sahlin, 2026). The profile lists 27 genomes. Nine of them are viruses, viroids or satellites, which account for 60% of the weight, and two of these are shorter than 400 bp. These were removed and the weights of the 18 bacterial genomes were renormalized to sum to one (Supplementary Table S7). As in gargammel, each bacterial molecule was assigned to a species with a probability equal to its weight (multinomial draw with a fixed seed) and then to a uniform position in its genome. Bacterial molecules received the same damage as endogenous molecules, so that damage alone cannot separate endogenous from bacterial reads. In real samples part of the bacterial DNA is modern and undamaged.

**Table S7:** Bacterial community: the 18 bacterial genomes of the metaBIT profile of Kostenki 14 (Louvel et al., 2016; Seguin-Orlando et al., 2014) distributed with gargammel, with their weights renormalized after removing the 9 viral entries. Names are those of the profile; several have since been renamed (e.g., *Propionibacterium acnes* is now *Cutibacterium acnes*). Molecules: bacterial molecules drawn from each genome (identical in every dataset).

| Species (metaBIT) | Assembly | Size (Mb) | Weight | Molecules |
|---|---|---:|---:|---:|
| *Streptosporangium roseum* | GCF_000024865.1 | 10.37 | 0.2725 | 2,179,259 |
| *Pseudomonas caeni* | GCF_000421765.1 | 3.02 | 0.1594 | 1,275,785 |
| *Mesorhizobium loti* | GCF_000502975.1 | 6.53 | 0.0640 | 512,253 |
| *Thiobacillus denitrificans* | GCF_000012745.1 | 2.91 | 0.0620 | 496,546 |
| *Caulobacter vibrioides* | GCF_000372645.1 | 4.43 | 0.0510 | 407,868 |
| *Anaeromyxobacter dehalogenans* | GCF_000013385.1 | 5.01 | 0.0493 | 394,548 |
| *Propionibacterium acnes* | GCF_000008345.1 | 2.56 | 0.0467 | 372,522 |
| *Sorangium cellulosum* | GCF_000067165.1 | 13.03 | 0.0385 | 308,643 |
| *Rhodopseudomonas palustris* | GCF_000195775.1 | 5.47 | 0.0384 | 307,862 |
| *Chlorobium phaeobacteroides* | GCF_000020545.1 | 2.74 | 0.0357 | 285,845 |
| *Amycolatopsis halophila* | GCF_000504245.1 | 5.55 | 0.0301 | 240,235 |
| *Clavibacter michiganensis* | GCF_000355695.1 | 3.06 | 0.0238 | 190,510 |
| *Cellulomonas fimi* | GCF_000212695.1 | 4.27 | 0.0232 | 185,049 |
| *Patulibacter medicamentivorans* | GCF_000240225.1 | 5.09 | 0.0221 | 177,084 |
| *Turicella otitidis* | GCF_000296405.1 | 2.12 | 0.0213 | 169,502 |
| *Burkholderia mallei* | GCF_000152305.1 | 5.94 | 0.0213 | 169,924 |
| *Burkholderia thailandensis* | GCF_000170395.1 | 6.56 | 0.0204 | 163,489 |
| *Micrococcus luteus* | GCF_000309825.1 | 2.28 | 0.0203 | 163,076 |

###### S3.1.4 Damage

Deamination was simulated with deamSim from gargammel (`-profile`) using the empirical profiles of three samples distributed with gargammel (Supplementary Table S8 and Supplementary Figure S4): ATP2 from El Portalón, Atapuerca (high damage, Günther et al., 2015), cth842 from Çatalhöyük (medium damage, libraries not treated with uracil-DNA-glycosylase, Yaka et al., 2021) and Ust'-Ishim (low damage, Fu et al., 2014). Part of the libraries of Ust'-Ishim were treated with uracil-DNA-glycosylase and endonuclease VIII (Fu et al., 2014), which is consistent with its low rates, although the libraries used to build the profile distributed with gargammel are not documented. The profiles hold 20 positions from each end, and deamSim applies the rate of the 20th position to the rest of the molecule.

**Table S8:** Damage profiles used with deamSim (`-profile`), distributed with gargammel. 5' C→T: frequency at the first base and mean over positions 11 to 20 from the 5' end; 3' G→A and 3' C→T: frequency at the last base; the last column is the mean G→A over positions 11 to 20 from the 3' end.

| Level | Sample | 5' C→T (1) | 5' C→T (11-20) | 3' G→A (1) | 3' C→T (1) | 3' G→A (11-20) |
|---|---|---:|---:|---:|---:|---:|
| low | Ust'-Ishim (Fu et al., 2014) | 0.022 | 0.003 | 0.000 | 0.039 | 0.000 |
| medium | cth842 (Yaka et al., 2021) | 0.409 | 0.013 | 0.412 | 0.000 | 0.014 |
| high | ATP2 (Günther et al., 2015) | 0.313 | 0.056 | 0.314 | 0.000 | 0.057 |

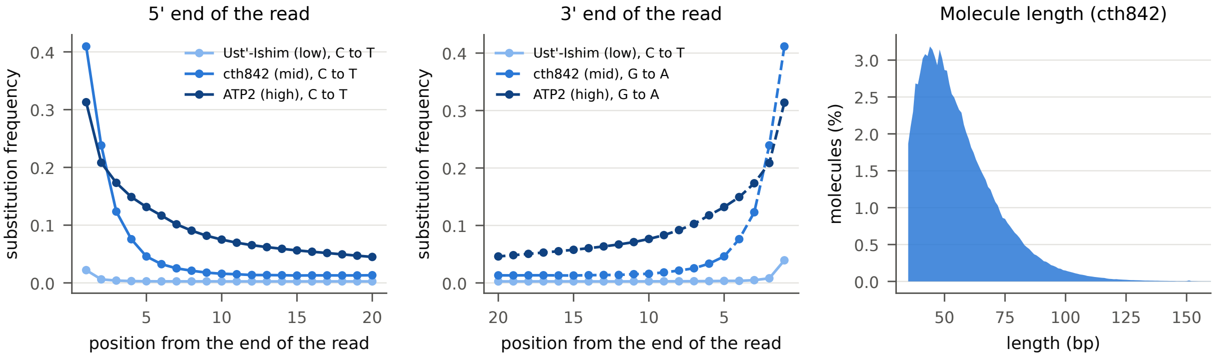

**Figure S4:** Damage profiles and molecule lengths. Left and middle: frequency of C to T (solid) and G to A (dashed) by position from the 5' and 3' ends of the reads in the three profiles used with deamSim. The profile of Ust'-Ishim has C to T at both ends, as expected for a single-stranded library. Right: length distribution of the molecules of cth842 used for every dataset.

##### S3.1.5 Sequencing and merging

Adapters were added to the damaged molecules with adptSim (`-l 125`) and one pair of 2×125 bp reads was simulated per molecule with ART MountRainier (Huang et al., 2012) (`-ss HS25 -amp -na -p -l 125 -c 1`), which emulates the substitution and indel errors and the quality scores of the Illumina HiSeq 2500. Reads were trimmed and merged with leeHom (Renaud et al., 2014) (`-ancientdna`, default adapters). Only merged reads were kept and aligned, as is common practice for aDNA. Between 96.3% and 96.3% of the molecules yielded a merged read, about 9.63 million per dataset (Supplementary Table S9). The remaining pairs, about 3.7% of the molecules, were not merged. They do not come from long molecules, since only about 0.002% of the molecules of cth842 are too long for the two reads to overlap. Most of them carry an indel simulated by ART in one of the mates. We checked the first 3,000 unmerged pairs of a dataset of an earlier design of this study (yeast, low divergence and low damage), made with the same simulation pipeline (`16_unmerged_check.py`). In 79.2% of them, at least one mate differed from its molecule at more than three positions when compared without indels, which sequencing errors alone do not explain. In that dataset, the proportion of unmerged pairs was the same for endogenous and bacterial molecules (between 3.4% and 4.1% for each of the 19 sources, 3.7% for the endogenous molecules). Read names carry the identifier of the molecule, which links every read to its true origin, its true coordinates, its damage events and its substitutions.

**Table S9:** The 36 datasets. Each dataset has 10 million molecules (2,000,000 endogenous, 8,000,000 bacterial). Merged: reads produced by leeHom (percentage of the molecules). Endogenous: merged endogenous reads, the denominator of the accuracy. The last three columns are the mean number of differences to the reference per endogenous merged read caused by divergence (seq-gen), damage (deamSim) and sequencing errors remaining after merging (ART and leeHom), computed from the simulation truth for GRCh38 and yeast (the merged reads of the giant sequoia and T2T-CHM13 were not kept, so that these columns are empty for these genomes, whose endogenous reads are counted from the evaluation).

| Genome | Div. | Damage | Merged | Endogenous | Div./read | Damage/read | Errors/read |
| --- | --- | --- | ---: | ---: | ---: | ---: | ---: |
| GRCh38 | low | low | 9,626,919 (96.27%) | 1,925,432 | 0.0391 | 0.0446 | 0.0134 |
| GRCh38 | low | mid | 9,627,115 (96.27%) | 1,925,107 | 0.0392 | 0.5093 | 0.0133 |
| GRCh38 | low | high | 9,626,409 (96.26%) | 1,925,529 | 0.0392 | 0.9694 | 0.0133 |
| GRCh38 | mid | low | 9,627,259 (96.27%) | 1,925,656 | 0.0449 | 0.0446 | 0.0134 |

| Genome | Div. | Damage | Merged | Endogenous | Div./read | Damage/read | Errors/read |
| --- | --- | --- | ---: | ---: | ---: | ---: | ---: |
| GRCh38 | mid | mid | 9,626,784 (96.27%) | 1,924,974 | 0.0449 | 0.5091 | 0.0133 |
| GRCh38 | mid | high | 9,626,639 (96.27%) | 1,925,460 | 0.0449 | 0.9694 | 0.0133 |
| GRCh38 | high | low | 9,627,318 (96.27%) | 1,925,552 | 0.0841 | 0.0446 | 0.0133 |
| GRCh38 | high | mid | 9,626,525 (96.27%) | 1,924,941 | 0.0841 | 0.5093 | 0.0133 |
| GRCh38 | high | high | 9,626,548 (96.27%) | 1,925,409 | 0.0840 | 0.9694 | 0.0132 |
| yeast | low | low | 9,626,731 (96.27%) | 1,925,088 | 0.0567 | 0.0419 | 0.0132 |
| yeast | low | mid | 9,626,968 (96.27%) | 1,925,687 | 0.0567 | 0.4786 | 0.0132 |
| yeast | low | high | 9,626,135 (96.26%) | 1,925,580 | 0.0566 | 0.9111 | 0.0131 |
| yeast | mid | low | 9,626,098 (96.26%) | 1,925,083 | 0.2781 | 0.0419 | 0.0130 |
| yeast | mid | mid | 9,627,047 (96.27%) | 1,926,000 | 0.2782 | 0.4786 | 0.0132 |
| yeast | mid | high | 9,626,252 (96.26%) | 1,925,750 | 0.2781 | 0.9113 | 0.0132 |
| yeast | high | low | 9,626,248 (96.26%) | 1,925,630 | 0.8301 | 0.0419 | 0.0132 |
| yeast | high | mid | 9,627,912 (96.28%) | 1,925,939 | 0.8305 | 0.4787 | 0.0131 |
| yeast | high | high | 9,625,767 (96.26%) | 1,925,293 | 0.8304 | 0.9114 | 0.0130 |
| giant sequoia | low | low | 9,626,193 (96.26%) | 1,925,642 | | | |
| giant sequoia | low | mid | 9,626,659 (96.27%) | 1,925,360 | | | |
| giant sequoia | low | high | 9,625,612 (96.26%) | 1,924,808 | | | |
| giant sequoia | mid | low | 9,626,617 (96.27%) | 1,925,222 | | | |
| giant sequoia | mid | mid | 9,626,723 (96.27%) | 1,925,271 | | | |
| giant sequoia | mid | high | 9,625,732 (96.26%) | 1,924,775 | | | |
| giant sequoia | high | low | 9,626,302 (96.26%) | 1,925,254 | | | |
| giant sequoia | high | mid | 9,626,705 (96.27%) | 1,925,245 | | | |
| giant sequoia | high | high | 9,625,825 (96.26%) | 1,925,005 | | | |
| T2T-CHM13 | low | low | 9,626,492 (96.26%) | 1,925,170 | | | |
| T2T-CHM13 | low | mid | 9,626,821 (96.27%) | 1,925,655 | | | |
| T2T-CHM13 | low | high | 9,625,907 (96.26%) | 1,925,228 | | | |
| T2T-CHM13 | mid | low | 9,625,739 (96.26%) | 1,925,201 | | | |
| T2T-CHM13 | mid | mid | 9,627,211 (96.27%) | 1,925,746 | | | |
| T2T-CHM13 | mid | high | 9,626,074 (96.26%) | 1,925,409 | | | |
| T2T-CHM13 | high | low | 9,625,866 (96.26%) | 1,925,282 | | | |
| T2T-CHM13 | high | mid | 9,627,004 (96.27%) | 1,925,709 | | | |
| T2T-CHM13 | high | high | 9,626,133 (96.26%) | 1,925,496 | | | |

##### S3.2 Empirical data

Since not every feature of real aDNA libraries can be simulated, we also aligned the reads of three teeth from Hansen et al. (2017) (ENA PRJEB18722) to GRCh38: H4T (ERR1777533) and H6T (ERR1777539), from historical individuals from Denmark (about 1650 to 1850 AD), and V7T (ERR1777565), from a Viking Age individual, with endogenous human fractions of 18.0%, 20.7% and 24.9% (Hansen et al., 2017). With mapDamage2.0, Hansen et al. (2017) (S1 Table) estimated a C to T frequency at the first position of 0.150, 0.182 and 0.307 for H4T, H6T and V7T, a fraction of deaminated cytosines in single-stranded overhangs ($\delta_s$) of 0.47, 0.56 and 0.57 and an overhang parameter ($\lambda$) of 0.46, 0.44 and 0.32, with mean lengths of the mapped sequences of 57.0, 42.9 and 77.1 bp and contamination estimates of 0.17% for H4T and 1.9% for V7T (none for H6T). On the alignments of `bwa aln -n 0.01 -o 2 -l 16500` in this study, the C to T frequency at the first base was 0.157, 0.187 and 0.323. In ENA, these samples are named M4_T, M6_T and V7_T; the historical samples H1 to H10 of Hansen et al. (2017) (29 extracts) are the 29 samples whose names start with M. The libraries are blunt-end double-stranded libraries, and no treatment with uracil-DNA-glycosylase is mentioned. They were sequenced as 100 bp single-end reads on an Illumina HiSeq 2500, and adapters were removed with AdapterRemoval and Cutadapt, keeping reads of at least 30 bp (Hansen et al., 2017). Four million trimmed reads per library were submitted to ENA, and these were aligned as they are (FASTQ files of ENA, MD5 sums checked). A read shorter than 100 bp is, therefore, a complete molecule, while a read of 100 bp may be part of a longer one, whose 3’ end is not a molecule end. BreWeRY scored these single-end reads as merged reads, with C to T raised at the 5’ end and G to A at the 3’ end. In ENA, the libraries of H4T and H6T carry the sample aliases M4_T and M6_T. This correspondence was inferred from the design of the study, whose only group of ten individuals with tooth, petrous and parietal libraries is named M1 to M10 in ENA. Since the true origin of the reads is unknown, we report the number of reads mapped at each mapping quality threshold and the damage pattern of the mapped reads (Supplementary Section S3.4).

#### S3.3 Aligners, versions and command lines

Every aligner was given the merged reads of a dataset (`merged.fq.gz`), or the FASTQ file of a tooth, and the unmodified reference, and was run with six threads (`T=6` below), or 16 threads for the giant sequoia and T2T-CHM13 (Supplementary Section S3.4). Indexes were built once per genome, and their construction was not included in the alignment times (Supplementary Table S14). They were built with `bwa index -a bwtsw`, `bowtie2-build` (four threads) and `brewery index` (default settings, Supplementary Section S1). The GRCh38 indexes were built one at a time. The bwa and Bowtie2 indexes of the giant sequoia and T2T-CHM13 were built on the same virtual machine for an earlier design of this study, and their BreWeRY indexes on the desktop computer that aligned these two genomes. The yeast indexes of bwa and Bowtie2 were built at the same time as other steps of the pipeline, so their times are indicative only. The command lines are those of `pipeline/05_map.sh`.

**bwa aln, default.** bwa v0.7.19-r1273 (Li and Durbin, 2009), compiled from source with its own Makefile. Default parameters are `-n 0.04 -o 1 -e -1 -i 5 -d 10 -l 32 -k 2 -M 3 -O 11 -E 4`.

```
bwa aln -t T ref reads.fq.gz > aln.sai; bwa samse ref aln.sai reads.fq.gz > out.sam
```

**bwa aln, aDNA parameters.** As above with `-n 0.01 -o 2 -l 16500`. A seed length longer than the reads disables seeding, a choice motivated by the concentration of damage at the 5’ end of the reads, which is the seed region of bwa (Schubert et al., 2012). `-n 0.01 -o 2` with seeding disabled is the setting most commonly used in aDNA studies (de Filippo et al., 2018; Kircher, 2012) and recommended by the benchmark of Oliva et al. (2021) (nf-core/eager uses the equivalent `-n 0.01 -o 2 -l 1024`, Fellows Yates et al., 2021). The CPU times of the other aligners are given relative to this setting.

```
bwa aln -t T -n 0.01 -o 2 -l 16500 ref reads.fq.gz > aln.sai; bwa samse ...
```

**Bowtie2.** Bowtie2 v2.5.5 (Langmead and Salzberg, 2012), precompiled binary from the authors. Poullet and Orlando (2020) recommended the end-to-end mode with the `-sensitive` preset (“the Bowtie2 mapping conditions recommended (sensitive option, end-to-end mode)”), which is the default of Bowtie2 (`-D 15 -R 2 -N 0 -L 22 -i S,1,1.15`).

```
bowtie2 -p T -end-to-end -sensitive -x ref -U reads.fq.gz > out.sam
```

We note that this recommendation was mostly derived from libraries treated with USER enzyme. On untreated libraries, the end-to-end mode lost between 2.93% and 11.15% of the coverage obtained with `bwa aln` without seed while the local mode gained up to 2.63% (Poullet and Orlando, 2020). On yeast, we, therefore, also ran the local mode with the `-sensitive-local` preset, which is the default of nf-core/eager for aDNA (Fellows Yates et al., 2021), and with `-very-sensitive-local`, as used by Tolstoganov and Sahlin (2026) (Supplementary Section S4.9).

**strobealign-HRY.** strobealign v0.18.0-alpha from the release “hry” of the authors (`https://github.com/Itolstoganov/strobealign`, Tolstoganov and Sahlin, 2026), compiled with `RUSTFLAGS=’-C target-cpu=native’ cargo build -release` as recommended by its documentation (Rust 1.97.0). We used the parameters that the authors recommend for aDNA (I. Tolstoganov, personal communication): those of their benchmark (`https://github.com/Itolstoganov/adna_bench`, `simx/config/config.yaml`), hybrid RY-mers with 8 positions encoded as purines/pyrimidines, up to 500 mapping sites tried per read and SSW extension, with a $k$-mer length of 17 and a syncmer parameter of 15, which their benchmark scans and its configuration therefore omits. According to the authors, a newer version of strobealign-HRY has a similar accuracy, so that we kept v0.18.0-alpha.

```
strobealign -adna -ry-len 8 -M 500 -ssw -k 17 -s 15 -v -t T ref.fa reads.fq.gz
> out.sam
```

strobealign assigned a mapping quality of 60 to many bacterial reads aligned over 10 to 14 bases with the rest of the read soft-clipped. Tolstoganov and Sahlin (2026) only retained alignments with an alignment score above 60 in the scoring scheme of strobealign. We applied the same filter to the alignments of strobealign-HRY, setting the other records to unmapped (flag 4, mapping quality 0; `strobealign_hry_as60` in `05_map.sh`). The filtered results are the ones shown in the main text, and the unfiltered results are given in Supplementary Table S16 and Supplementary Figure S13. The times of the filtered results are those of the unfiltered run and exclude the filtering step. We first ran strobealign-HRY without `-k` and `-s` (the release settings), so that strobealign chose its seed parameters from the read length estimated on the first 500 reads (profile for 50 bp reads, $k = 18$, $s = 14$). These runs were redone with `-k 17 -s 15` (`36_strobe_ks.sh` and `37_strobe_ks_desktop.sh`), except on the giant sequoia, whose index with `-k 17 -s 15` did not fit in the 60 GB of the desktop computer, so that the giant sequoia keeps the release settings, as do the single-thread runs (Supplementary Section S4.4). The two settings are compared in Supplementary Section S4.6. strobealign builds its index in memory at every run. The wallclock time spent reading and indexing the reference, reported by strobealign in each run (`-v`), was subtracted from the wallclock time. The CPU time of indexing was measured once per genome and setting by aligning a single 56 bp read with the same parameters and `-r 56` (for the release settings, `-r 56` selects the same seed parameters as the estimate made from the reads), and was subtracted from the CPU time (Supplementary Table S14). The release settings were run with the virtual memory of strobealign limited (`ulimit -v`) to 27 GB on the virtual machine, so that an index too large for its 29 GB would fail instead of disturbing other processes, and to 56 GB on the desktop computer. With `-k 17 -s 15`, the index of GRCh38 used 22.3 GB of resident memory, but its virtual memory exceeded the limit of 27 GB, so that all runs with `-k 17 -s 15` were made without a limit on virtual memory, on both computers. For the giant sequoia and T2T-CHM13, strobealign-HRY was rebuilt on the desktop computer from the same source (release “hry”, commit 4be2dcc), because the first build, compiled with `target-cpu=native` on the virtual machine, used AVX-512 instructions that the processor of the desktop computer lacks. Both builds gave identical alignments on 500,000 GRCh38 reads. The indexing cost on these two genomes was measured with the rebuilt one and subtracted, as for the other genomes.

**BreWeRY, default settings.** Commit `16a9bed`, compiled with CMake in Release mode (`-O3`, `-mpopcnt`). Without options, BreWeRY uses `-n 0.02 -o 2 -l 16500` (`-fast`), an RY budget of `-ry-err 0.005`, the positional damage model estimated from the reads for a double-stranded library (`-damage auto`, Supplementary Section S2.4) and a per-read work budget of $2^{22}$ units (`-max-work 4194304`, Supplementary Section S2.6). The fixed model below is only the starting point of the estimate and the model used when the input has fewer than 10,000 informative reads.

```
brewery aln -t T -sam -f out.sam ref reads.fq.gz
```

**BreWeRY, fixed damage model.** `-damage 0.3`: the positional model with $\delta_{end} = 0.3$, $\lambda = 0.1$ and $\delta_{floor} = 0.1$, which was the default of BreWeRY before the estimate. Run on every dataset and on the teeth.

**BreWeRY, `-adna`.** `-n 0.01 -o 2 -l 16500`, the budget of differences of `bwa aln` with aDNA parameters, with the estimated damage model. Run on yeast and on the teeth.

**Other BreWeRY settings (yeast only).** `-sensitive` (`-n 0.01` with `-ry-err 0.01`, a larger budget of transversions and indels), `-damage-decay 0` (constant model, $\delta = 0.3$ at every position) and `-damage auto-const` (a constant rate estimated from the reads).

Every BreWeRY setting used the default work budget.

The damage profile of Ust'-Ishim has C to T at both ends and no G to A (Supplementary Figure S4), as expected from a single-stranded library. BreWeRY was nevertheless run with its model for double-stranded libraries on every dataset, which scores C to T at the 3' end with the floor rate $\delta_{floor}$ (the estimated floor by default, 0.1 with the fixed model). With `-ss-library`, BreWeRY would score them with the rate of the ends.

We could not include mapAD (Heide and Kelso, 2025), which is algorithmically the closest to BreWeRY. Its documentation states that indexing a human genome requires about 160 GB of memory and that aligning requires about 100 GB on 32 cores, more than the 29 GB of our machine. BWA-PSSM (Kerpedjiev et al., 2014) was not included either, as it is not part of the pipelines commonly used for aDNA (Fellows Yates et al., 2021; Schubert et al., 2014). Software was built as follows: bwa with its Makefile (`make`), strobealign with `RUSTFLAGS='-C target-cpu=native' cargo build -release` using the Rust toolchain pinned by its repository (1.97.0), and BreWeRY with `cmake -S . -B build; cmake -build build` (Release). Bowtie2 was the precompiled binary of its authors.

#### S3.4 Evaluation

**Simulated data.** Read names carry the identifier of the molecule. For every dataset, the truth table (`truth.tsv.gz`) gives for each molecule its source (endogenous or one of the 18 bacteria), its contig, strand, coordinates, number of divergence substitutions and the position and type of every damage event. Alignments were evaluated with `bench/eval_gargammel.py` of the BreWeRY repository, which uses only the primary alignment of each read (secondary and supplementary records are ignored). An endogenous read is *correct* if it is aligned to the contig and the strand of its molecule and if its start or its end, either aligned or with soft clips added back, is within 10 bp of the corresponding end of the molecule. It is *wrong* if it is aligned elsewhere and *not aligned* otherwise. A bacterial read aligned anywhere is a false positive. For a mapping quality threshold $q$, alignments with a mapping quality below $q$ are counted as not aligned. Percentages are given relative to the number of merged endogenous reads of the dataset (the same for every aligner).

Results are given for alignments with a mapping quality of at least 25 and of at least 30, two thresholds commonly used in aDNA studies (Dolenz et al., 2024; Poullet and Orlando, 2020). Since mapping qualities are not computed in the same way by every aligner, the numbers of correct and false alignments are also given for every threshold (Supplementary Figure S8). The sources of the differences to the reference (Supplementary Figure S5) and the reads gained and lost by BreWeRY (Supplementary Table S15) were computed for GRCh38 and yeast only, since the merged reads and the damaged molecules of the giant sequoia and T2T-CHM13 datasets were not kept.

**Teeth.** Without a truth, we counted the reads whose primary alignment had a mapping quality of at least 0, 1, 20, 25, 30 and 37, and measured the damage pattern of the reads with a mapping quality of at least 25: the frequency of C to T at the first 10 positions from the 5’ end, of G to A at the last 10 positions from the 3’ end and of both in the interior of the reads (10 or more bases from both ends), with the reference base taken from the `MD` tag (`20_empirical_stats.py`).

**Damage pattern of the aligned reads.** To test whether an aligner distorts the damage pattern measured on its output, the primary alignments with a mapping quality of at least 25 (`samtools view -q 25 -F 0x904`) were given to bam2prof (Renaud et al., 2015) (`https://github.com/grenaud/bam2prof`, commit 3e2f2b5) with `-both -minq 30 -minl 0 -length 20`, that is, C to T and G to A at both ends, bases with a quality of at least 30, every read length and 20 positions from each end. The `MD` tag was computed against the reference for strobealign, which does not write it. For each run, we computed the root mean square error, in percentage points, between the C to T frequencies at the first 20 positions from the 5’ end and the frequencies of the substitution simulated at the last 20 positions from the 3’ end (G to A, or C to T for Ust’-Ishim), and the frequencies of the gargammel profile the reads were simulated with (`23_damage_fidelity.py`). The measured frequencies also hold sequencing errors and divergence, which are the same for every aligner. For the teeth, which have no simulated profile, the profiles measured on the alignments of the different aligners are compared with each other.

**Runtime.** Runtimes were measured with GNU time (`/usr/bin/time -v`) around the aligner only: the wallclock time, the CPU time (user plus system) and the peak resident memory. For `bwa aln`, the times of `aln` and `samse` were added and the peak memory is the maximum of the two. Since the runtime of the aligners depends on the load of the machine, the aligner runs were made one at a time (`25_tenM.sh`, and `19_round2.sh` for part of the runs of the teeth), with six threads (`-t 6` or `-p 6`), on a virtual machine with eight virtual CPUs of an Intel Xeon processor (Cascade Lake) and 29 GB of RAM. Part of the runs overlapped with simulation jobs running at the lowest priority (`nice -n 19`) on the remaining cores: `26_sim_10M.sh` during the GRCh38 and yeast runs of the other aligners, and `29_regen_local.sh` during the runs of the teeth and the first GRCh38 runs of BreWeRY. The CPU time is, therefore, our main measure of speed, and the wallclock time, which is also reported, is more sensitive to this load. To compare the CPU time of the algorithms without the effect of multithreading, every main aligner was also run on one thread on 500,000 reads of each of the three GRCh38 datasets with medium divergence (Supplementary Section S4.4). The giant sequoia and T2T-CHM13 datasets were simulated and aligned on a desktop computer with an Intel Core Ultra 7 265 processor, with 16 threads per run and one run at a time (`32_sequoia_desktop.sh`), with the same command lines and evaluation. Its CPU times are only compared with those of other aligners on the same computer. Large files that are written once and read rarely (damaged molecules, unmerged reads, alignments and per-read evaluations) were moved to another file system once they were no longer needed.

**Independent check.** The author re-aligned one dataset (GRCh38, Neanderthal divergence, high damage) on the desktop computer with `bwa aln -n 0.01 -o 2 -l 16500` and `samse` and with BreWeRY (six threads each, `verify_desktop.sh`), and counted the reads with a script written for this check, independent of the evaluation above. The counts were identical to those of the benchmark: with a mapping quality of at least 25, BreWeRY placed 1,632,747 endogenous reads correctly and 186 wrongly and aligned 132 bacterial reads, against 1,618,026, 340 and 39 for `bwa aln`. On that computer, BreWeRY needed 0.32 times the CPU time (7,363 against 22,736 s) and 0.31 times the wallclock time (20.5 against 65.5 min) of `bwa aln`, against 0.42 times the CPU time on the virtual machine.

#### S3.5 Reproducibility

The pipeline is in `manuscript/pipeline`: `config.sh` (every parameter, path and seed), `01_index.sh` and `18_indexes_v2.sh` (indexes), `02_mutate.py` (seq-gen substitutions, VCF), `03_fragments.py` (molecule bookkeeping), `04_simulate.sh` and `26_sim_10M.sh` (molecules, damage, sequencing, merging), `05_map.sh` (aligners and evaluation), `19_round2.sh` and `25_tenM.sh` (the runs of the study, one at a time), `06_summarize.py` (tables), `07_error_budget.py` (sources of differences), `08_check_bib.py` (verification of every DOI of the bibliography against Crossref), `10_figures.py` (figures), `12_numbers.py` and `13_tables.py` (every number and table of the text), `14_lost_reads.py` (Supplementary Table S15), `16_unmerged_check.py` (unmerged pairs), `20_empirical_stats.py` (teeth), `22_damage_profiles.sh` and `23_damage_fidelity.py` (damage pattern of the aligned reads), `27_single_thread.sh` and `28_single_thread.py` (Supplementary Section S4.4), `32_sequoia_desktop.sh` `sequoia_desktop_setup.sh` and `chm13_desktop_setup.sh` (the giant sequoia and T2T-CHM13, on the desktop computer), `36_strobe_ks.sh`, `37_strobe_ks_desktop.sh` and `38_strobe_ks_compare.py` (strobealign-HRY with `-k 17 -s 15`, Supplementary Section S4.6), `33_gc_bias.py` and `35_gc_sim.py` (Supplementary Section S4.14), and `34_bias_checks.py` (Supplementary Section S4.13). The truth tables, the conversion of the ART reads to BAM and the evaluation use `bench/rcrs/gargammel_truth.py`, `bench/rcrs/fq2ubam.py` and `bench/eval_gargammel.py` from the BreWeRY repository. Software versions: gargammel (fragSim, deamSim, adptSim; git 1a8ba6b), ART MountRainier 2016-06-05 shipped with gargammel, leeHom (git bbddce1), seq-gen 1.3.4, samtools 1.10, bam2prof (git 3e2f2b5), Python 3.8.10 and matplotlib 3.7.5. The literature search behind the choices of Supplementary Section S3.1, and its verification, are documented in `manuscript/research`.

### S4 Results

This section gives the results summarized in Section 3 and Figure 1 of the main text in more detail, together with the results on yeast, on the giant sequoia and on T2T-CHM13, the checks for biases of the alignments and every run.

#### S4.1 Damage is the main source of differences to the reference

To quantify where the differences between aDNA reads and the reference come from, we compared every merged endogenous read with the true molecule before and after damage and with the substitutions introduced in its genome (see Supplementary Figure S5 and Supplementary Table S9). Sequencing errors that remained after the mates were merged by leeHom were rare (0.013 per read, i.e., 0.024% of the bases, over the 18 datasets of GRCh38 and yeast, see Supplementary Section S3.4). On GRCh38, damage caused on average 0.04, 0.51 and 0.97 differences per read for the low, medium and high damage profiles (0.08%, 0.91% and 1.73% of the bases). In comparison, divergence caused between 0.039 and 0.084 differences per read, from a present-day Eurasian to a Neanderthal. With the medium and high damage profiles, damage was between 6 and 25 times more frequent than divergence on GRCh38 and between 38 and 73 times more frequent than sequencing errors, and was, therefore, the main source of differences to the reference. With the low damage profile, whose rates are consistent with a library treated with uracil-DNA-glycosylase, damage was as frequent as divergence or less. On the yeast genome, divergence caused between 0.057 and 0.830 differences per read and was of the same order as damage (0.48 and 0.91 per read with the medium and high damage profiles), or larger, at the two most divergent levels.

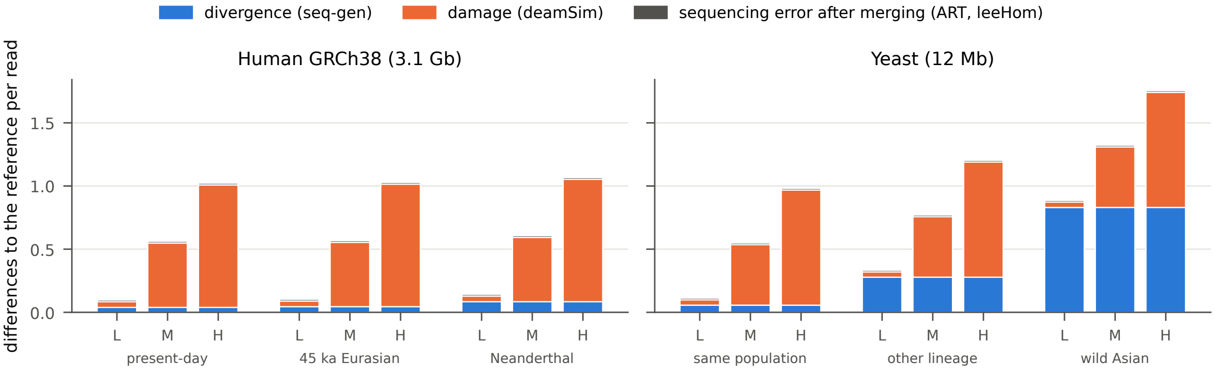

**Figure S5:** Mean number of differences to the reference per endogenous merged read, by cause, for the 18 datasets of GRCh38 and yeast (one panel per genome; the merged reads of the giant sequoia and T2T-CHM13 were not kept; L, M and H: low, medium and high damage; the divergence level is given below each group), computed from the simulation truth.

#### S4.2 Endogenous reads placed correctly

The number of endogenous reads placed correctly on the nine datasets simulated from GRCh38 is shown in Supplementary Figure S6, whatever their mapping quality (a) and with a mapping quality of at least 25 (b), together with the reads placed wrongly at that threshold (c). Every value is given in Supplementary Table S16. The maximum that can be reached is below 100% since some reads fall in repeats or are too short to be placed uniquely. Over the nine datasets, BreWeRY placed 85.3% of the endogenous reads correctly with a mapping quality of at least 25, against 84.9% for `bwa aln` with aDNA parameters, 84.2% for `bwa aln` with default parameters, 78.7% for Bowtie2 and 78.2% for strobealign-HRY.

The gain of BreWeRY over `bwa aln` with aDNA parameters depends on the damage. With the low damage profile, BreWeRY placed 85.6% of the endogenous reads correctly with a mapping quality of at least 25, against 85.6% for `bwa aln` (2,247 more reads over the three datasets). With the medium damage profile, it placed 24,129 more reads correctly. With the high damage profile, BreWeRY placed 84.8% of the reads correctly against 84.1% (42,998 more reads), and placed 0.89 reads wrongly per 10,000 against 1.73 (Supplementary Figure S6c). For the dataset with medium divergence and high damage, this amounts to 14,122 more reads placed correctly, and 168 reads placed wrongly against 329. With the medium damage profile, BreWeRY also placed fewer reads wrongly than `bwa aln` (135 against 148 over the three datasets, 0.23 against 0.26 per 10,000), but with the low damage profile it placed slightly more (19 against 12, 0.03 against 0.02 per 10,000). On the three datasets with high damage, 60,980 reads were placed correctly with a mapping quality of at least 25 by BreWeRY but not by `bwa aln`, and 17,982 the reverse. Of the former, 26.2% were reads whose divergence and sequencing errors were within the budget of differences of `bwa aln` but whose damage events pushed them over it, and most of the others had all their differences within that budget (see Supplementary Table S15).

The differences between aligners mostly reflect how they handle damage. On the datasets with high damage, BreWeRY placed correctly 86.0% of the undamaged reads and 76.3% of the reads with four damage events or more, against 86.4% and 64.6% for `bwa aln` with aDNA parameters (see Supplementary Figure S7). Bowtie2 in end-to-end mode, which Poullet and Orlando (2020) found to perform best on libraries treated with USER enzyme, placed correctly 90.0% of the undamaged reads and 21.2% of the reads with two events. However, reads with many damage events are a minority even with the high damage profile (2.1% of the reads have four events or more), which limits the overall gain. With the low damage profile, Bowtie2 placed more reads correctly than any other aligner (89.0%), but placed 6.67 reads wrongly per 10,000 (Supplementary Figure S6).

The gain also depends on the threshold on the mapping quality. Without a threshold, BreWeRY placed 91.4% of the reads correctly on the datasets with high damage, against 90.2% for `bwa aln` with aDNA parameters (Supplementary Figure S6a). `bwa aln` assigns a mapping quality of exactly 25 to a unique hit whose number of mismatches equals its budget of differences, which is often the case for damaged reads, so that part of its correct alignments fall below a threshold of 30 (82.6% against 84.8% for BreWeRY; see Supplementary Figure S11). Conversely, BreWeRY can give an undamaged read a lower mapping quality than `bwa aln`, since another locus that differs from the read only by substitutions compatible with damage is counted as a suboptimal hit. On the datasets with high damage, both aligners placed 92.3% of the undamaged reads correctly whatever their mapping quality, but BreWeRY placed fewer of them with a mapping quality of at least 25 (see above). Curves of correct against false alignments for every threshold are given in Supplementary Figure S8. Divergence had little effect on these results, since the three levels simulated for GRCh38 are small compared with damage (for instance, 84.9% and 84.8% for BreWeRY with high damage at the lowest and highest divergence).

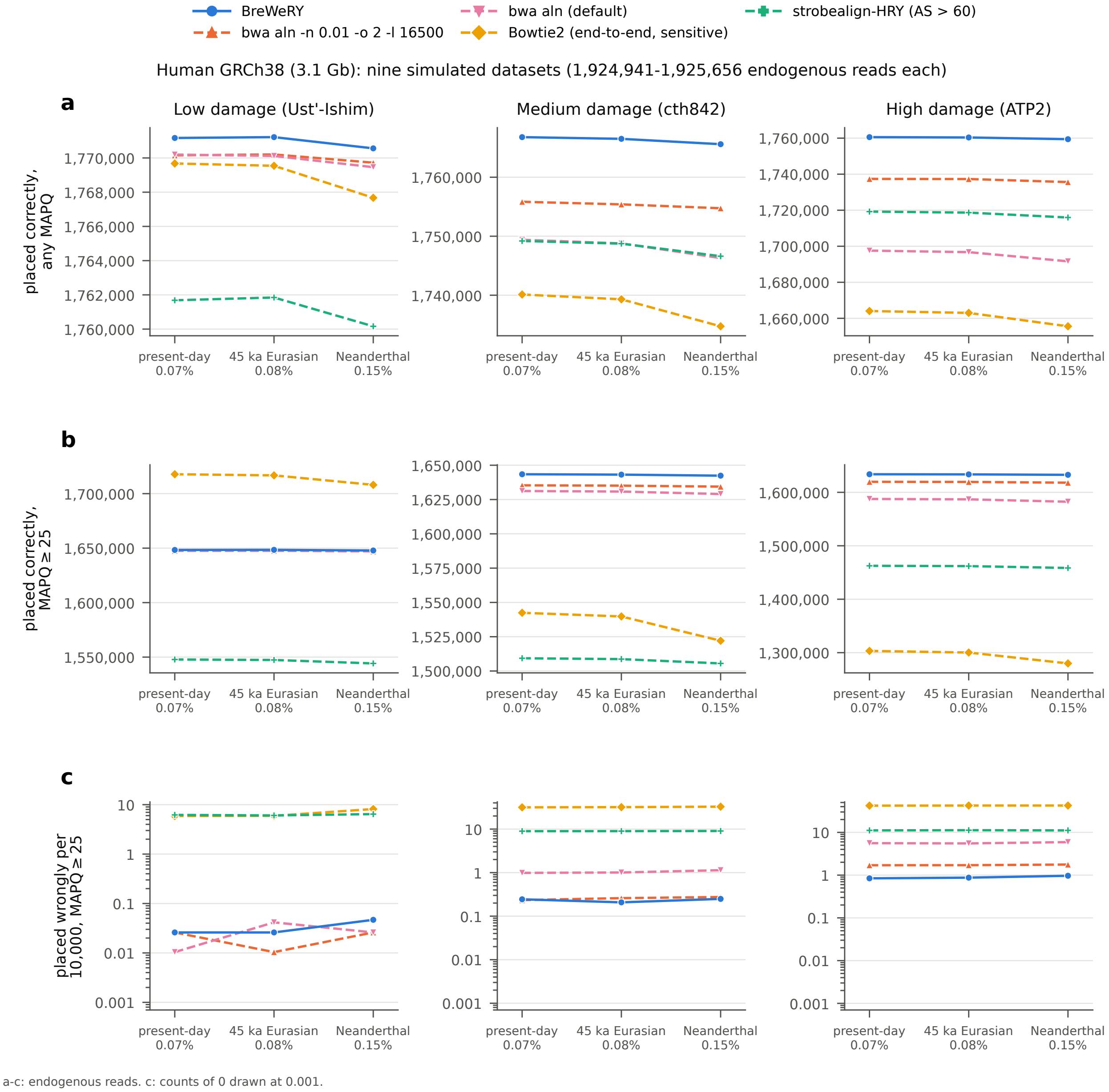

**Figure S6:** Accuracy on the nine datasets simulated from the human reference GRCh38, for the low, medium and high damage profiles (columns) and the three divergence levels (x-axis; see Supplementary Table S4). (a) Number of endogenous reads placed correctly, whatever their mapping quality. (b) Number of endogenous reads placed correctly with a mapping quality of at least 25. (c) Endogenous reads placed wrongly with a mapping quality of at least 25, per 10,000 endogenous reads (log scale; counts of 0 would be drawn at 0.001, below one read in 1.9 million). strobealign-HRY alignments were filtered on their alignment score as in Tolstoganov and Sahlin (2026). Results at a mapping quality of at least 30 and as percentages are in Supplementary Figures S11 and S10, and those for yeast in Supplementary Figure S16.

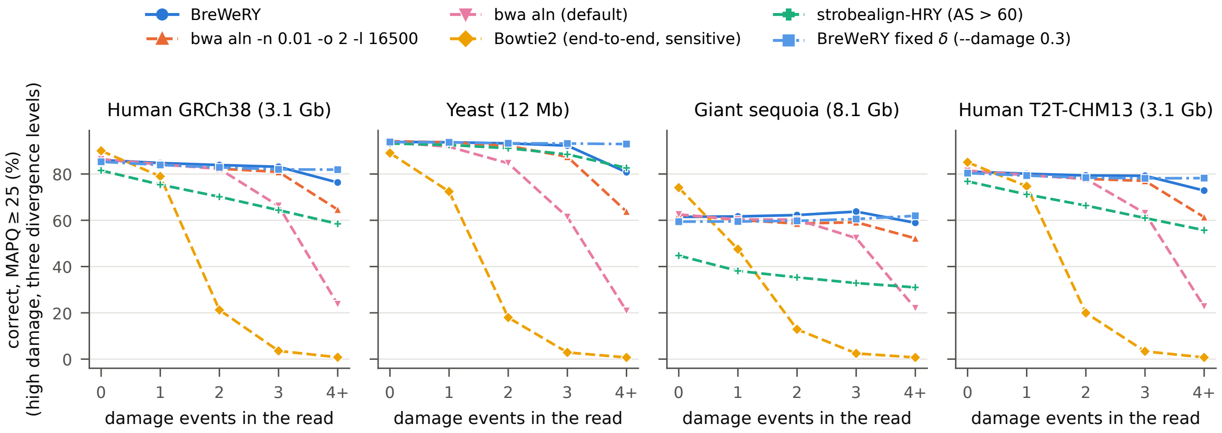

**Figure S7:** Endogenous reads placed correctly with a mapping quality of at least 25, as a percentage of the endogenous reads with the same number of damage events, on the datasets with high damage (three divergence levels pooled), for each genome. BreWeRY with the fixed damage model (`-damage 0.3`) is shown with the aligners of the main text.

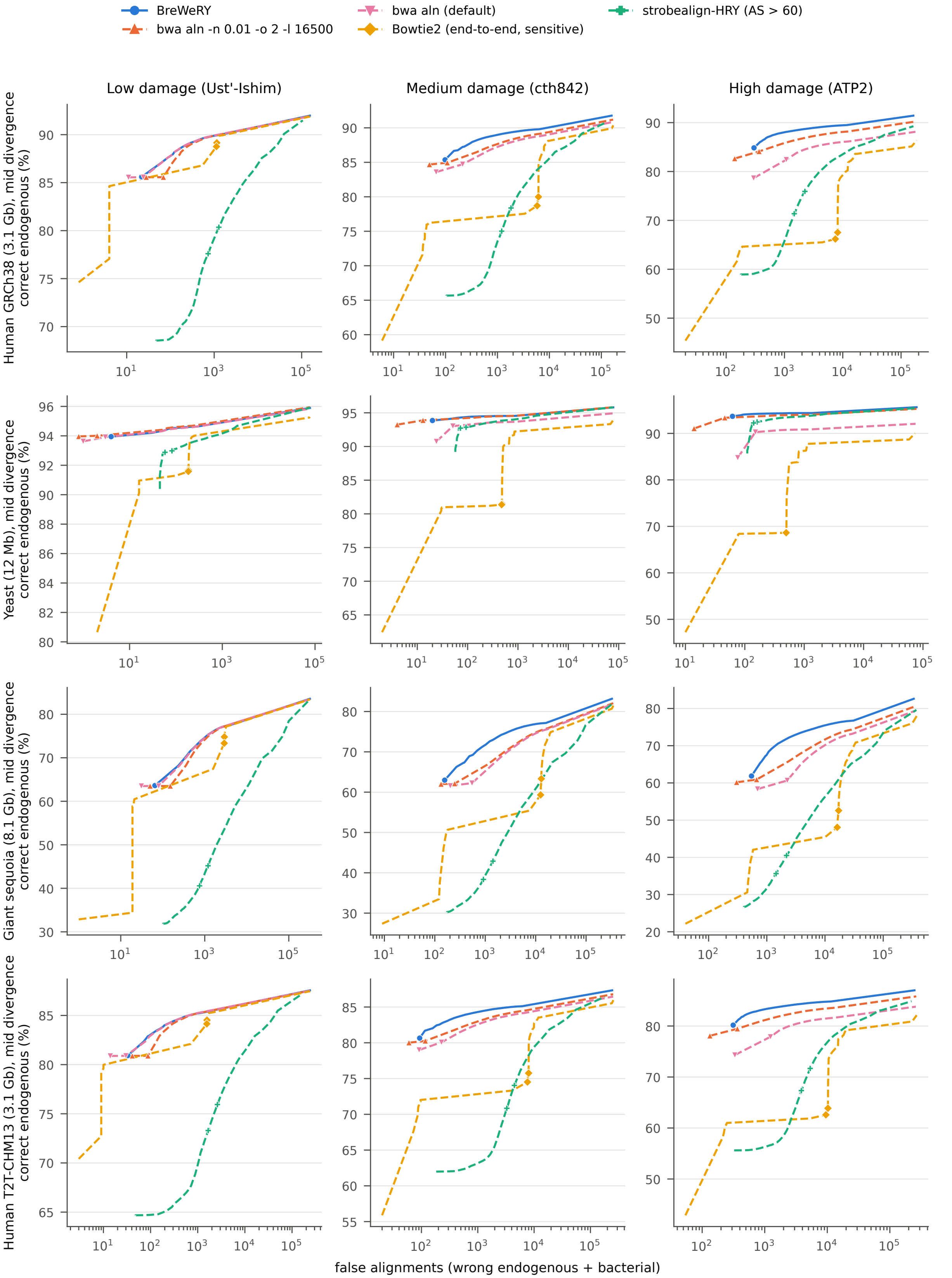

**Figure S8:** Correct endogenous alignments as a function of the number of false alignments (endogenous reads placed at a wrong position plus bacterial reads aligned) when the mapping quality threshold varies from the highest value to 0, for the datasets with medium divergence (one row per genome). Markers: thresholds of 25 and 30. A curve further up and to the left is better. Since mapping qualities are not calibrated in the same way by every aligner, these curves compare the aligners independently of the threshold.

##### S4.3 Bacterial reads and computational cost

Over the nine datasets, `bwa aln` with aDNA parameters and Bowtie2 aligned 490 and 18 bacterial reads with a mapping quality of at least 25, and BreWeRY 612 (0.1, 0.0 and 0.1 per 10,000 bacterial reads; Supplementary Figure S9a). The difference between BreWeRY and `bwa aln` depends on the damage. With the low damage profile, BreWeRY aligned fewer bacterial reads than `bwa aln` (51 against 202 over the three datasets), as many with the medium damage profile (170 against 172) and more with the high damage profile (391 against 116). Even with high damage, this remained 0.2 bacterial reads per 10,000. On the three datasets with high damage, the bacterial reads aligned by BreWeRY were short (39 bp on average, against 56 bp for all bacterial reads) and carried 1.24 damage events on average, about as many as bacterial reads of the same lengths (1.29). Those aligned by `bwa aln` were as short (41 bp) but carried fewer damage events than bacterial reads of the same lengths (0.77 against 1.32), and 52% of them had none, against 25% for BreWeRY. BreWeRY, therefore, did not select damaged bacterial reads, but it did not reject the damaged ones as `bwa aln` did. Without the filter on the alignment score used by its authors, strobealign-HRY aligned 16.1 bacterial reads per 10,000, against 0.1 with it (see Supplementary Figure S13).

Over the nine datasets, BreWeRY required 0.37 times the CPU time of `bwa aln` with aDNA parameters (Supplementary Figure S9b), from 0.32 times with low damage to 0.41 times with high damage, and 0.35 times its wallclock time. This includes the estimation of the damage model from the reads. `bwa aln` with default parameters, Bowtie2 and strobealign-HRY, which use seeds, required 0.04, 0.01 and 0.13 times the CPU time of `bwa aln` with aDNA parameters, which disable seeding. The CPU times of the aligners on a single thread are given in Supplementary Section S4.4. The peak memory of BreWeRY was 6.4 GB, against 4.4 GB for `bwa aln` and 3.3 GB for Bowtie2 (Supplementary Figure S9c). This includes the reads that BreWeRY keeps in memory while it estimates the damage model. strobealign-HRY, which builds its index in memory at every run, required 22.3 GB. The time and memory needed to build the indexes are given in Supplementary Table S14.

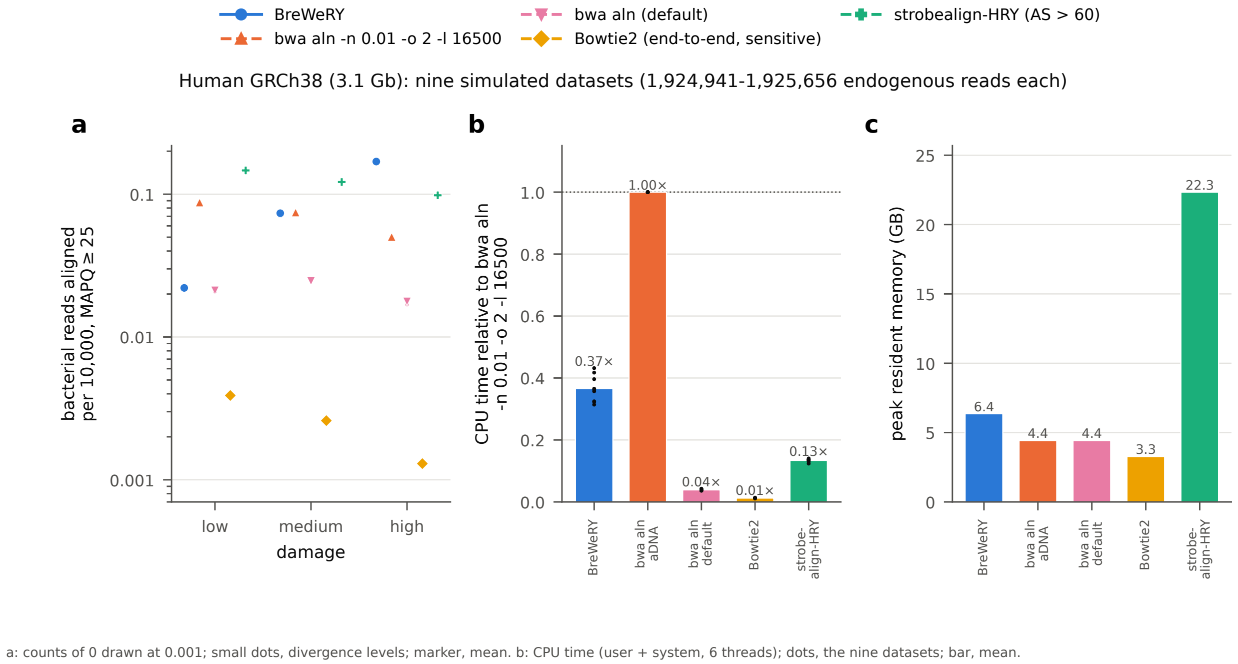

**Figure S9:** False positives and computational cost on the same nine datasets. (a) Bacterial reads aligned with a mapping quality of at least 25 per 10,000 bacterial reads, for each damage level (small dots: the three divergence levels; marker: their mean; log scale; counts of 0 would be drawn at 0.001, below one read in 7.7 million). (b) CPU time of the alignment (user and system, six threads) relative to `bwa aln -n 0.01 -o 2 -l 16500` on the same dataset (dots: the nine datasets; bars: their mean; linear scale). (c) Peak resident memory.

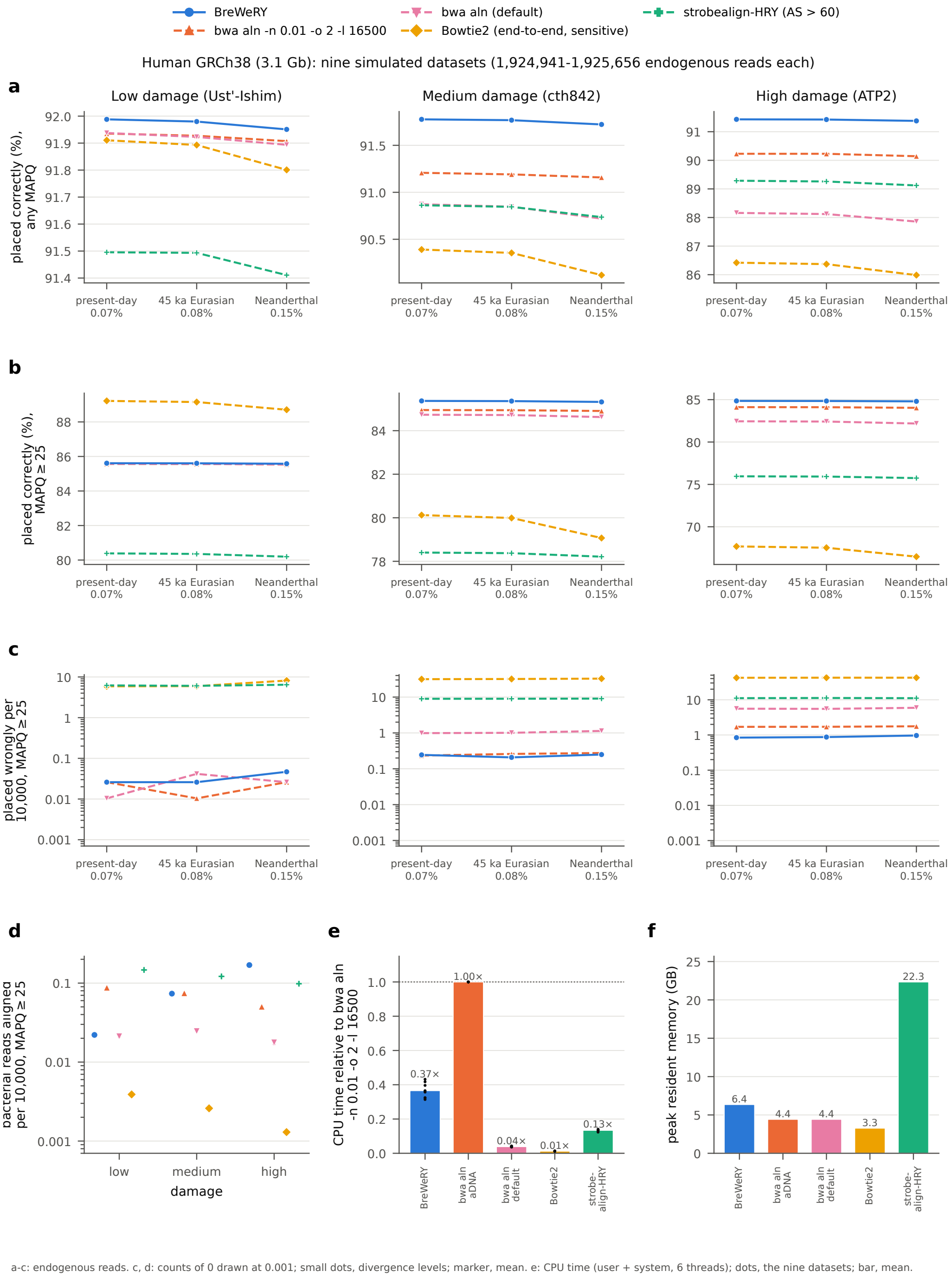

**Figure S10:** As Supplementary Figures S6 and S9 (nine GRCh38 datasets), with the endogenous reads placed correctly given as percentages of the endogenous merged reads.

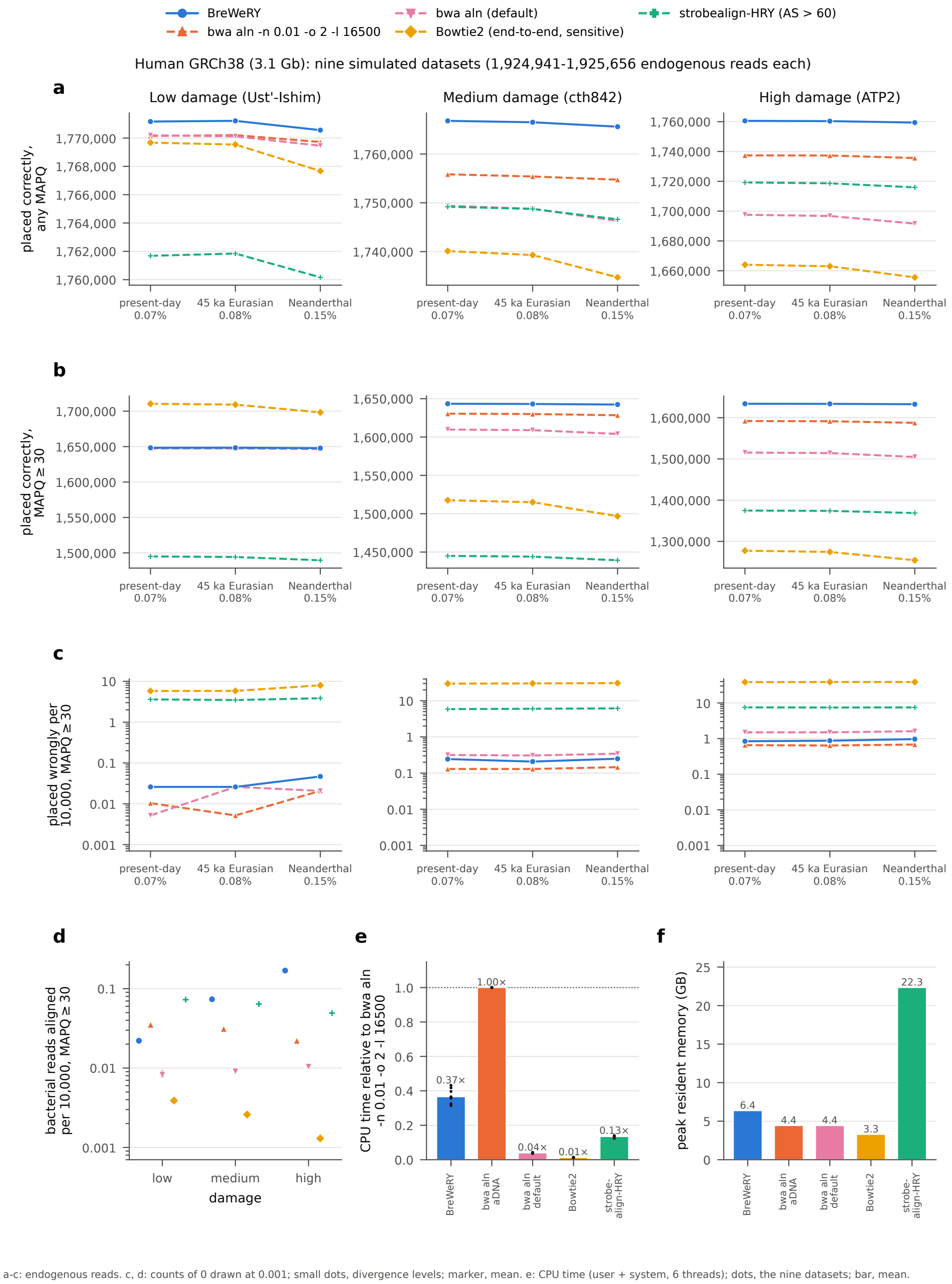

**Figure S11:** As Supplementary Figures S6 and S9 (nine GRCh38 datasets), with a mapping quality threshold of 30.

#### S4.4 Single-thread comparison

The runs of the main text used six threads, so that their CPU times also depend on how each aligner shares its work between threads. To compare the algorithms and data structures alone, the aligners of the main text and BreWeRY with the fixed damage model were also run with a single thread (`T=1`) on the first 500,000 merged reads of each of the three GRCh38 datasets with medium divergence (low, medium and high damage). Since the molecules of a dataset were shuffled before sequencing, these reads are a random subset of the dataset. The command lines were those of Supplementary Section S3.3, except that strobealign-HRY, run before its main runs were redone with `-k 17 -s 15`, used its release settings (Supplementary Section S4.6). The cost of the in-memory index of strobealign was measured once on one thread, by aligning a single read, and subtracted from its CPU time, as for the main runs. The indexes of bwa and Bowtie2 were read from the local disk. The runs were made one at a time, after every run of the main study had finished (`27_single_thread.sh`), and evaluated against the truth of the full datasets (`28_single_thread.py`). With a single thread, BreWeRY required 0.39 times the CPU time of `bwa aln -n 0.01 -o 2 -l 16500` over the three datasets (0.35, 0.38 and 0.42 times with low, medium and high damage), against 0.32, 0.36 and 0.40 times on the same full datasets with six threads. With the fixed damage model, it required 0.44 times. `bwa aln` with default parameters, Bowtie2 and strobealign-HRY required 0.04, 0.02 and 0.06 times. The fractions of endogenous reads placed correctly with a mapping quality of at least 25 were 85.3% for BreWeRY and 84.9% for `bwa aln`, as on the full datasets (85.3% and 84.9%), and 0.1 and 0.1 bacterial reads per 10,000 were aligned (see Supplementary Table S10).

**Table S10:** One thread: 500,000 merged reads of each medium-divergence GRCh38 dataset aligned with a single thread. CPU time (user and system) of the alignment, relative to `bwa aln -n 0.01 -o 2 -l 16500` on the same reads; peak resident memory; endogenous reads placed correctly and bacterial reads aligned, both with a mapping quality of at least 25. strobealign-HRY was run with its release settings (Supplementary Section S4.6).

| Damage | Aligner | CPU (s) | Relative | Memory (GB) | Correct | Bacterial |
|---|---|---:|---:|---:|---:|---:|
| low | BreWeRY | 665 | 0.35 | 5.0 | 85,663 | 1 |
| low | BreWeRY, fixed $\delta$ | 818 | 0.43 | 5.1 | 84,493 | 32 |
| low | `bwa aln` (aDNA) | 1,917 | 1.00 | 4.4 | 85,633 | 5 |
| low | `bwa aln` (default) | 74 | 0.04 | 4.4 | 85,633 | 1 |
| low | Bowtie2 | 37 | 0.02 | 3.2 | 89,254 | 0 |
| low | strobealign-HRY (AS>60) | 90 | 0.05 | 13.7 | 80,452 | 9 |
| mid | BreWeRY | 769 | 0.38 | 5.1 | 85,432 | 3 |
| mid | BreWeRY, fixed $\delta$ | 900 | 0.45 | 5.1 | 84,352 | 28 |
| mid | `bwa aln` (aDNA) | 2,005 | 1.00 | 4.4 | 84,962 | 4 |
| mid | `bwa aln` (default) | 84 | 0.04 | 4.4 | 84,742 | 1 |
| mid | Bowtie2 | 32 | 0.02 | 3.2 | 80,080 | 1 |
| mid | strobealign-HRY (AS>60) | 125 | 0.06 | 13.7 | 78,470 | 8 |
| high | BreWeRY | 928 | 0.42 | 5.1 | 84,933 | 6 |
| high | BreWeRY, fixed $\delta$ | 960 | 0.44 | 5.0 | 84,182 | 28 |
| high | `bwa aln` (aDNA) | 2,206 | 1.00 | 4.4 | 84,162 | 1 |
| high | `bwa aln` (default) | 97 | 0.04 | 4.4 | 82,371 | 1 |
| high | Bowtie2 | 31 | 0.01 | 3.2 | 67,542 | 0 |
| high | strobealign-HRY (AS>60) | 123 | 0.06 | 13.7 | 76,147 | 6 |

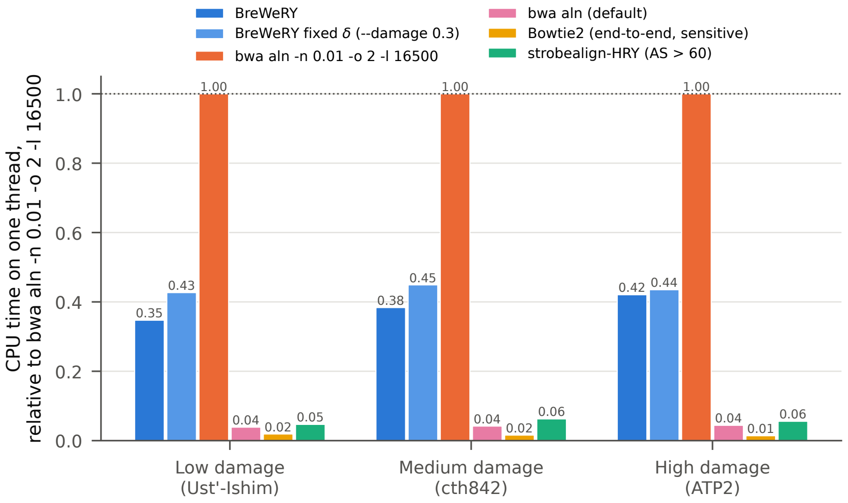

**Figure S12:** CPU time of the alignment of 500,000 merged reads of each GRCh38 dataset with medium divergence on a single thread, relative to `bwa aln -n 0.01 -o 2 -l 16500` on the same reads (linear scale).

#### S4.5 Other settings on GRCh38

Other settings of BreWeRY were run on GRCh38 (see Supplementary Figure S13). With the fixed damage model (`-damage 0.3`), BreWeRY placed 84.3% of the endogenous reads correctly with a mapping quality of at least 25 and 83 wrongly (against 670 with the default settings), aligned 6,085 bacterial reads (0.9 per 10,000) and required 0.45 times the CPU time of `bwa aln` with aDNA parameters. BreWeRY with the larger budget of differences of `bwa aln` (`-adna`, `-n 0.01`) was run on yeast and on the teeth only (see Supplementary Section S4.9).

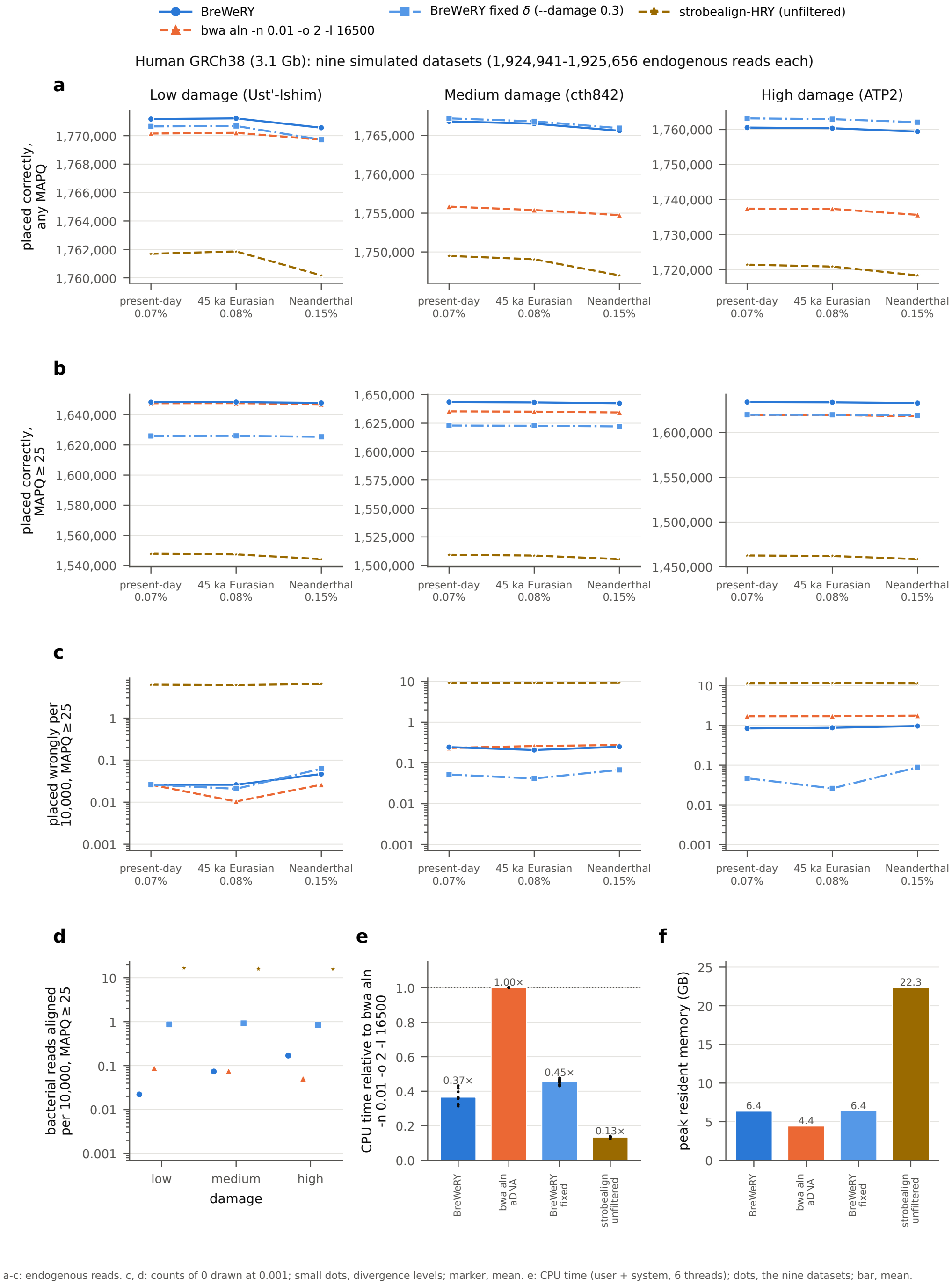

**Figure S13:** As Supplementary Figures S6 and S9 (nine GRCh38 datasets) for the supplementary settings run on GRCh38: BreWeRY with the fixed damage model (`-damage 0.3`) and strobealign-HRY without the filter on the alignment score. BreWeRY with its default settings and `bwa aln -n 0.01 -o 2 -l 16500` are shown for reference. The CPU times are relative to `bwa aln -n 0.01 -o 2 -l 16500`.

#### S4.6 Parameters of strobealign-HRY

strobealign-HRY was first run with its release settings, which choose the seed parameters from the read length ($k = 18$ and $s = 14$ for these reads), and then with the parameters that its authors recommend for aDNA, `-k 17 -s 15` (Supplementary Section S3.3). The latter are the ones reported in the rest of this study, except on the giant sequoia and in the single-thread runs. With the filter on the alignment score, on the nine GRCh38 datasets, `-k 17 -s 15` placed 90.50% of the endogenous reads correctly whatever their mapping quality, against 90.29% with the release settings, and 88.99% against 88.79% with a mapping quality of at least 1, but 78.17% against 78.28% with a mapping quality of at least 25 (Supplementary Table S11). At that threshold, it placed slightly more reads wrongly (15,246 against 14,934) and aligned fewer bacterial reads (847 against 894). It required 0.13 times the CPU time of `bwa aln` with aDNA parameters instead of 0.05 times, and 22.3 GB of memory instead of 13.8 GB. The differences went the same way on T2T-CHM13. On yeast, `-k 17 -s 15` placed more reads correctly at every threshold (92.60% against 92.05% with a mapping quality of at least 25). With either setting, strobealign-HRY placed fewer reads correctly with a mapping quality of at least 25 on GRCh38 than BreWeRY and `bwa aln` with aDNA parameters (85.3% and 84.9%), in less CPU time.

The mapping qualities of strobealign may be on a different scale from those of `bwa aln` and BreWeRY, so that a threshold of 25 may be stricter for it (I. Tolstoganov, personal communication). With a threshold of 1, strobealign-HRY placed 89.0% of the endogenous reads correctly on GRCh38, against 89.1% for `bwa aln` with aDNA parameters and 89.7% for BreWeRY, but placed 437,759 reads wrongly, against 60,407 and 58,564, and aligned 3,522 bacterial reads, against 601 and 840. The curves of correct against false alignments for every threshold compare the aligners independently of the scale of their mapping qualities (Supplementary Figure S8). On GRCh38, at every threshold of strobealign-HRY from 1 to 60, `bwa aln` with aDNA parameters placed at least as many reads correctly with no more false alignments (endogenous reads placed wrongly and bacterial reads) at one of its thresholds, and the mapping qualities of strobealign-HRY claimed fewer errors than were observed in every range (Supplementary Section S4.13), so that a lower threshold does not change the comparison.

**Table S11:** strobealign-HRY, filtered on an alignment score above 60, with its release settings and with `-k 17 -s 15`, over the nine datasets of each genome (`38_strobe_ks_compare.py`). Correct: endogenous reads placed correctly (% of the endogenous merged reads) with a mapping quality (MAPQ) of at least 0, 1 and 25. Wrong: endogenous reads placed wrongly, and bact.: bacterial reads aligned, with a MAPQ of at least 25. CPU: CPU time relative to `bwa aln -n 0.01 -o 2 -l 16500` on the same datasets and computer, excluding the in-memory indexing. Memory: peak resident memory (GB).

| | | Correct | | | Wrong | Bact. | | |
|---|---|---|---|---|---|---|---|---|
| Genome | Settings | MAPQ $\geq 0$ | $\geq 1$ | $\geq 25$ | $\geq 25$ | $\geq 25$ | CPU | Memory |
| GRCh38 | release | 90.29% | 88.79% | 78.28% | 14,934 | 894 | 0.05 | 13.8 |
| | `-k 17 -s 15` | 90.50% | 88.99% | 78.17% | 15,246 | 847 | 0.13 | 22.3 |
| T2T-CHM13 | release | 85.88% | 84.22% | 73.94% | 35,088 | 878 | 0.03 | 13.9 |
| | `-k 17 -s 15` | 86.08% | 84.40% | 73.84% | 36,426 | 844 | 0.08 | 21.3 |
| Yeast | release | 95.04% | 93.82% | 92.05% | 1,030 | 47 | 0.09 | 0.2 |
| | `-k 17 -s 15` | 95.56% | 94.32% | 92.60% | 1,080 | 47 | 0.21 | 0.1 |

#### S4.7 Damage model estimated from the reads

With the default settings, the rate at the end of the molecule estimated from the reads was between 0.0108 and 0.3937 on the nine GRCh38 datasets, and the estimates of every dataset are compared with the simulated damage in Supplementary Table S12. The model underestimated the terminal rate of the high damage profile, and slightly that of the medium one, since a single exponential decay to a floor cannot follow them: the rate of the high profile drops fast and then decays slowly, and, as simulated by gargammel, each type of damage stops at the middle of the molecule. Fitted directly to the simulated rates, without any alignment, the model gives a terminal rate of 0.21 for the high profile and 0.38 for the medium one, against true rates of 0.31 and 0.41. On GRCh38, its mean over the C and G sites was nevertheless within 0.002 of the true mean. At high divergence, transitions caused by divergence are counted as damage events, which raised the floor on yeast (0.0162 against a true interior rate of 0.0013 with low damage).

**Table S12:** Damage model estimated from the reads by BreWeRY with its default settings (`brewery` runs; `-damage`, `-damage-decay` and `-damage-floor` of the positional model $\delta(x) = f + (e - f)(1 - \lambda)^x$, read from its log) and true damage of the endogenous molecules of each dataset (simulation truth, in molecule orientation): rate at the terminal base (C→T at the 5' base and G→A at the 3' base, divided by the C and G sites there), interior rate (damage events at 10 or more bases from both ends divided by the C and G sites there) and mean rate (damage events divided by C and G sites, all positions). Model mean: the mean of the estimated $\delta(x)$ over the same C and G sites (C at its distance from the 5' end, G from the 3' end). Last column: the constant rate estimated by `-damage auto-const`. *: the estimate did not converge (or fell back to the provisional model).

| | | | Terminal | | Interior | | | Mean | | Const. |
|---|---|---|---|---|---|---|---|---|---|---|
| Genome | Div. | Damage | true | $\hat{e}$ | true | $\hat{f}$ | $\hat{\lambda}$ | true | model | $\hat{\delta}$ |
| GRCh38 | low | low | 0.0111 | 0.0108 | 0.0013 | 0.0023 | 0.9500 | 0.0020 | 0.0025 | |
| GRCh38 | low | mid | 0.4105 | 0.3930 | 0.0066 | 0.0055 | 0.4100 | 0.0223 | 0.0224 | |
| GRCh38 | low | high | 0.3131 | 0.2295 | 0.0258 | 0.0007 | 0.0950 | 0.0424 | 0.0433 | |
| GRCh38 | mid | low | 0.0111 | 0.0108 | 0.0013 | 0.0026 | 0.8650 | 0.0020 | 0.0028 | |
| GRCh38 | mid | mid | 0.4105 | 0.3889 | 0.0066 | 0.0056 | 0.4000 | 0.0222 | 0.0227 | |
| GRCh38 | mid | high | 0.3131 | 0.2281 | 0.0258 | 0.0014 | 0.0950 | 0.0424 | 0.0436 | |
| GRCh38 | high | low | 0.0111 | 0.0133 | 0.0013 | 0.0028 | 0.9250 | 0.0020 | 0.0030 | |
| GRCh38 | high | mid | 0.4105 | 0.3937 | 0.0066 | 0.0061 | 0.4100 | 0.0223 | 0.0230 | |
| GRCh38 | high | high | 0.3131 | 0.2285 | 0.0258 | 0.0017 | 0.0950 | 0.0424 | 0.0440 | |
| yeast | low | low | 0.0111 | 0.0109 | 0.0013 | 0.0025 | 0.8450 | 0.0019 | 0.0027 | 0.0027 |
| yeast | low | mid | 0.4108 | 0.3808 | 0.0066 | 0.0063 | 0.3950 | 0.0223 | 0.0232 | 0.0227 |
| yeast | low | high | 0.3133 | 0.2231 | 0.0258 | 0.0013 | 0.0950 | 0.0424 | 0.0426 | 0.0418 |
| yeast | mid | low | 0.0111 | 0.0173 | 0.0013 | 0.0063 | 0.9500 | 0.0019 | 0.0065 | 0.0065 |
| yeast | mid | mid | 0.4107 | 0.4068 | 0.0066 | 0.0100 | 0.4200 | 0.0223 | 0.0269 | 0.0265 |
| yeast | mid | high | 0.3133 | 0.2258 | 0.0258 | 0.0053 | 0.0950 | 0.0424 | 0.0464 | 0.0456 |
| yeast | high | low | 0.0111 | 0.0179 | 0.0013 | 0.0162 | 0.9500 | 0.0020 | 0.0162 | 0.0162 |
| yeast | high | mid | 0.4107 | 0.4117 | 0.0066 | 0.0189 | 0.4200 | 0.0223 | 0.0356 | 0.0359 |
| yeast | high | high | 0.3132 | 0.2331 | 0.0258 | 0.0142 | 0.0950 | 0.0424 | 0.0550 | 0.0550 |
| giant sequoia | low | low | 0.0109 | 0.0153 | 0.0013 | 0.0023 | 0.6150 | 0.0019 | 0.0027 | |
| giant sequoia | low | mid | 0.4099 | 0.3827 | 0.0067 | 0.0059 | 0.3950 | 0.0223 | 0.0229 | |
| giant sequoia | low | high | 0.3126 | 0.2183 | 0.0258 | 0.0017 | 0.0900 | 0.0424 | 0.0442 | |
| giant sequoia | mid | low | 0.0109 | 0.0180 | 0.0013 | 0.0025 | 0.8850 | 0.0019 | 0.0028 | |
| giant sequoia | mid | mid | 0.4099 | 0.3847 | 0.0067 | 0.0062 | 0.4000 | 0.0223 | 0.0231 | |
| giant sequoia | mid | high | 0.3126 | 0.2042 | 0.0258 | 0.0009 | 0.0850 | 0.0424 | 0.0430 | |
| giant sequoia | high | low | 0.0109 | 0.0180 | 0.0013 | 0.0053 | 0.8400 | 0.0019 | 0.0056 | |
| giant sequoia | high | mid | 0.4100 | 0.3913 | 0.0067 | 0.0091 | 0.4100 | 0.0223 | 0.0257 | |
| giant sequoia | high | high | 0.3127 | 0.2033 | 0.0258 | 0.0043 | 0.0850 | 0.0424 | 0.0455 | |
| T2T-CHM13 | low | low | 0.0111 | 0.0141 | 0.0013 | 0.0023 | 0.8400 | 0.0020 | 0.0026 | |
| T2T-CHM13 | low | mid | 0.4100 | 0.3958 | 0.0067 | 0.0058 | 0.4100 | 0.0222 | 0.0228 | |
| T2T-CHM13 | low | high | 0.3131 | 0.2167 | 0.0258 | 0.0010 | 0.0900 | 0.0423 | 0.0433 | |
| T2T-CHM13 | mid | low | 0.0111 | 0.0141 | 0.0013 | 0.0025 | 0.8850 | 0.0020 | 0.0027 | |
| T2T-CHM13 | mid | mid | 0.4101 | 0.3954 | 0.0067 | 0.0058 | 0.4100 | 0.0222 | 0.0227 | |
| T2T-CHM13 | mid | high | 0.3131 | 0.2163 | 0.0258 | 0.0010 | 0.0900 | 0.0423 | 0.0432 | |
| T2T-CHM13 | high | low | 0.0111 | 0.0151 | 0.0013 | 0.0031 | 0.8850 | 0.0020 | 0.0033 | |
| T2T-CHM13 | high | mid | 0.4101 | 0.3971 | 0.0067 | 0.0061 | 0.4100 | 0.0222 | 0.0231 | |
| T2T-CHM13 | high | high | 0.3131 | 0.2253 | 0.0258 | 0.0021 | 0.0950 | 0.0423 | 0.0437 | |

##### S4.8 Fidelity of the damage pattern

Since the damage pattern of the aligned reads is used to authenticate aDNA, an aligner should not change it. An aligner that loses the reads with many damage events underestimates the damage at the ends of the reads, while one that aligns reads by explaining other differences as damage overestimates it. The C to T and G to A frequencies of the reads aligned by each aligner (primary alignments with a mapping quality of at least 25 and bases with a quality of at least 30, bacterial reads included) were measured with bam2prof and compared with those of the profile used to simulate them (Supplementary Figure S14; the profiles themselves are shown in Supplementary Figure S15). On the nine GRCh38 datasets, with the high damage profile, the root mean square error was 0.14 percentage points for BreWeRY, 0.28 for `bwa aln` with aDNA parameters, 4.71 for Bowtie2 and 1.70 for strobealign-HRY. With the medium damage profile, the errors of BreWeRY and `bwa aln` with aDNA parameters were 0.06 and 0.13, and with the low damage profile 0.08 and 0.08. For Bowtie2, the C to T frequency measured at the first base differed from the simulated one by 10.9 percentage points, which is consistent with the loss of the most damaged reads.

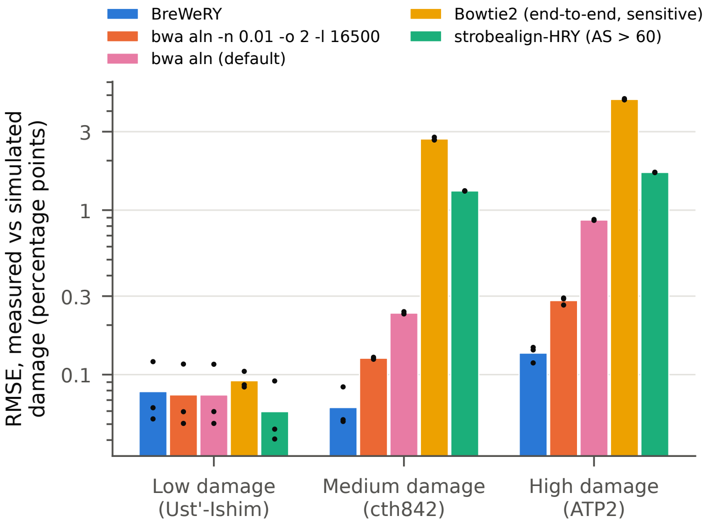

**Figure S14:** Fidelity of the damage pattern measured on the aligned reads, for the nine GRCh38 datasets. For each aligner and damage profile, root mean square error, in percentage points, between the C to T frequencies at the first 20 positions of the 5’ end and the substitution simulated at the last 20 positions of the 3’ end, measured with bam2prof on the primary alignments with a mapping quality of at least 25 and bases with a quality of at least 30, and the frequencies of the gargammel profile the reads were simulated with. Bars: mean of the three divergence levels (dots). The measured and simulated profiles are shown in Supplementary Figure S15.

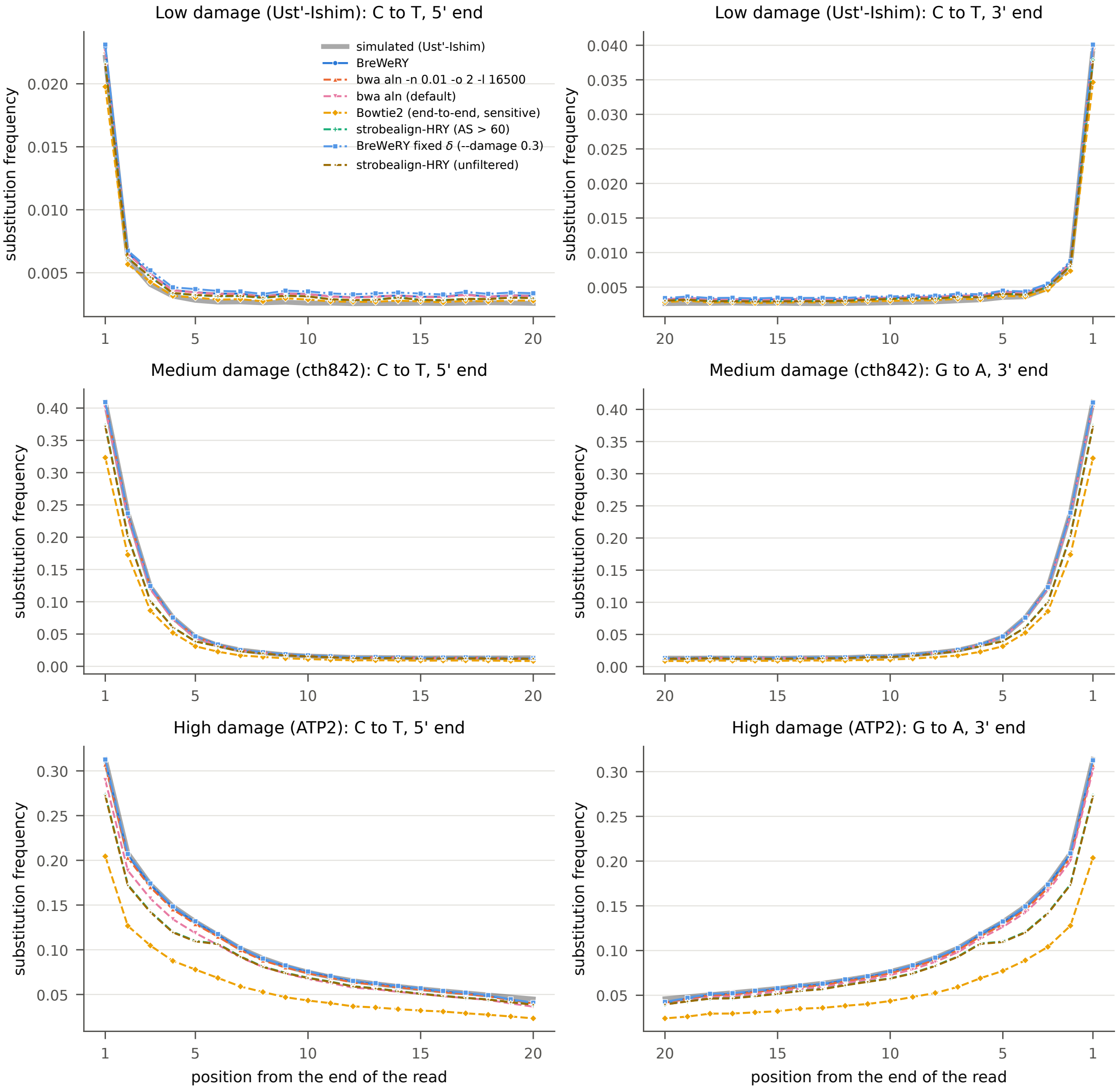

**Figure S15:** Damage pattern measured with bam2prof on the reads aligned by each aligner (primary alignments with a mapping quality of at least 25, bases with a quality of at least 30), for the GRCh38 datasets with medium divergence, and the profile the reads were simulated with (thick gray line). Rows: low, medium and high damage. Left: C to T by position from the 5’ end. Right: the substitution simulated at the 3’ end (G to A, or C to T for the profile of Ust’-Ishim) by position from the 3’ end. The root mean square error between the two is shown in Supplementary Figure S14 and in Figure 1g of the main text.

#### S4.9 Yeast

The yeast genome tests a level of divergence that the human datasets do not reach, since its most divergent level is ten times that of a Neanderthal (see Supplementary Figure S16). At the highest levels of divergence and damage, BreWeRY placed 92.8% of the endogenous reads correctly with a mapping quality of at least 25, against 91.6% for `bwa aln` with aDNA parameters, 84.2% with default parameters, 52.6% for Bowtie2 in end-to-end mode and 91.5% for strobealign-HRY. Bowtie2 in local mode, with the presets used by nf-core/eager (`-sensitive-local`, Fellows Yates et al., 2021) and by Tolstoganov and Sahlin (2026) (`-very-sensitive-local`), placed 84.1% and 84.9%. Since transitions are most of the simulated substitutions (a ratio of transitions to transversions of 2.75), most of the divergence does not consume the budget of the search on the RY alphabet.

Over the nine yeast datasets, BreWeRY with its default settings placed 16,216,887 endogenous reads correctly with a mapping quality of at least 25, against 16,204,077 for `bwa aln -n 0.01 -o 2 -l 16500`, and required 0.42 times its CPU time (between 0.32 and 0.55 times depending on the dataset). The results are, however, more mixed than on GRCh38. The gain came mostly from the datasets with high damage (32,024 more reads placed correctly, against -4,572 with medium damage). On the three datasets with low damage, BreWeRY placed fewer reads correctly than `bwa aln`, and the difference was largest at the highest divergence (1,793,683 against 1,807,077). Most of the reads placed by `bwa aln` but not by BreWeRY on that dataset had all their differences within the budget of `bwa aln` (Supplementary Table S15). BreWeRY also placed more reads wrongly (365 against 244, or 0.21 against 0.14 per 10,000), most of them at the highest divergence (139 against 115 with high damage), and aligned more bacterial reads (28 against 17). Finally, the damage pattern measured on its alignments was further from the simulated one than that of `bwa aln` with the high damage profile (root mean square error of 0.50 against 0.37 percentage points).

With the budget of differences of `bwa aln` (`-adna`), BreWeRY placed 16,260,284 reads correctly and 170 wrongly, aligned 53 bacterial reads and required 0.89 times the CPU time of `bwa aln`. On the dataset with high divergence and low damage, it placed 1,803,364 reads correctly, and with the larger budget of transversions and indels of `-sensitive`, 1,805,760, against 1,807,077 for `bwa aln`. This suggests that the reads lost with the default settings at high divergence exceed the smaller default budget of differences (`-n 0.02`) rather than being rejected by the damage model. Over the nine datasets, `-sensitive` placed 16,270,224 reads correctly and 192 wrongly and aligned 57 bacterial reads, but required 4.96 times the CPU time of `bwa aln`. These two settings and the other settings of BreWeRY on yeast, a constant damage model and a constant rate estimated from the reads, are shown in Supplementary Figure S17.

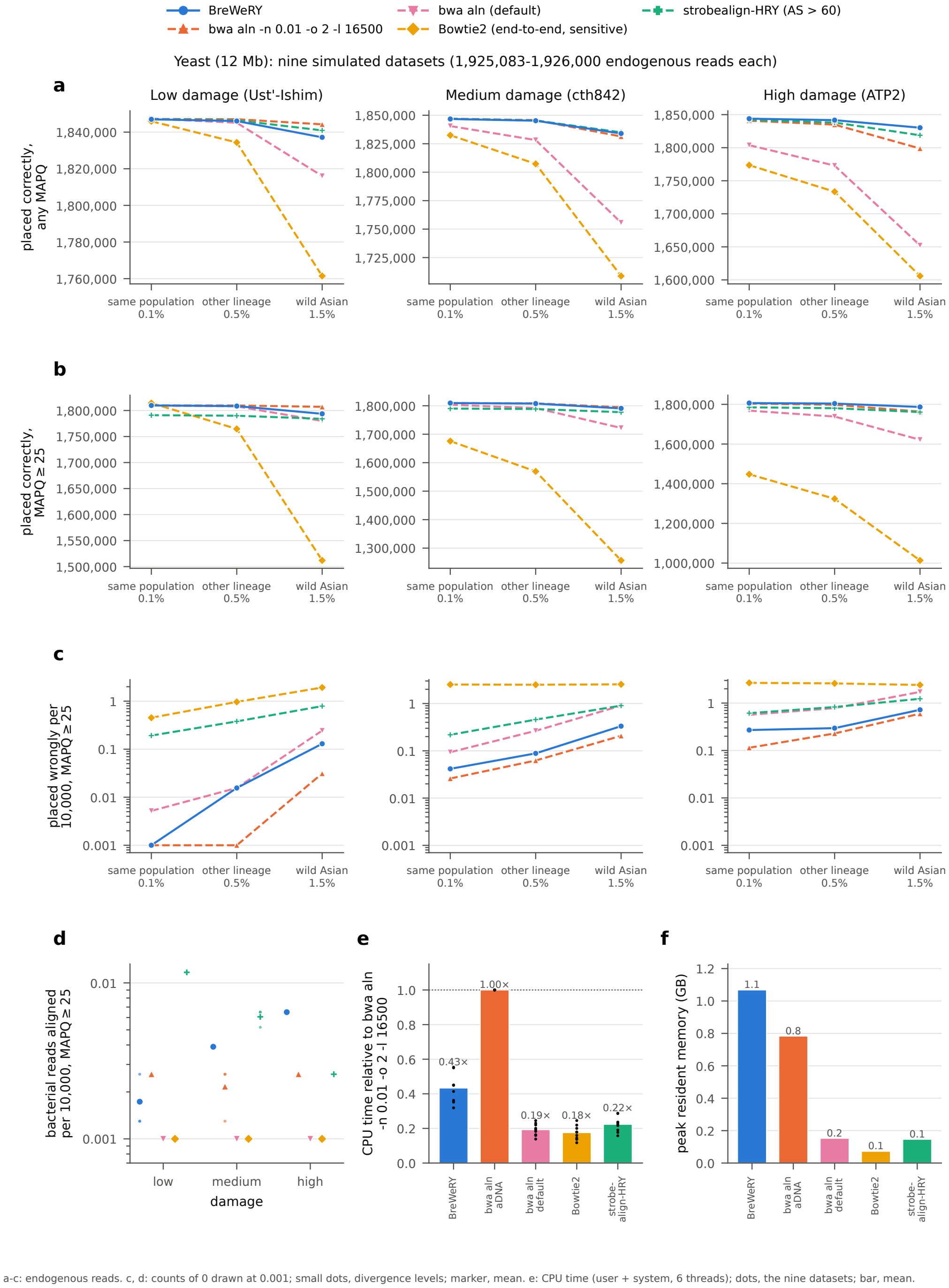

**Figure S16:** As Supplementary Figures S6 and S9 for the nine yeast datasets, whose divergence levels are up to ten times higher than those of the GRCh38 datasets.

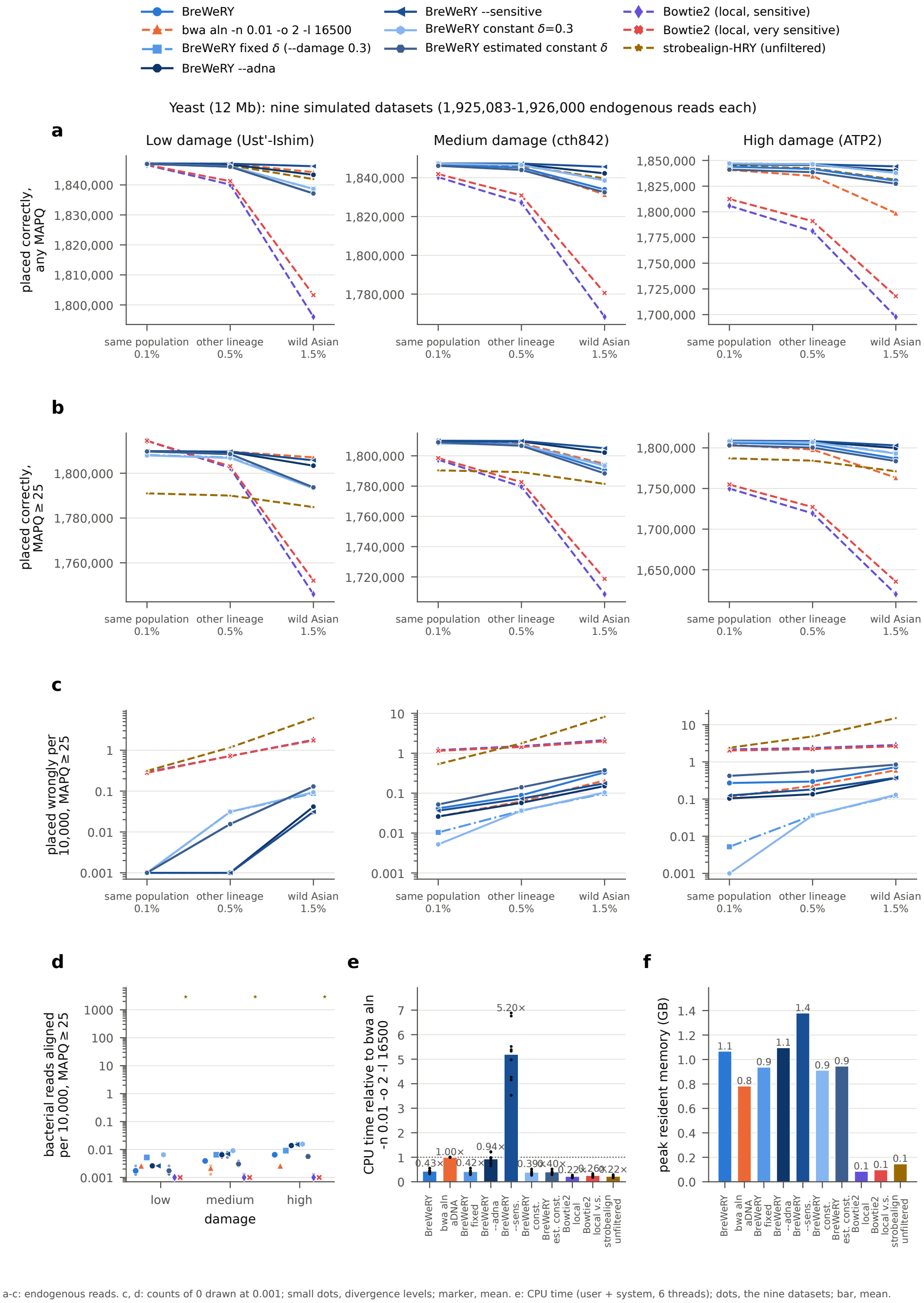

**Figure S17:** As Supplementary Figure S13 for the nine yeast datasets: BreWeRY with the fixed damage model (`-damage 0.3`), with the budget of differences of `bwa aln` (`-adna`), with a larger budget of transversions and indels (`-sensitive`), with a constant damage rate of 0.3 (`-damage-decay 0`) and with a constant rate estimated from the reads (`-damage auto-const`); Bowtie2 in local mode with the `-sensitive-local` and `-very-sensitive-local` presets; and strobealign-HRY without the filter on the alignment score. The CPU times are relative to `bwa aln -n 0.01 -o 2 -l 16500`.

#### S4.10 Giant sequoia

The nine datasets simulated from the giant sequoia genome (SEGI 2.0, 8.13 Gb, Supplementary Table S4) were aligned on a desktop computer with 16 threads per run (Supplementary Section S3.4), so that their CPU times can only be compared within this genome. Since 79% of this genome is repetitive (Scott et al., 2020), every aligner placed a smaller fraction of the reads correctly with a mapping quality of at least 25 than on GRCh38. Over the nine datasets, BreWeRY with its default settings placed 10,866,556 endogenous reads correctly with a mapping quality of at least 25 (62.7%), against 10,756,107 (62.1%) for `bwa aln -n 0.01 -o 2 -l 16500`, and required 0.14 times its CPU time (between 0.13 and 0.16 times depending on the dataset) and 0.12 times its wallclock time (Supplementary Figure S18). As on GRCh38, the gain grew with damage, from 7,838 more reads placed correctly over the three datasets with low damage to 48,942 with medium damage and 53,669 with high damage. BreWeRY placed fewer reads wrongly (1,959 against 2,306, or 1.13 against 1.33 per 10,000) except with low damage (67 against 34), and it aligned fewer bacterial reads at every damage level (678 against 1,147 in total). The damage pattern measured on its alignments differed from the simulated one by 0.17 percentage points with high damage, against 0.48 for `bwa aln`. The rate at the end of the molecule estimated by BreWeRY was between 0.0153 and 0.3913 (Supplementary Table S12). Its peak memory was 14.3 GB, against 11.5 GB for `bwa aln`.

Bowtie2 in end-to-end mode placed 10,802,101 reads correctly (62.3%), and the most of all aligners with low damage (73.6%), but placed 103,096 reads wrongly (59.50 per 10,000). strobealign-HRY, run with its release settings on this genome since its index with `-k 17 -s 15` did not fit in the 60 GB of the desktop computer (Supplementary Section S3.3), placed 42.6% of the reads correctly with a mapping quality of at least 25, with or without the filter on the alignment score. With the fixed damage model, BreWeRY placed fewer reads correctly than with the estimated model (60.0%) and fewer wrongly (308), and aligned more bacterial reads (1,921; Supplementary Figure S19).

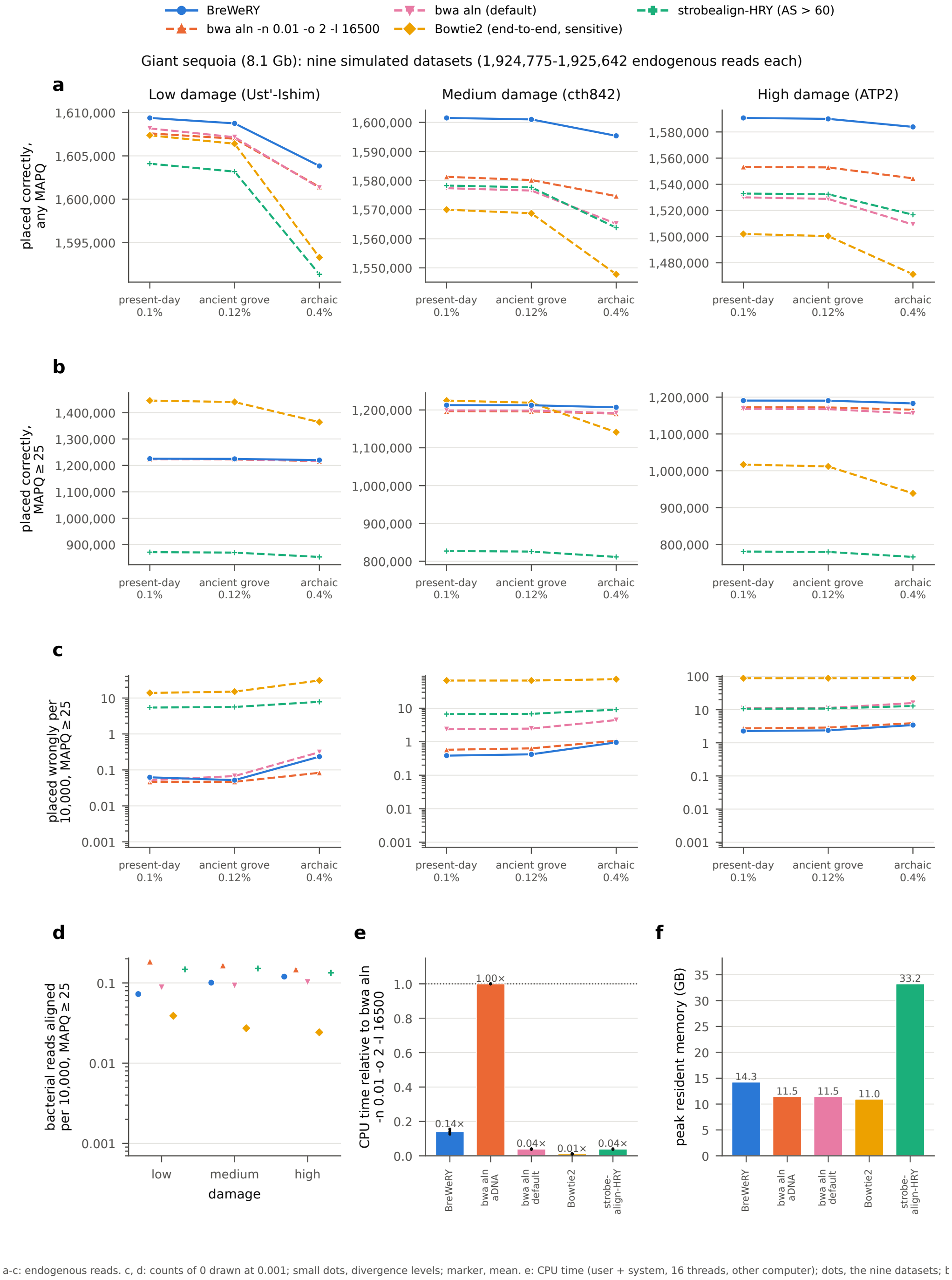

**Figure S18:** As Supplementary Figures S6 and S9 for the nine giant sequoia datasets, aligned on a desktop computer with 16 threads per run. The CPU times are relative to `bwa aln -n 0.01 -o 2 -l 16500` on the same computer. strobealign-HRY was run with its release settings on this genome (Supplementary Section S3.3).

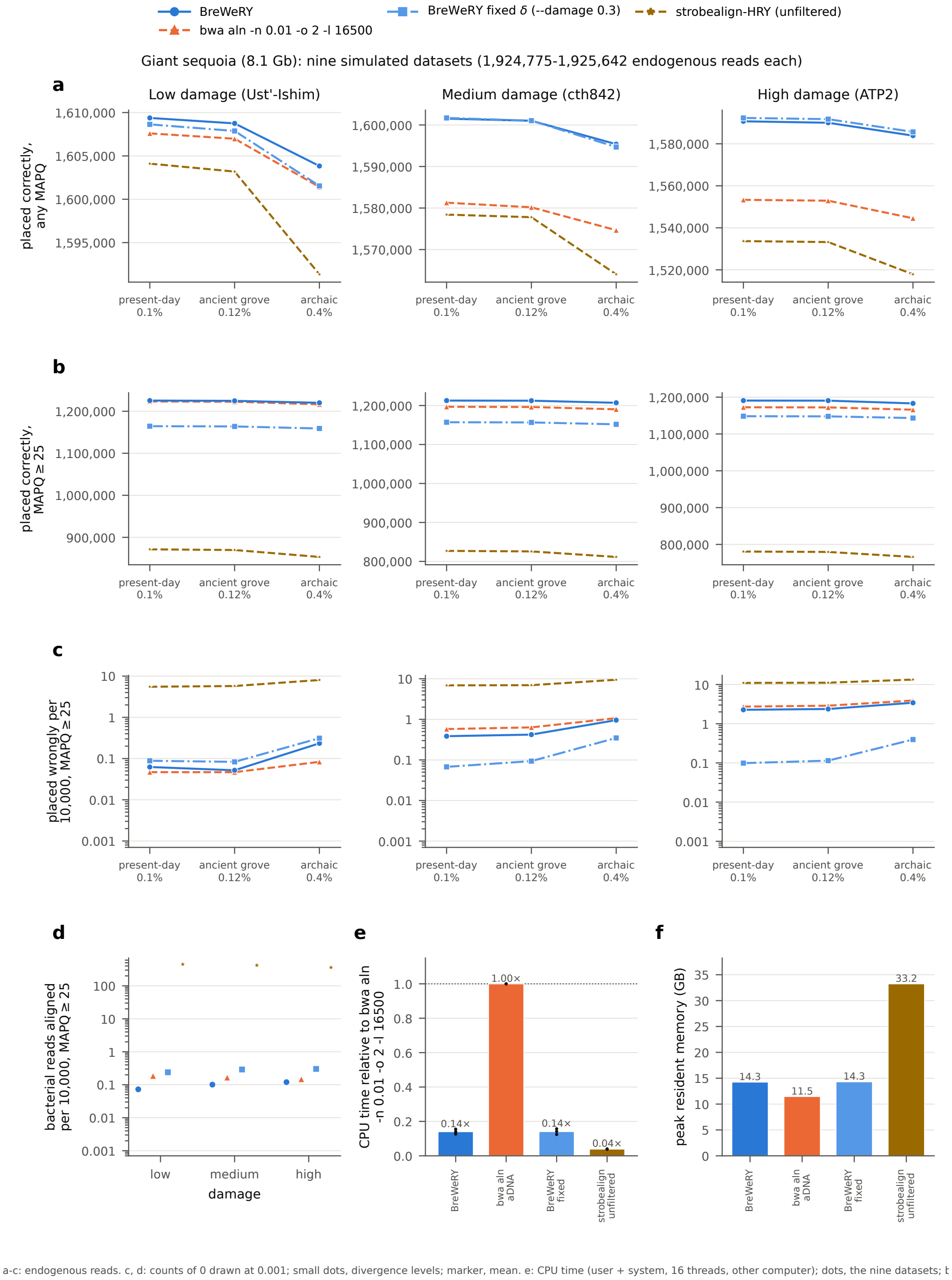

**Figure S19:** As Supplementary Figure S13 for the nine giant sequoia datasets: BreWeRY with the fixed damage model (`-damage 0.3`) and strobealign-HRY without the filter on the alignment score, with BreWeRY with its default settings and `bwa aln -n 0.01 -o 2 -l 16500` for reference.

#### S4.11 T2T-CHM13

The nine datasets simulated from T2T-CHM13, with the divergence levels and damage profiles of GRCh38 (Supplementary Section S3.1), were aligned on the desktop computer that aligned the giant sequoia, with 16 threads per run, so that their CPU times can only be compared within this genome. Every aligner placed a smaller fraction of the reads correctly than on GRCh38 (BreWeRY 80.6% against 85.3% with a mapping quality of at least 25), since this assembly adds repetitive sequence on which short reads cannot be placed uniquely.

With a mapping quality of at least 25, BreWeRY placed 13,962,246 endogenous reads correctly (80.6%), against 13,896,725 (80.2%) for `bwa aln -n 0.01 -o 2 -l 16500`, a gain of 65,521 reads that grew with damage (1,767, 22,591 and 41,163 with low, medium and high damage; Supplementary Figure S20). It placed 715 reads wrongly against 1,141 (0.41 against 0.66 per 10,000): fewer with high damage (547 against 953) and medium damage (146 against 173), and more with low damage (22 against 15). It aligned 589 bacterial reads against 563: fewer with low damage (69 against 250) and medium damage (135 against 183), and more with high damage (385 against 130). As on GRCh38, a threshold of 30 removes the reads to which `bwa aln` gives a mapping quality of 25: BreWeRY then still placed more reads correctly (80.6% against 79.6%), but more wrongly (715 against 462) and aligned more bacterial reads (589 against 243).

The damage pattern measured on the alignments of BreWeRY was closer to the simulated one than with `bwa aln` with high and medium damage (a root mean square error of 0.14 against 0.30 and 0.07 against 0.15 percentage points), and as close with low damage (0.08 for both). BreWeRY required 0.33 times the CPU time of `bwa aln` on that computer (0.29 to 0.37 over the nine datasets) and 0.30 times its wallclock time, with a peak memory of 8.2 GB against 5.7 GB. Bowtie2 and strobealign-HRY placed 74.5% and 73.8% of the reads correctly, and 34.80 and 21.02 per 10,000 wrongly, in 0.01 and 0.08 times the CPU time of `bwa aln`. The comparisons between the aligners went the same way as on GRCh38, although Bowtie2 and strobealign-HRY placed more reads wrongly than on GRCh38 (27.04 and 8.80 per 10,000 on GRCh38).

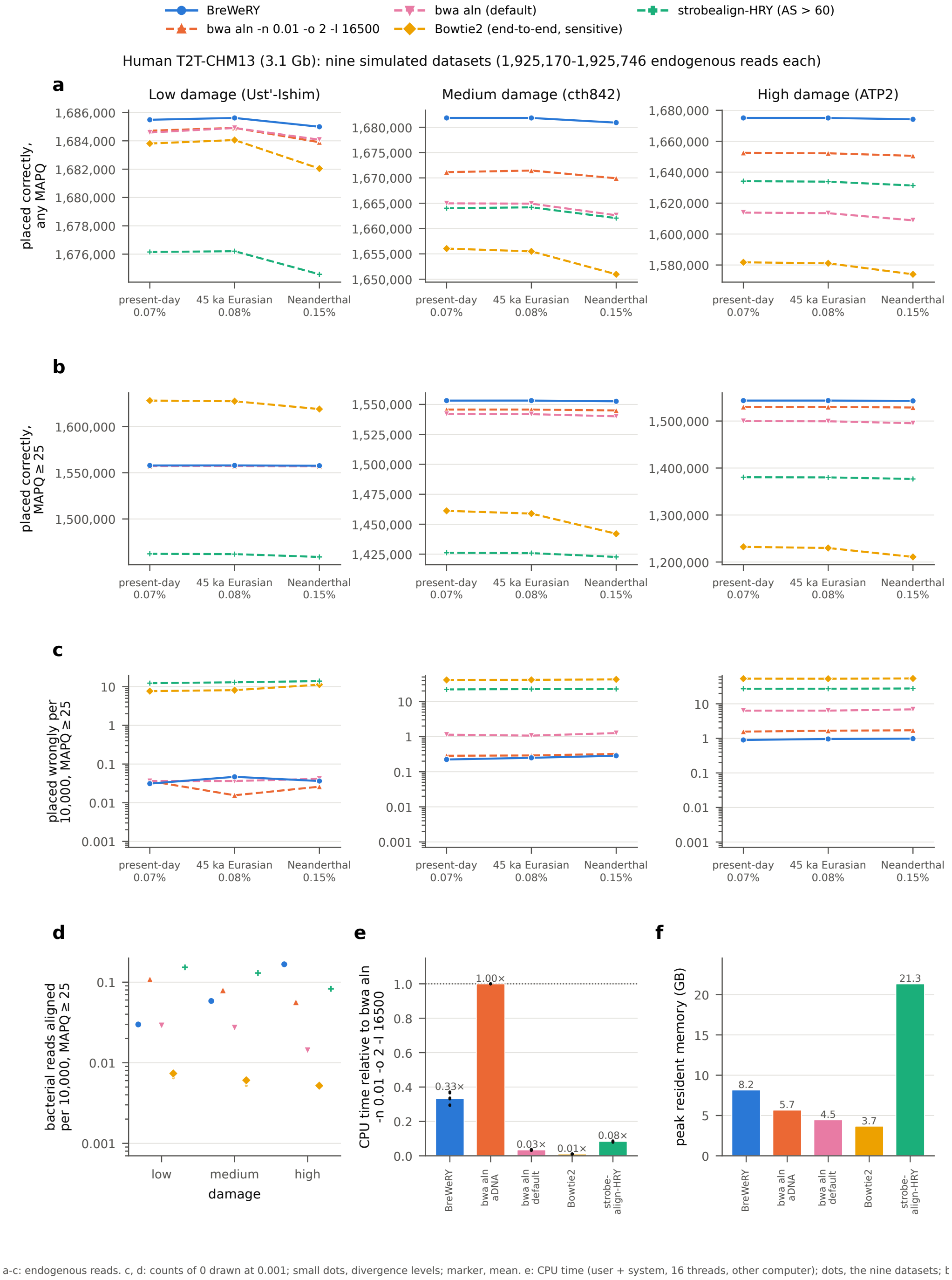

**Figure S20:** As Supplementary Figures S6 and S9 for the nine T2T-CHM13 datasets, aligned on the desktop computer with 16 threads per run. The CPU times are relative to `bwa aln -n 0.01 -o 2 -l 16500` on the same computer.

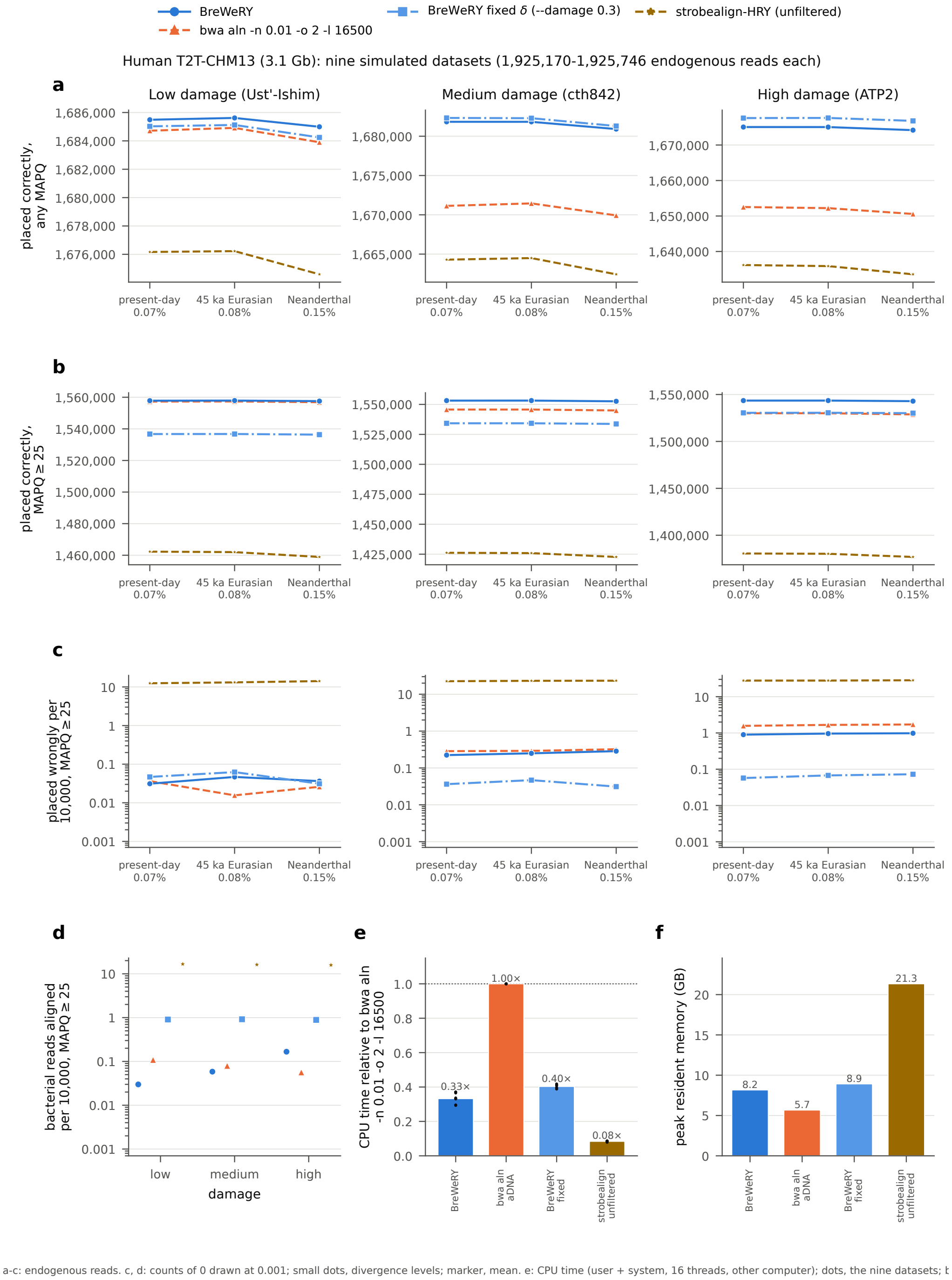

**Figure S21:** As Supplementary Figure S13 for the nine T2T-CHM13 datasets: BreWeRY with the fixed damage model (`-damage 0.3`) and strobealign-HRY without the filter on the alignment score, with BreWeRY with its default settings and `bwa aln -n 0.01 -o 2 -l 16500` for reference.

#### S4.12 Teeth

On the three teeth (Supplementary Section S3.2), BreWeRY estimated a damage model with $\delta_{end} = 0.2382$, $\lambda = 0.0600$ and $\delta_{floor} = 0.0269$ on V7T, 0.1166, 0.2700 and 0.0050 on H4T and 0.1409, 0.2750 and 0.0046 on H6T. On V7T, BreWeRY with its default settings mapped 1,186,976 reads with a mapping quality of at least 25, against 1,076,004 for `bwa aln -n 0.01 -o 2 -l 16500` (10.3% more). Part of this difference may be due to spurious alignments (see Supplementary Section S4.14). It required 28,653 s of CPU time against 67,774 s (0.42 times) and 1 h 21 min of wallclock time against 3 h 18 min (`aln` and `samse`), with six threads. On the two less damaged teeth, both aligners mapped about the same number of reads. On H4T, BreWeRY mapped 722,567 reads against 723,848 and required 8,025 s of CPU time against 25,031 s (0.32 times; 23 min against 1 h 13 min of wallclock time). On H6T, it mapped 840,368 reads against 840,482 and required 12,407 s against 20,081 s (0.62 times; 35 min against 59 min). With the fixed damage model, BreWeRY mapped more reads on every tooth (733,617, 870,637 and 1,225,662 for H4T, H6T and V7T), and so did `-adna` (727,798, 861,888 and 1,247,910), which required 0.69, 1.74 and 0.65 times the CPU time of `bwa aln`. Without a truth, these additional reads cannot be classified as correct or spurious. On the simulated GRCh38 datasets, the fixed model aligned 6,085 bacterial reads against 612 for the default settings (Supplementary Figure S13).

The C to T frequency at the first base of the reads mapped by BreWeRY was 0.348 on V7T, against 0.323 for `bwa aln -n 0.01 -o 2 -l 16500` and 0.233 for Bowtie2, and 0.069 in the interior of the reads, against 0.058 and 0.032 (Supplementary Figure S22). On H4T and H6T, it was 0.159 and 0.191 at the first base for BreWeRY, against 0.157 and 0.187 for `bwa aln`. BreWeRY, therefore, measured more damage than `bwa aln` on every tooth, both at the ends and, on V7T, in the interior of the reads. This is expected if it places more of the damaged reads, but could also come from reads placed through C to T substitutions that are not damage, which these data cannot distinguish.

The first 524,288 reads of V7T were also aligned with two threads, one aligner at a time on an otherwise idle machine (results/v7t_subset_timing.tsv). BreWeRY required 3,826 s of CPU time with its default settings and 2,196 s with the fixed damage model, against 8,796 s for `bwa aln -n 0.01 -o 2 -l 16500` and `samse` (0.43 and 0.25 times), and aligned 155,877 and 160,958 reads with a mapping quality of at least 25, against 141,195. With the default settings, 1,307 reads of V7T (0.03%) reached the work budget (Supplementary Section S2.6).

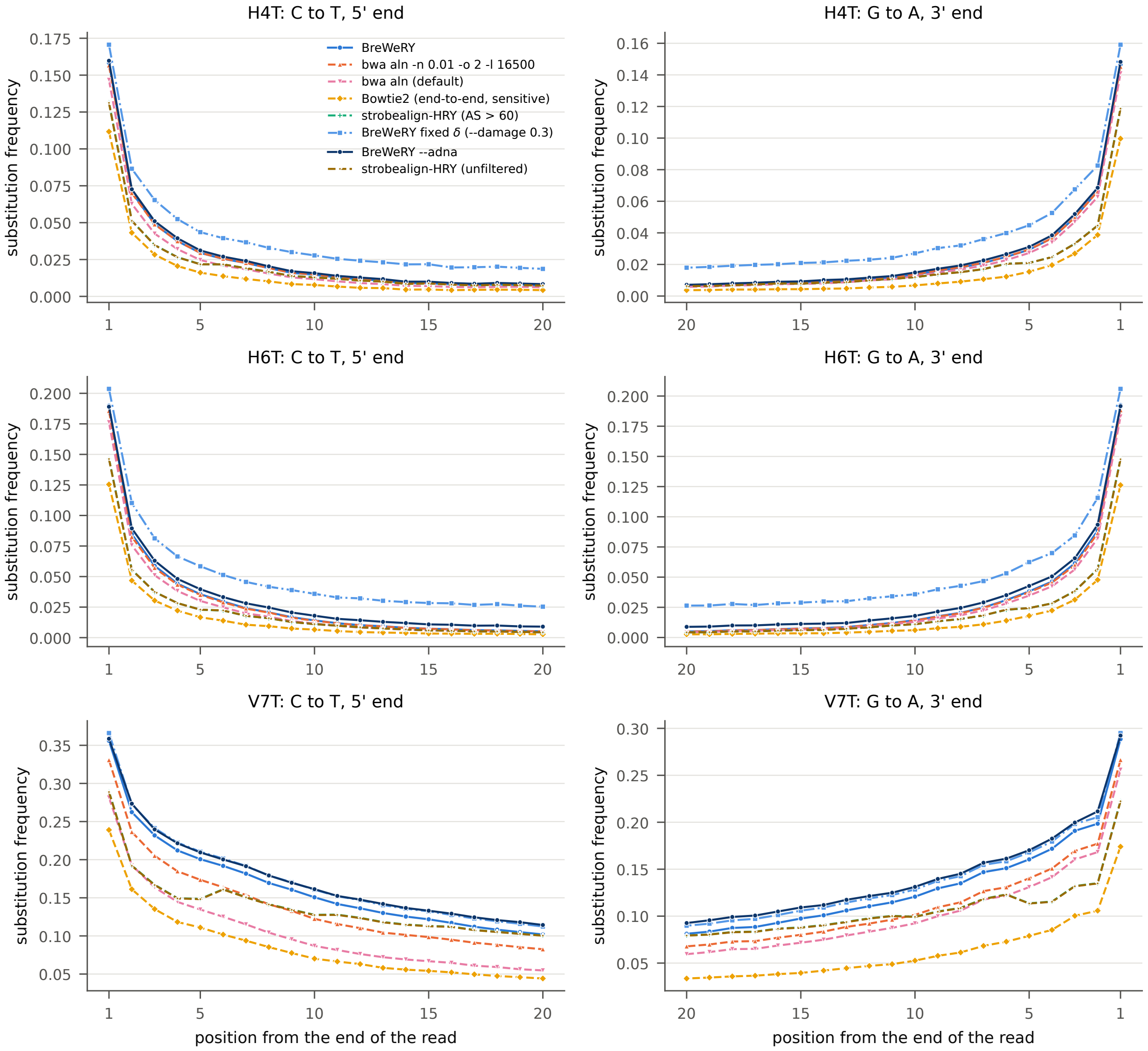

**Figure S22:** Damage pattern measured with bam2prof on the reads of the three teeth aligned to GRCh38 by each aligner (primary alignments with a mapping quality of at least 25, bases with a quality of at least 30). Left: C to T by position from the 5’ end. Right: G to A by position from the 3’ end. There is no truth for these data. The frequencies near the ends depend on how many damaged reads an aligner places, and those in the interior also on how many reads it places through C to T and G to A mismatches far from the ends.

#### S4.13 Calibration of the mapping quality, reference bias and sex of the teeth

Since BreWeRY searches on the RY alphabet and scores damage separately, we checked whether its alignments are biased in three ways (`34_bias_checks.py`, Supplementary Figure S23).

**Calibration of the mapping quality.** On the nine GRCh38 datasets, the endogenous reads mapped by each aligner were grouped by mapping quality, and the fraction placed wrongly in each range was compared with the error claimed by the mapping qualities of the range, the mean of $10^{-q/10}$. Bacterial reads, which have no correct position, are not included. BreWeRY placed fewer reads wrongly than claimed in every range: 24% against 36% between 1 and 9, 1.9% against 4.2% between 10 and 19, 0.27% against 0.64% between 20 and 24 and 0.0045% against 0.020% at 37. It gave no mapping quality between 25 and 36 (Equation (S10) and Supplementary Section S2.7), so that thresholds of 25 and 30 select the same reads. `bwa aln -n 0.01 -o 2 -l 16500` placed more reads wrongly than claimed between 10 and 19 (7.1% against 4.1%), between 20 and 24 (1.2% against 0.64%) and between 25 and 29 (0.67% against 0.32%, 103,218 reads), but fewer at 37 (0.0032% against 0.020%). Bowtie2 placed more reads wrongly than claimed between 25 and 29 (1.8% against 0.25%) and between 30 and 36 (5.5% against 0.071%), and strobealign-HRY in every range, including at 37 and above (0.047% against 0.00070%).

**Reference bias.** An aligner that favors reads matching the reference loses more of the reads that carry divergence substitutions. On the nine GRCh38 datasets, the endogenous reads were grouped by the number of divergence substitutions of their molecule (16,388,863 reads with none, 907,946 with one, 30,410 with two and 841 with three or more). BreWeRY placed correctly with a mapping quality of at least 25 85.2%, 85.5%, 84.2% and 71.9% of them, against 84.9%, 84.8%, 83.6% and 80.3% for `bwa aln` with aDNA parameters. Bowtie2 placed 79.7%, 61.2%, 24.1% and 5.5%, and strobealign-HRY 78.4%, 75.1%, 72.3% and 68.6%. BreWeRY, therefore, showed no reference bias for reads with one or two substitutions, but lost more of the few reads with three or more than `bwa aln`, which is consistent with its smaller budget of differences (`-n 0.02` against `-n 0.01`).

**Chromosomes and strand on the teeth.** For the teeth, which have no truth, we counted the primary alignments with a mapping quality of at least 25 on the X and Y chromosomes, on the mitochondrial genome and on the reverse strand. $R_X$ is the number of reads on chromosome X divided by the number on the autosomes, each divided by the length of the sequences (Mittnik et al., 2016), and $R_Y$ the number of reads on Y divided by the number on X and Y (Skoglund et al., 2013). With every aligner, $R_X$ was between 0.43 and 0.50, close to the value of 0.5 expected for a male, and $R_Y$ between 0.082 and 0.112, above the lower bound of 0.077 for a male of Skoglund et al. (2013). All aligners, therefore, identified the three individuals as male. BreWeRY and `bwa aln` gave similar values on every tooth (for instance, $R_Y$ of 0.098 and 0.098 on V7T), while strobealign-HRY gave the lowest $R_Y$ on every tooth (0.082 on V7T). Between 49.93% and 50.07% of the reads were on the reverse strand.

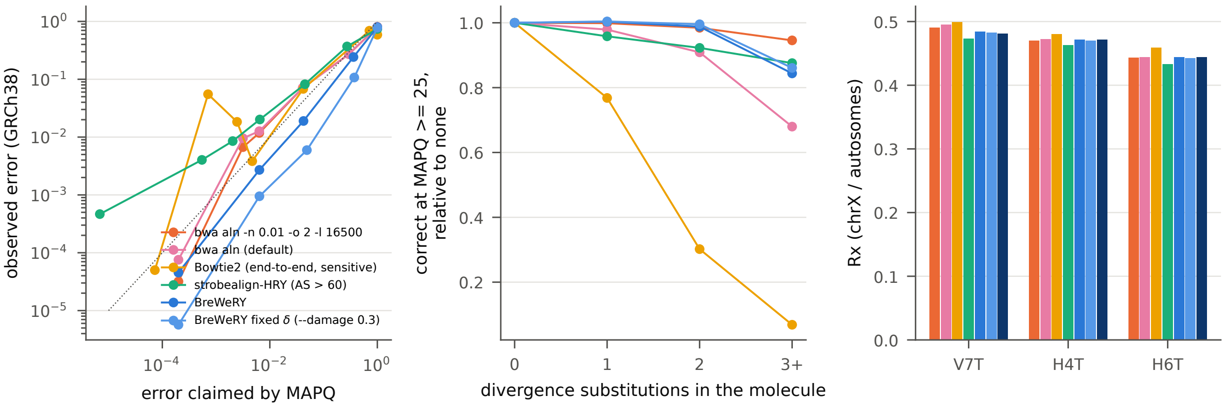

**Figure S23:** Bias checks. Left: calibration of the mapping quality on the nine GRCh38 datasets. For each aligner and range of mapping quality (0, 1 to 9, 10 to 19, 20 to 24, 25 to 29, 30 to 36, 37 and above), the fraction of the mapped endogenous reads placed wrongly against the error claimed by their mapping qualities (mean of $10^{-q/10}$). The dotted line is a perfect calibration, and points below it are conservative. Middle: endogenous reads placed correctly with a mapping quality of at least 25, by number of divergence substitutions in the molecule, relative to the reads without substitution (nine GRCh38 datasets). Right: $R_X$, the reads on chromosome X relative to the autosomes, scaled by their lengths (Mittnik et al., 2016), of the three teeth for each aligner (mapping quality of at least 25). The colors are those of the left panel, and the last bar of each tooth is BreWeRY with `-adna`.

#### S4.14 GC content

Damage converts C into T and G into A, so that a GC-rich molecule carries more damage events, and an aligner that loses damaged reads may under-represent GC-rich regions. Conversely, the environmental DNA of the teeth is GC-rich (the unmapped reads of V7T had a mean GC content of 59.7% with `bwa aln`), so that spurious alignments could raise the GC content of the mapped reads. We examined the GC content of the teeth (`33_gc_bias.py`) and of the simulated GRCh38 datasets (`35_gc_sim.py`).

**Teeth.** GRCh38 was divided into windows of 10 kb (windows with more than 10% of N were left out), and the reads mapped with a mapping quality of at least 25 were counted in each window by their start. For every window GC content, rounded to 1%, the mean number of reads per window was divided by the mean over all windows (Supplementary Figure S24, left). With every aligner, the coverage rose with the GC content of the windows, most on H6T (from 0.71 below 35% GC to 1.85 at 55% or more with `bwa aln`), which is a property of these libraries rather than of an aligner. On H4T and H6T, BreWeRY and `bwa aln` gave the same curves (1.33 and 1.34 on H4T, 1.85 and 1.85 on H6T, at 55% or more), while the fixed damage model gave a steeper one (1.55 and 2.36). On V7T, the most damaged tooth, the curve of BreWeRY was steeper than that of `bwa aln` (0.87 against 0.92 below 35% and 1.33 against 1.15 at 55% or more), and that of Bowtie2 was the flattest (1.00 and 0.97). Accordingly, the 125,080 reads of V7T mapped with a mapping quality of at least 25 by BreWeRY but not by `bwa aln` had a mean GC content of 43.0%, against 41.1% for the 14,108 reads mapped by `bwa aln` only and 39.4% for those mapped by both (Supplementary Figure S24, right). The same was seen on H4T and H6T, on fewer reads (46.6% and 50.9% for the reads mapped by BreWeRY only, against 43.1% and 46.2% for those mapped by both).

**Size of the difference.** The reads mapped by one aligner only and those mapped by both are disjoint sets, so their GC contents can be compared directly (`39_gc_tests.py`, Supplementary Table S13). On every tooth, the reads mapped by BreWeRY alone were richer in GC than those mapped by `bwa aln` alone, by 1.9 to 2.8 percentage points, and the reads mapped by either aligner alone were richer in GC than those mapped by both. The AUC of 0.54 to 0.58 between the reads of BreWeRY alone and those of `bwa aln` alone shows a weak effect. It changed the coverage by GC content only on V7T, where the reads mapped by BreWeRY alone were 10.5% of the reads it mapped, against 0.6% on H4T and 1.0% on H6T.

**Table S13:** GC content of the reads mapped with a mapping quality of at least 25 by one aligner only or by both, on the three teeth: difference in mean GC content (percentage points), area under the curve (AUC, the probability that a read of the first set is richer in GC than one of the second) (computed as the Mann-Whitney $U$ divided by the product of the sizes of the two sets, which are disjoint).

| Tooth | Comparison | Difference | AUC |
| --- | --- | --- | --- |
| V7T | BreWeRY only vs `bwa aln` only | +1.9 | 0.54 |
| V7T | BreWeRY only vs both | +3.6 | 0.60 |
| V7T | `bwa aln` only vs both | +1.7 | 0.55 |
| H4T | BreWeRY only vs `bwa aln` only | +2.8 | 0.58 |
| H4T | BreWeRY only vs both | +3.5 | 0.60 |
| H4T | `bwa aln` only vs both | +0.7 | 0.52 |
| H6T | BreWeRY only vs `bwa aln` only | +2.0 | 0.56 |
| H6T | BreWeRY only vs both | +4.7 | 0.60 |
| H6T | `bwa aln` only vs both | +2.7 | 0.53 |

**Simulated data.** On the three GRCh38 datasets with medium divergence, where the truth is known and the molecules were drawn uniformly along the genome, we computed for every aligner the fraction of endogenous reads placed correctly with a mapping quality of at least 25 by GC content of the read, in bins of 5%, and the fraction of bacterial reads aligned with a mapping quality of at least 25. This fraction depended on GC for every aligner, so we compared the aligners with each other. With high damage, BreWeRY placed correctly 87.7% of the reads with less than 40% GC and 76.9% of those with at least 50%, against 87.3% and 75.5% for `bwa aln`. Its gain was, therefore, larger for GC-rich reads (1.4 against 0.4 percentage points), as expected if it recovers reads whose damage events exceed the budget of `bwa aln`. With medium damage the gains were 0.8 and 0.3 percentage points, and with low damage 0.1 and 0.0. The bacterial reads aligned by BreWeRY with high damage (132) were as GC-rich as the bacterial reads in general (83% of them had at least 50% GC, against 85% of all bacterial reads), and their rate hardly depended on GC (0.19 and 0.17 per 10,000 bacterial reads below and above 50% GC). Those aligned by `bwa aln` (38) were richer in AT (63% with at least 50% GC; 0.12 and 0.04 per 10,000), which is consistent with `bwa aln` rejecting the damaged, GC-rich bacterial reads (Supplementary Section S4.3).

**Interpretation.** The higher GC content of the reads mapped by BreWeRY alone on V7T is what the simulations predict for damaged endogenous reads that `bwa aln` loses. However, the spurious alignments of BreWeRY in the simulations were as GC-rich as the simulated bacterial reads in general, and the environmental reads of the teeth are GC-rich, so these data cannot exclude that part of the additional reads are spurious. If the environmental reads of V7T behaved like the simulated bacteria, whose rate of false positives was at most 0.19 per 10,000 bacterial reads, they would account for very few of the 125,080 additional reads, but the simulated community of 18 bacteria with the damage of the endogenous reads does not represent the environmental DNA of a real tooth.

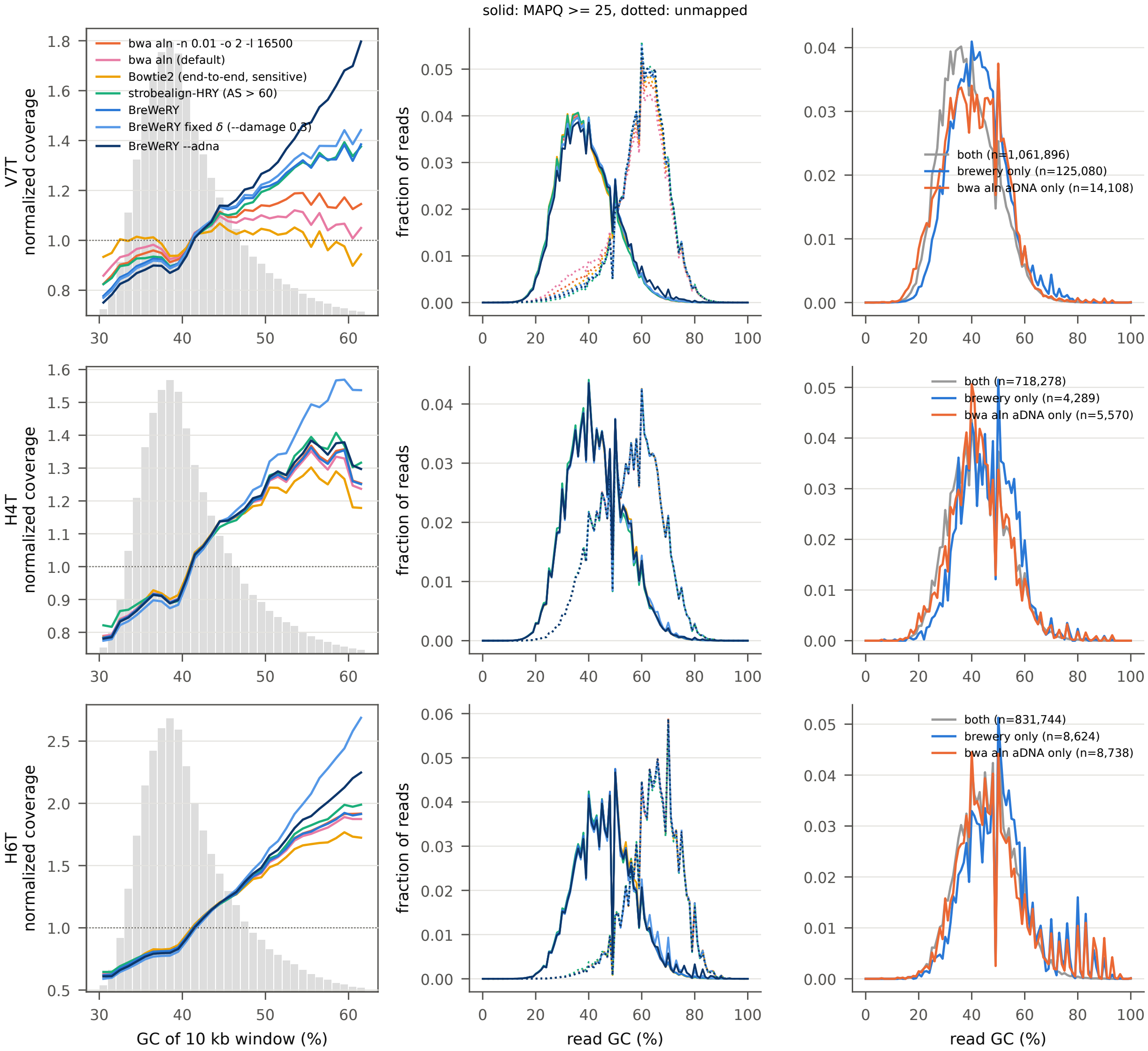

**Figure S24:** GC content of the teeth (rows: V7T, H4T, H6T). Left: coverage of GRCh38 windows of 10 kb by reads mapped with a mapping quality of at least 25, by GC content of the window, relative to the mean over all windows (1: no bias); the gray bars show the number of windows. Middle: GC content of the reads mapped with a mapping quality of at least 25 (solid) and of the unmapped reads (dotted), for each aligner. Right: GC content of the reads mapped with a mapping quality of at least 25 by both BreWeRY and `bwa aln -n 0.01 -o 2 -l 16500`, by BreWeRY only and by `bwa aln` only.

#### S4.15 Index construction, reads gained and lost, and every run

**Table S14:** Index construction. bwa and BreWeRY build their indexes with one thread, Bowtie2 with the number of threads given in Supplementary Section S3; strobealign builds its index in memory at every run, measured by aligning a single read with the threads of the alignment runs (six on the virtual machine, 16 on the desktop computer), with `-k 17 -s 15` except on the giant sequoia (release settings, Supplementary Section S3). The GRCh38 and yeast indexes and the bwa and Bowtie2 indexes of the giant sequoia and T2T-CHM13 were built on the virtual machine, and the BreWeRY indexes of these two genomes, and the indexing cost of strobealign on them, on the desktop computer that aligned them (Supplementary Section S3). Memory: peak resident memory (GB); size: files on disk (GB), excluding the FASTA file (NA: the files were not copied from the computer that built them).

| Genome | Aligner | Wall | CPU | Memory | Size |
| --- | --- | ---: | ---: | ---: | ---: |
| GRCh38 | bwa | 1:23:11 | 1:22:21 | 4.3 | 5.40 |
| GRCh38 | bowtie2 | 1:12:52 | 3:49:34 | 5.7 | 4.17 |
| GRCh38 | brewery | 1:09:41 | 1:09:33 | 4.5 | 5.61 |
| GRCh38 | strobealign (in memory) | 1:57 | 6:08 | 22.3 | 0 |
| yeast | bwa | 0:10 | 0:09 | 0.1 | 0.02 |
| yeast | bowtie2 | 0:13 | 0:38 | 0.1 | 0.03 |
| yeast | brewery | 0:08 | 0:07 | 0.1 | 0.05 |
| yeast | strobealign (in memory) | 0:01 | 0:02 | 0.1 | 0 |
| giant sequoia | bwa | 6:16:52 | 4:44:20 | 11.4 | 14.22 |
| giant sequoia | bowtie2 | 11:38:00 | 14:13:29 | 23.7 | 15.55 |
| giant sequoia | brewery | 2:05:17 | 2:05:14 | 12.1 | NA |
| giant sequoia | strobealign (in memory) | 1:01 | 5:37 | 32.3 | 0 |
| T2T-CHM13 | bwa | 1:39:24 | 1:37:07 | 4.4 | 5.46 |
| T2T-CHM13 | bowtie2 | 1:41:08 | 5:14:14 | 6.1 | 4.42 |
| T2T-CHM13 | brewery | 39:29 | 39:27 | 4.6 | NA |
| T2T-CHM13 | strobealign (in memory) | 0:31 | 3:02 | 21.3 | 0 |

**Table S15:** Endogenous reads placed correctly (mapping quality of at least 25) by BreWeRY (default settings: damage model estimated from the reads) but not by `bwa aln -n 0.01 -o 2 -l 16500` (gained), and the reverse (lost). Gained reads are classified with the simulation truth and the maximum number of differences $D(L)$ allowed by `bwa aln` for a read of length $L$: damage only, divergence and sequencing errors fit within $D(L)$ but the damage events push the read over it; over budget, divergence and sequencing errors alone exceed $D(L)$; within, all differences fit within $D(L)$ (these reads were missed by `bwa aln` for other reasons, mostly a lower mapping quality). Script `14_lost_reads.py`.

| Genome | Div. | Damage | Gained | Damage only | Over budget | Within | Lost |
|---|---|---|---:|---:|---:|---:|---:|
| GRCh38 | high | high | 20,897 | 5,866 | 16 | 14,892 | 6,176 |
| GRCh38 | high | low | 1,114 | 1 | 26 | 999 | 311 |
| GRCh38 | high | mid | 10,092 | 263 | 21 | 9,693 | 2,093 |
| GRCh38 | low | high | 19,996 | 4,987 | 19 | 14,871 | 5,841 |
| GRCh38 | low | low | 921 | 0 | 21 | 792 | 210 |
| GRCh38 | low | mid | 9,974 | 183 | 21 | 9,649 | 1,894 |
| GRCh38 | mid | high | 20,087 | 5,110 | 22 | 14,834 | 5,965 |
| GRCh38 | mid | low | 960 | 0 | 19 | 851 | 227 |
| GRCh38 | mid | mid | 10,075 | 202 | 27 | 9,741 | 2,025 |
| yeast | high | high | 35,199 | 33,598 | 861 | 695 | 11,660 |
| yeast | high | low | 1,028 | 156 | 494 | 347 | 14,422 |
| yeast | high | mid | 9,153 | 7,803 | 685 | 634 | 13,163 |
| yeast | low | high | 4,033 | 3,372 | 12 | 610 | 1,532 |
| yeast | low | low | 78 | 0 | 9 | 49 | 187 |
| yeast | low | mid | 630 | 134 | 12 | 439 | 624 |
| yeast | mid | high | 8,765 | 8,077 | 29 | 615 | 2,781 |
| yeast | mid | low | 164 | 1 | 15 | 114 | 1,303 |
| yeast | mid | mid | 1,335 | 788 | 15 | 495 | 1,903 |

**Table S16:** Every run. CPU: user plus system time (s); wall: wallclock time (s); six threads on the virtual machine, 16 threads on the desktop computer for the giant sequoia and T2T-CHM13; strobealign-HRY with `-k 17 -s 15`, except on the giant sequoia (release settings); strobealign times exclude the in-memory indexing; Mem: peak memory (GB). Correct: endogenous reads placed correctly (% of the endogenous merged reads); wrong: endogenous reads placed elsewhere; bact.: bacterial reads aligned (from 8,000,000 bacterial molecules); at MAPQ $\geq 25$ and $\geq 30$.

| Genome | Div. | Dmg | Method | CPU | Wall | Mem | Corr.25 | Wr.25 | Bact.25 | Corr.30 | Wr.30 | Bact.30 |
|---|---|---|---|---:|---:|---:|---:|---:|---:|---:|---:|---:|
| GRCh38 | low | low | BreWeRY | 12376 | 2089 | 5.9 | 85.61 | 5 | 17 | 85.61 | 5 | 17 |
| GRCh38 | low | low | bwa aln (aDNA) | 39410 | 7061 | 4.4 | 85.57 | 5 | 68 | 85.57 | 2 | 27 |
| GRCh38 | low | low | bwa aln (default) | 1423 | 415 | 4.4 | 85.57 | 2 | 17 | 85.56 | 1 | 7 |
| GRCh38 | low | low | Bowtie2 e2e sens. | 504 | 96 | 3.3 | 89.22 | 1135 | 3 | 88.84 | 1117 | 3 |
| GRCh38 | low | low | strobealign-HRY (AS>60) | 5334 | 899 | 22.3 | 80.39 | 1195 | 113 | 77.64 | 695 | 56 |
| GRCh38 | low | low | BreWeRY fixed $\delta$ | 16986 | 2866 | 6.3 | 84.45 | 5 | 667 | 84.45 | 5 | 667 |
| GRCh38 | low | low | strobealign-HRY (unfiltered) | 5334 | 899 | 22.3 | 80.39 | 1204 | 12777 | 77.64 | 701 | 1448 |
| GRCh38 | low | mid | BreWeRY | 14706 | 2480 | 6.2 | 85.37 | 47 | 54 | 85.37 | 47 | 54 |
| GRCh38 | low | mid | bwa aln (aDNA) | 40637 | 7206 | 4.4 | 84.95 | 45 | 57 | 84.69 | 25 | 24 |
| GRCh38 | low | mid | bwa aln (default) | 1493 | 413 | 4.4 | 84.73 | 190 | 19 | 83.62 | 61 | 7 |
| GRCh38 | low | mid | Bowtie2 e2e sens. | 518 | 98 | 3.3 | 80.12 | 6083 | 2 | 78.83 | 5743 | 2 |
| GRCh38 | low | mid | strobealign-HRY (AS>60) | 5548 | 934 | 22.3 | 78.40 | 1724 | 93 | 75.06 | 1131 | 48 |
| GRCh38 | low | mid | BreWeRY fixed $\delta$ | 18983 | 3202 | 6.4 | 84.30 | 10 | 706 | 84.30 | 10 | 706 |
| GRCh38 | low | mid | strobealign-HRY (unfiltered) | 5548 | 934 | 22.3 | 78.40 | 1759 | 12289 | 75.06 | 1156 | 1369 |
| GRCh38 | low | high | BreWeRY | 18615 | 3142 | 6.3 | 84.85 | 162 | 127 | 84.85 | 162 | 127 |
| GRCh38 | low | high | bwa aln (aDNA) | 43101 | 7590 | 4.4 | 84.12 | 328 | 39 | 82.67 | 126 | 17 |

| Genome | Div. | Dmg | Method | CPU | Wall | Mem | Corr.25 | Wr.25 | Bact.25 | Corr.30 | Wr.30 | Bact.30 |
|---|---|---|---|---:|---:|---:|---:|---:|---:|---:|---:|---:|
| GRCh38 | low | high | bwa aln (default) | 1679 | 447 | 4.4 | 82.45 | 1076 | 14 | 78.70 | 288 | 8 |
| GRCh38 | low | high | Bowtie2 e2e sens. | 514 | 95 | 3.3 | 67.68 | 8127 | 1 | 66.34 | 7406 | 1 |
| GRCh38 | low | high | strobealign-HRY (AS>60) | 5859 | 990 | 22.3 | 75.95 | 2142 | 76 | 71.40 | 1446 | 38 |
| GRCh38 | low | high | BreWeRY fixed $\delta$ | 20547 | 3466 | 6.3 | 84.12 | 9 | 651 | 84.12 | 9 | 651 |
| GRCh38 | low | high | strobealign-HRY (unfiltered) | 5859 | 990 | 22.3 | 75.96 | 2194 | 12092 | 71.40 | 1478 | 1267 |
| GRCh38 | mid | low | BreWeRY | 12571 | 2120 | 5.9 | 85.60 | 5 | 17 | 85.60 | 5 | 17 |
| GRCh38 | mid | low | bwa aln (aDNA) | 38948 | 6910 | 4.4 | 85.57 | 2 | 67 | 85.56 | 1 | 27 |
| GRCh38 | mid | low | bwa aln (default) | 1455 | 446 | 4.4 | 85.57 | 8 | 16 | 85.55 | 5 | 6 |
| GRCh38 | mid | low | Bowtie2 e2e sens. | 523 | 103 | 3.3 | 89.15 | 1146 | 3 | 88.76 | 1124 | 3 |
| GRCh38 | mid | low | strobealign-HRY (AS>60) | 5324 | 895 | 22.3 | 80.35 | 1166 | 113 | 77.60 | 671 | 56 |
| GRCh38 | mid | low | BreWeRY fixed $\delta$ | 17104 | 2885 | 6.4 | 84.44 | 4 | 670 | 84.44 | 4 | 670 |
| GRCh38 | mid | low | strobealign-HRY (unfiltered) | 5324 | 895 | 22.3 | 80.36 | 1177 | 12774 | 77.60 | 676 | 1447 |
| GRCh38 | mid | mid | BreWeRY | 14682 | 2475 | 6.2 | 85.36 | 40 | 58 | 85.36 | 40 | 58 |
| GRCh38 | mid | mid | bwa aln (aDNA) | 41109 | 7429 | 4.4 | 84.94 | 50 | 58 | 84.68 | 25 | 24 |
| GRCh38 | mid | mid | bwa aln (default) | 1690 | 474 | 4.4 | 84.72 | 194 | 19 | 83.59 | 59 | 7 |
| GRCh38 | mid | mid | Bowtie2 e2e sens. | 518 | 100 | 3.3 | 79.99 | 6148 | 2 | 78.70 | 5808 | 2 |
| GRCh38 | mid | mid | strobealign-HRY (AS>60) | 5527 | 933 | 22.3 | 78.37 | 1728 | 94 | 75.01 | 1157 | 50 |
| GRCh38 | mid | mid | BreWeRY fixed $\delta$ | 18957 | 3197 | 6.4 | 84.30 | 8 | 708 | 84.30 | 8 | 708 |
| GRCh38 | mid | mid | strobealign-HRY (unfiltered) | 5527 | 933 | 22.3 | 78.37 | 1765 | 12254 | 75.02 | 1181 | 1359 |
| GRCh38 | mid | high | BreWeRY | 18683 | 3149 | 6.4 | 84.84 | 168 | 132 | 84.84 | 168 | 132 |
| GRCh38 | mid | high | bwa aln (aDNA) | 47146 | 8349 | 4.4 | 84.11 | 329 | 38 | 82.65 | 123 | 17 |
| GRCh38 | mid | high | bwa aln (default) | 2015 | 541 | 4.4 | 82.42 | 1063 | 13 | 78.64 | 288 | 8 |
| GRCh38 | mid | high | Bowtie2 e2e sens. | 518 | 101 | 3.3 | 67.53 | 8170 | 1 | 66.19 | 7456 | 1 |
| GRCh38 | mid | high | strobealign-HRY (AS>60) | 5832 | 981 | 22.3 | 75.93 | 2166 | 76 | 71.36 | 1433 | 38 |
| GRCh38 | mid | high | BreWeRY fixed $\delta$ | 20594 | 3471 | 6.4 | 84.12 | 5 | 652 | 84.12 | 5 | 652 |
| GRCh38 | mid | high | strobealign-HRY (unfiltered) | 5832 | 981 | 22.3 | 75.93 | 2217 | 12095 | 71.36 | 1461 | 1270 |
| GRCh38 | high | low | BreWeRY | 12472 | 2105 | 5.9 | 85.58 | 9 | 17 | 85.58 | 9 | 17 |
| GRCh38 | high | low | bwa aln (aDNA) | 38411 | 6916 | 4.4 | 85.54 | 5 | 67 | 85.53 | 4 | 27 |
| GRCh38 | high | low | bwa aln (default) | 1439 | 440 | 4.4 | 85.54 | 5 | 16 | 85.50 | 4 | 6 |
| GRCh38 | high | low | Bowtie2 e2e sens. | 531 | 103 | 3.3 | 88.71 | 1570 | 3 | 88.20 | 1537 | 3 |
| GRCh38 | high | low | strobealign-HRY (AS>60) | 5392 | 909 | 22.3 | 80.20 | 1241 | 113 | 77.36 | 742 | 56 |
| GRCh38 | high | low | BreWeRY fixed $\delta$ | 17262 | 2913 | 6.3 | 84.41 | 12 | 671 | 84.41 | 12 | 671 |
| GRCh38 | high | low | strobealign-HRY (unfiltered) | 5392 | 909 | 22.3 | 80.20 | 1252 | 12786 | 77.36 | 750 | 1446 |
| GRCh38 | high | mid | BreWeRY | 15024 | 2535 | 6.2 | 85.32 | 48 | 58 | 85.32 | 48 | 58 |
| GRCh38 | high | mid | bwa aln (aDNA) | 41117 | 7259 | 4.4 | 84.91 | 53 | 57 | 84.60 | 28 | 24 |
| GRCh38 | high | mid | bwa aln (default) | 1670 | 467 | 4.4 | 84.63 | 219 | 19 | 83.33 | 66 | 7 |
| GRCh38 | high | mid | Bowtie2 e2e sens. | 520 | 98 | 3.3 | 79.07 | 6300 | 2 | 77.76 | 5921 | 2 |
| GRCh38 | high | mid | strobealign-HRY (AS>60) | 5557 | 937 | 22.3 | 78.21 | 1743 | 94 | 74.77 | 1185 | 50 |
| GRCh38 | high | mid | BreWeRY fixed $\delta$ | 19163 | 3235 | 6.4 | 84.27 | 13 | 711 | 84.27 | 13 | 711 |
| GRCh38 | high | mid | strobealign-HRY (unfiltered) | 5557 | 937 | 22.3 | 78.21 | 1783 | 12252 | 74.77 | 1213 | 1366 |
| GRCh38 | high | high | BreWeRY | 18914 | 3190 | 6.3 | 84.80 | 186 | 132 | 84.80 | 186 | 132 |
| GRCh38 | high | high | bwa aln (aDNA) | 45317 | 7974 | 4.4 | 84.04 | 340 | 39 | 82.45 | 131 | 17 |
| GRCh38 | high | high | bwa aln (default) | 1797 | 487 | 4.4 | 82.18 | 1140 | 14 | 78.15 | 310 | 8 |
| GRCh38 | high | high | Bowtie2 e2e sens. | 526 | 99 | 3.3 | 66.47 | 8173 | 1 | 65.14 | 7439 | 1 |
| GRCh38 | high | high | strobealign-HRY (AS>60) | 5890 | 994 | 22.3 | 75.75 | 2141 | 75 | 71.09 | 1442 | 38 |
| GRCh38 | high | high | BreWeRY fixed $\delta$ | 20785 | 3507 | 6.3 | 84.09 | 17 | 649 | 84.09 | 17 | 649 |
| GRCh38 | high | high | strobealign-HRY (unfiltered) | 5890 | 994 | 22.3 | 75.75 | 2194 | 12099 | 71.10 | 1476 | 1267 |
| yeast | low | low | BreWeRY | 470 | 77 | 0.9 | 94.01 | 0 | 1 | 94.01 | 0 | 1 |

| Genome | Div. | Dmg | Method | CPU | Wall | Mem | Corr.25 | Wr.25 | Bact.25 | Corr.30 | Wr.30 | Bact.30 |
|---|---|---|---|---|---|---|---|---|---|---|---|---|
| yeast | low | low | bwa aln (aDNA) | 848 | 199 | 0.8 | 94.01 | 0 | 2 | 94.01 | 0 | 0 |
| yeast | low | low | bwa aln (default) | 208 | 83 | 0.2 | 94.00 | 1 | 0 | 93.97 | 1 | 0 |
| yeast | low | low | Bowtie2 e2e sens. | 208 | 35 | 0.1 | 94.24 | 87 | 0 | 94.21 | 87 | 0 |
| yeast | low | low | strobealign-HRY (AS>60) | 244 | 109 | 0.1 | 93.03 | 37 | 9 | 92.95 | 17 | 6 |
| yeast | low | low | BreWeRY fixed $\delta$ | 475 | 79 | 0.9 | 93.92 | 0 | 4 | 93.92 | 0 | 4 |
| yeast | low | low | BreWeRY `--adna` | 1043 | 173 | 0.9 | 94.01 | 0 | 2 | 94.01 | 0 | 2 |
| yeast | low | low | BreWeRY `--sensitive` | 5839 | 980 | 1.0 | 94.02 | 0 | 2 | 94.02 | 0 | 2 |
| yeast | low | low | BreWeRY const. $\delta$=0.3 | 440 | 73 | 0.9 | 93.92 | 0 | 5 | 93.92 | 0 | 5 |
| yeast | low | low | BreWeRY est. const. $\delta$ | 440 | 73 | 0.9 | 94.01 | 0 | 1 | 94.01 | 0 | 1 |
| yeast | low | low | Bowtie2 local sens. | 231 | 38 | 0.1 | 94.25 | 56 | 0 | 94.22 | 55 | 0 |
| yeast | low | low | Bowtie2 local v.sens. | 284 | 46 | 0.1 | 94.26 | 54 | 0 | 94.22 | 53 | 0 |
| yeast | low | low | strobealign-HRY (unfiltered) | 244 | 109 | 0.1 | 93.04 | 60 | 2239700 | 92.95 | 40 | 2181680 |
| yeast | low | mid | BreWeRY | 479 | 78 | 0.9 | 93.96 | 8 | 3 | 93.96 | 8 | 3 |
| yeast | low | mid | bwa aln (aDNA) | 1063 | 239 | 0.7 | 93.96 | 5 | 2 | 93.71 | 3 | 0 |
| yeast | low | mid | bwa aln (default) | 234 | 94 | 0.2 | 93.66 | 18 | 0 | 92.51 | 10 | 0 |
| yeast | low | mid | Bowtie2 e2e sens. | 213 | 36 | 0.1 | 87.02 | 486 | 0 | 86.91 | 483 | 0 |
| yeast | low | mid | strobealign-HRY (AS>60) | 251 | 109 | 0.1 | 92.96 | 42 | 5 | 92.85 | 29 | 3 |
| yeast | low | mid | BreWeRY fixed $\delta$ | 468 | 77 | 0.9 | 93.91 | 2 | 5 | 93.91 | 2 | 5 |
| yeast | low | mid | BreWeRY `--adna` | 1051 | 175 | 0.9 | 93.98 | 5 | 4 | 93.98 | 5 | 4 |
| yeast | low | mid | BreWeRY `--sensitive` | 5867 | 985 | 1.0 | 93.99 | 7 | 4 | 93.99 | 7 | 4 |
| yeast | low | mid | BreWeRY const. $\delta$=0.3 | 434 | 72 | 0.9 | 93.90 | 1 | 7 | 93.90 | 1 | 7 |
| yeast | low | mid | BreWeRY est. const. $\delta$ | 447 | 74 | 0.9 | 93.94 | 10 | 2 | 93.94 | 10 | 2 |
| yeast | low | mid | Bowtie2 local sens. | 255 | 41 | 0.1 | 93.34 | 231 | 0 | 93.12 | 220 | 0 |
| yeast | low | mid | Bowtie2 local v.sens. | 291 | 47 | 0.1 | 93.40 | 221 | 0 | 93.16 | 214 | 0 |
| yeast | low | mid | strobealign-HRY (unfiltered) | 251 | 109 | 0.1 | 92.97 | 103 | 2248117 | 92.86 | 86 | 2186338 |
| yeast | low | high | BreWeRY | 500 | 82 | 0.9 | 93.81 | 52 | 5 | 93.81 | 52 | 5 |
| yeast | low | high | bwa aln (aDNA) | 1210 | 261 | 0.7 | 93.68 | 22 | 2 | 92.29 | 8 | 0 |
| yeast | low | high | bwa aln (default) | 221 | 83 | 0.2 | 91.84 | 109 | 0 | 87.99 | 55 | 0 |
| yeast | low | high | Bowtie2 e2e sens. | 193 | 32 | 0.1 | 75.19 | 514 | 0 | 75.07 | 512 | 0 |
| yeast | low | high | strobealign-HRY (AS>60) | 262 | 109 | 0.1 | 92.70 | 118 | 2 | 92.52 | 102 | 1 |
| yeast | low | high | BreWeRY fixed $\delta$ | 473 | 77 | 0.9 | 93.91 | 1 | 7 | 93.91 | 1 | 7 |
| yeast | low | high | BreWeRY `--adna` | 1067 | 177 | 1.0 | 93.93 | 20 | 10 | 93.93 | 20 | 10 |
| yeast | low | high | BreWeRY `--sensitive` | 6016 | 1010 | 1.1 | 93.94 | 24 | 11 | 93.94 | 24 | 11 |
| yeast | low | high | BreWeRY const. $\delta$=0.3 | 450 | 74 | 0.9 | 93.89 | 0 | 12 | 93.89 | 0 | 12 |
| yeast | low | high | BreWeRY est. const. $\delta$ | 471 | 77 | 0.9 | 93.63 | 81 | 4 | 93.63 | 81 | 4 |
| yeast | low | high | Bowtie2 local sens. | 255 | 41 | 0.1 | 90.88 | 416 | 1 | 90.02 | 376 | 0 |
| yeast | low | high | Bowtie2 local v.sens. | 301 | 48 | 0.1 | 91.13 | 389 | 0 | 90.22 | 357 | 0 |
| yeast | low | high | strobealign-HRY (unfiltered) | 262 | 109 | 0.1 | 92.81 | 462 | 2257123 | 92.61 | 409 | 2190991 |
| yeast | mid | low | BreWeRY | 473 | 77 | 0.9 | 93.95 | 3 | 1 | 93.95 | 3 | 1 |
| yeast | mid | low | bwa aln (aDNA) | 861 | 199 | 0.7 | 94.01 | 0 | 2 | 93.96 | 0 | 0 |
| yeast | mid | low | bwa aln (default) | 198 | 78 | 0.2 | 93.92 | 3 | 0 | 93.63 | 1 | 0 |
| yeast | mid | low | Bowtie2 e2e sens. | 189 | 32 | 0.1 | 91.67 | 186 | 0 | 91.58 | 185 | 0 |
| yeast | mid | low | strobealign-HRY (AS>60) | 247 | 109 | 0.1 | 92.98 | 73 | 9 | 92.88 | 52 | 6 |
| yeast | mid | low | BreWeRY fixed $\delta$ | 469 | 76 | 0.9 | 93.87 | 6 | 4 | 93.87 | 6 | 4 |
| yeast | mid | low | BreWeRY `--adna` | 1042 | 173 | 0.9 | 93.99 | 0 | 2 | 93.99 | 0 | 2 |

| Genome | Div. | Dmg | Method | CPU | Wall | Mem | Corr.25 | Wr.25 | Bact.25 | Corr.30 | Wr.30 | Bact.30 |
|---|---|---|---|---:|---:|---:|---:|---:|---:|---:|---:|---:|
| yeast | mid | low | BreWeRY `--sensitive` | 5821 | 976 | 1.0 | 94.00 | 0 | 2 | 94.00 | 0 | 2 |
| yeast | mid | low | BreWeRY const. $\delta$=0.3 | 439 | 71 | 0.9 | 93.86 | 6 | 5 | 93.86 | 6 | 5 |
| yeast | mid | low | BreWeRY est. const. $\delta$ | 443 | 73 | 0.9 | 93.95 | 3 | 1 | 93.95 | 3 | 1 |
| yeast | mid | low | Bowtie2 local sens. | 229 | 37 | 0.1 | 93.63 | 139 | 0 | 93.49 | 139 | 0 |
| yeast | mid | low | Bowtie2 local v.sens. | 266 | 43 | 0.1 | 93.66 | 139 | 0 | 93.52 | 138 | 0 |
| yeast | mid | low | strobealign-HRY (unfiltered) | 247 | 109 | 0.1 | 92.98 | 225 | 2239558 | 92.88 | 189 | 2181585 |
| yeast | mid | mid | BreWeRY | 488 | 80 | 0.9 | 93.86 | 17 | 3 | 93.86 | 17 | 3 |
| yeast | mid | mid | bwa aln (aDNA) | 1083 | 239 | 0.7 | 93.89 | 12 | 1 | 93.24 | 4 | 0 |
| yeast | mid | mid | bwa aln (default) | 209 | 83 | 0.2 | 93.03 | 51 | 0 | 90.74 | 24 | 0 |
| yeast | mid | mid | Bowtie2 e2e sens. | 194 | 33 | 0.1 | 81.49 | 481 | 0 | 81.37 | 474 | 0 |
| yeast | mid | mid | strobealign-HRY (AS>60) | 254 | 109 | 0.1 | 92.86 | 88 | 5 | 92.73 | 69 | 3 |
| yeast | mid | mid | BreWeRY fixed $\delta$ | 473 | 77 | 0.9 | 93.85 | 7 | 5 | 93.85 | 7 | 5 |
| yeast | mid | mid | BreWeRY `--adna` | 1043 | 173 | 1.0 | 93.95 | 11 | 6 | 93.95 | 11 | 6 |
| yeast | mid | mid | BreWeRY `--sensitive` | 5834 | 980 | 1.1 | 93.97 | 14 | 6 | 93.97 | 14 | 6 |
| yeast | mid | mid | BreWeRY const. $\delta$=0.3 | 445 | 72 | 0.9 | 93.83 | 7 | 7 | 93.83 | 7 | 7 |
| yeast | mid | mid | BreWeRY est. const. $\delta$ | 448 | 74 | 0.9 | 93.80 | 27 | 2 | 93.80 | 27 | 2 |
| yeast | mid | mid | Bowtie2 local sens. | 255 | 41 | 0.1 | 92.40 | 290 | 1 | 92.00 | 275 | 0 |
| yeast | mid | mid | Bowtie2 local v.sens. | 295 | 47 | 0.1 | 92.56 | 276 | 0 | 92.12 | 268 | 0 |
| yeast | mid | mid | strobealign-HRY (unfiltered) | 254 | 109 | 0.1 | 92.90 | 341 | 2247910 | 92.76 | 297 | 2186142 |
| yeast | mid | high | BreWeRY | 500 | 83 | 1.0 | 93.68 | 57 | 5 | 93.68 | 57 | 5 |
| yeast | mid | high | bwa aln (aDNA) | 1381 | 291 | 0.8 | 93.36 | 44 | 2 | 91.06 | 14 | 0 |
| yeast | mid | high | bwa aln (default) | 220 | 83 | 0.2 | 90.28 | 151 | 0 | 84.77 | 76 | 0 |
| yeast | mid | high | Bowtie2 e2e sens. | 200 | 33 | 0.1 | 68.75 | 501 | 0 | 68.64 | 497 | 0 |
| yeast | mid | high | strobealign-HRY (AS>60) | 263 | 109 | 0.1 | 92.46 | 159 | 2 | 92.25 | 140 | 1 |
| yeast | mid | high | BreWeRY fixed $\delta$ | 473 | 77 | 0.9 | 93.85 | 7 | 7 | 93.85 | 7 | 7 |
| yeast | mid | high | BreWeRY `--adna` | 1068 | 177 | 1.0 | 93.87 | 26 | 10 | 93.87 | 26 | 10 |
| yeast | mid | high | BreWeRY `--sensitive` | 5894 | 989 | 1.2 | 93.90 | 35 | 11 | 93.90 | 35 | 11 |
| yeast | mid | high | BreWeRY const. $\delta$=0.3 | 442 | 73 | 0.9 | 93.83 | 7 | 12 | 93.83 | 7 | 12 |
| yeast | mid | high | BreWeRY est. const. $\delta$ | 470 | 76 | 0.9 | 93.49 | 107 | 4 | 93.49 | 107 | 4 |
| yeast | mid | high | Bowtie2 local sens. | 271 | 44 | 0.1 | 89.28 | 456 | 1 | 88.12 | 409 | 0 |
| yeast | mid | high | Bowtie2 local v.sens. | 313 | 50 | 0.1 | 89.69 | 424 | 0 | 88.44 | 384 | 0 |
| yeast | mid | high | strobealign-HRY (unfiltered) | 263 | 109 | 0.1 | 92.65 | 934 | 2256834 | 92.40 | 823 | 2190694 |
| yeast | high | low | BreWeRY | 501 | 82 | 0.9 | 93.15 | 25 | 2 | 93.15 | 25 | 2 |
| yeast | high | low | bwa aln (aDNA) | 1114 | 246 | 0.7 | 93.84 | 6 | 2 | 92.98 | 1 | 0 |
| yeast | high | low | bwa aln (default) | 223 | 88 | 0.2 | 92.43 | 47 | 0 | 89.68 | 29 | 0 |
| yeast | high | low | Bowtie2 e2e sens. | 199 | 34 | 0.1 | 78.51 | 371 | 0 | 78.40 | 369 | 0 |
| yeast | high | low | strobealign-HRY (AS>60) | 251 | 110 | 0.1 | 92.65 | 152 | 9 | 92.48 | 141 | 6 |
| yeast | high | low | BreWeRY fixed $\delta$ | 489 | 80 | 0.9 | 93.14 | 17 | 4 | 93.14 | 17 | 4 |
| yeast | high | low | BreWeRY `--adna` | 1076 | 179 | 1.0 | 93.65 | 8 | 2 | 93.65 | 8 | 2 |
| yeast | high | low | BreWeRY `--sensitive` | 5933 | 996 | 1.1 | 93.78 | 6 | 2 | 93.78 | 6 | 2 |
| yeast | high | low | BreWeRY const. $\delta$=0.3 | 459 | 76 | 0.9 | 93.13 | 18 | 5 | 93.13 | 18 | 5 |
| yeast | high | low | BreWeRY est. const. $\delta$ | 463 | 76 | 0.9 | 93.15 | 25 | 2 | 93.15 | 25 | 2 |
| yeast | high | low | Bowtie2 local sens. | 256 | 42 | 0.1 | 90.67 | 346 | 0 | 90.01 | 325 | 0 |

| Genome | Div. | Dmg | Method | CPU | Wall | Mem | Corr.25 | Wr.25 | Bact.25 | Corr.30 | Wr.30 | Bact.30 |
|---|---|---|---|---:|---:|---:|---:|---:|---:|---:|---:|---:|
| yeast | high | low | Bowtie2 local v.sens. | 292 | 47 | 0.1 | 90.99 | 334 | 0 | 90.27 | 314 | 0 |
| yeast | high | low | strobealign-HRY (unfiltered) | 251 | 110 | 0.1 | 92.69 | 1176 | 2239318 | 92.52 | 1069 | 2181357 |
| yeast | high | mid | BreWeRY | 519 | 85 | 1.0 | 92.97 | 64 | 3 | 92.97 | 64 | 3 |
| yeast | high | mid | bwa aln (aDNA) | 1476 | 311 | 0.8 | 93.18 | 40 | 2 | 90.38 | 11 | 0 |
| yeast | high | mid | bwa aln (default) | 242 | 92 | 0.2 | 89.41 | 174 | 0 | 82.96 | 89 | 0 |
| yeast | high | mid | Bowtie2 e2e sens. | 202 | 34 | 0.1 | 65.26 | 491 | 0 | 65.15 | 488 | 0 |
| yeast | high | mid | strobealign-HRY (AS>60) | 261 | 109 | 0.1 | 92.29 | 174 | 4 | 92.07 | 162 | 3 |
| yeast | high | mid | BreWeRY fixed $\delta$ | 487 | 79 | 0.9 | 93.14 | 19 | 5 | 93.14 | 19 | 5 |
| yeast | high | mid | BreWeRY `--adna` | 1106 | 183 | 1.0 | 93.57 | 29 | 5 | 93.57 | 29 | 5 |
| yeast | high | mid | BreWeRY `--sensitive` | 6131 | 1030 | 1.2 | 93.72 | 34 | 6 | 93.72 | 34 | 6 |
| yeast | high | mid | BreWeRY const. $\delta$=0.3 | 466 | 75 | 0.9 | 93.12 | 20 | 7 | 93.12 | 20 | 7 |
| yeast | high | mid | BreWeRY est. const. $\delta$ | 484 | 79 | 0.9 | 92.86 | 72 | 3 | 92.86 | 72 | 3 |
| yeast | high | mid | Bowtie2 local sens. | 271 | 44 | 0.1 | 88.71 | 411 | 1 | 87.59 | 363 | 0 |
| yeast | high | mid | Bowtie2 local v.sens. | 310 | 50 | 0.1 | 89.24 | 382 | 0 | 88.03 | 347 | 0 |
| yeast | high | mid | strobealign-HRY (unfiltered) | 261 | 109 | 0.1 | 92.50 | 1580 | 2247980 | 92.24 | 1417 | 2186179 |
| yeast | high | high | BreWeRY | 556 | 92 | 1.1 | 92.81 | 139 | 5 | 92.81 | 139 | 5 |
| yeast | high | high | bwa aln (aDNA) | 1744 | 357 | 0.8 | 91.59 | 115 | 2 | 85.89 | 17 | 0 |
| yeast | high | high | bwa aln (default) | 241 | 91 | 0.2 | 84.22 | 331 | 0 | 74.22 | 136 | 0 |
| yeast | high | high | Bowtie2 e2e sens. | 205 | 34 | 0.1 | 52.63 | 464 | 0 | 52.55 | 461 | 0 |
| yeast | high | high | strobealign-HRY (AS>60) | 275 | 110 | 0.1 | 91.46 | 237 | 2 | 91.13 | 220 | 1 |
| yeast | high | high | BreWeRY fixed $\delta$ | 499 | 81 | 0.9 | 93.15 | 24 | 7 | 93.15 | 24 | 7 |
| yeast | high | high | BreWeRY `--adna` | 1138 | 190 | 1.1 | 93.48 | 71 | 12 | 93.48 | 71 | 12 |
| yeast | high | high | BreWeRY `--sensitive` | 6151 | 1032 | 1.4 | 93.65 | 72 | 13 | 93.65 | 72 | 13 |
| yeast | high | high | BreWeRY const. $\delta$=0.3 | 460 | 76 | 0.9 | 93.13 | 25 | 12 | 93.13 | 25 | 12 |
| yeast | high | high | BreWeRY est. const. $\delta$ | 500 | 82 | 0.9 | 92.64 | 163 | 5 | 92.64 | 163 | 5 |
| yeast | high | high | Bowtie2 local sens. | 275 | 44 | 0.1 | 84.14 | 547 | 0 | 82.02 | 455 | 0 |
| yeast | high | high | Bowtie2 local v.sens. | 313 | 50 | 0.1 | 84.94 | 506 | 0 | 82.66 | 424 | 0 |
| yeast | high | high | strobealign-HRY (unfiltered) | 275 | 110 | 0.1 | 92.00 | 2892 | 2256704 | 91.56 | 2583 | 2190572 |
| giant sequoia | low | low | BreWeRY | 3637 | 231 | 13.8 | 63.64 | 12 | 55 | 63.64 | 12 | 55 |
| giant sequoia | low | low | bwa aln (aDNA) | 23485 | 1811 | 11.5 | 63.53 | 9 | 142 | 63.53 | 7 | 46 |
| giant sequoia | low | low | bwa aln (default) | 884 | 309 | 11.5 | 63.54 | 10 | 68 | 63.53 | 6 | 24 |
| giant sequoia | low | low | Bowtie2 e2e sens. | 294 | 25 | 11.0 | 75.07 | 2670 | 30 | 73.75 | 2646 | 30 |
| giant sequoia | low | low | strobealign-HRY (AS>60) | 928 | 59 | 33.2 | 45.25 | 1046 | 112 | 40.64 | 633 | 83 |
| giant sequoia | low | low | BreWeRY fixed $\delta$ | 3694 | 234 | 14.0 | 60.47 | 17 | 184 | 60.47 | 17 | 184 |
| giant sequoia | low | low | strobealign-HRY (unfiltered) | 928 | 59 | 33.2 | 45.25 | 1062 | 346090 | 40.64 | 646 | 308298 |
| giant sequoia | low | mid | BreWeRY | 3701 | 235 | 13.9 | 62.99 | 74 | 76 | 62.99 | 74 | 76 |
| giant sequoia | low | mid | bwa aln (aDNA) | 26262 | 1989 | 11.5 | 62.16 | 111 | 126 | 62.03 | 83 | 43 |
| giant sequoia | low | mid | bwa aln (default) | 1043 | 323 | 11.5 | 62.26 | 454 | 72 | 61.62 | 164 | 25 |
| giant sequoia | low | mid | Bowtie2 e2e sens. | 309 | 26 | 11.0 | 63.61 | 12930 | 21 | 59.64 | 12535 | 21 |
| giant sequoia | low | mid | strobealign-HRY (AS>60) | 1023 | 65 | 33.2 | 42.96 | 1289 | 116 | 38.43 | 818 | 79 |
| giant sequoia | low | mid | BreWeRY fixed $\delta$ | 3723 | 236 | 14.1 | 60.10 | 13 | 223 | 60.10 | 13 | 223 |
| giant sequoia | low | mid | strobealign-HRY (unfiltered) | 1023 | 65 | 33.2 | 42.96 | 1323 | 323146 | 38.43 | 837 | 286260 |
| giant sequoia | low | high | BreWeRY | 3853 | 244 | 14.1 | 61.86 | 436 | 94 | 61.86 | 436 | 94 |
| giant sequoia | low | high | bwa aln (aDNA) | 30032 | 2233 | 11.5 | 60.92 | 525 | 112 | 60.21 | 243 | 38 |
| giant sequoia | low | high | bwa aln (default) | 1185 | 333 | 11.5 | 60.69 | 2132 | 79 | 58.45 | 646 | 24 |
| giant sequoia | low | high | Bowtie2 e2e sens. | 317 | 26 | 11.0 | 52.83 | 17147 | 19 | 48.32 | 16253 | 18 |

| Genome | Div. | Dmg | Method | CPU | Wall | Mem | Corr.25 | Wr.25 | Bact.25 | Corr.30 | Wr.30 | Bact.30 |
|---|---|---|---|---:|---:|---:|---:|---:|---:|---:|---:|---:|
| giant sequoia | low | high | strobealign-HRY (AS>60) | 1157 | 74 | 33.2 | 40.55 | 2056 | 104 | 35.68 | 1336 | 78 |
| giant sequoia | low | high | BreWeRY fixed $\delta$ | 3764 | 239 | 14.2 | 59.65 | 19 | 232 | 59.65 | 19 | 232 |
| giant sequoia | low | high | strobealign-HRY (unfiltered) | 1157 | 74 | 33.2 | 40.56 | 2115 | 276927 | 35.68 | 1370 | 242595 |
| giant sequoia | mid | low | BreWeRY | 3628 | 230 | 13.7 | 63.62 | 10 | 55 | 63.62 | 10 | 55 |
| giant sequoia | mid | low | bwa aln (aDNA) | 23509 | 1812 | 11.5 | 63.51 | 9 | 142 | 63.51 | 5 | 45 |
| giant sequoia | mid | low | bwa aln (default) | 889 | 308 | 11.5 | 63.52 | 13 | 67 | 63.50 | 8 | 23 |
| giant sequoia | mid | low | Bowtie2 e2e sens. | 292 | 25 | 11.0 | 74.80 | 2897 | 30 | 73.35 | 2874 | 30 |
| giant sequoia | mid | low | strobealign-HRY (AS>60) | 933 | 59 | 33.2 | 45.18 | 1085 | 114 | 40.57 | 668 | 84 |
| giant sequoia | mid | low | BreWeRY fixed $\delta$ | 3683 | 234 | 14.0 | 60.45 | 16 | 183 | 60.45 | 16 | 183 |
| giant sequoia | mid | low | strobealign-HRY (unfiltered) | 933 | 59 | 33.2 | 45.18 | 1106 | 346219 | 40.57 | 680 | 308407 |
| giant sequoia | mid | mid | BreWeRY | 3624 | 237 | 14.0 | 62.97 | 81 | 76 | 62.97 | 81 | 76 |
| giant sequoia | mid | mid | bwa aln (aDNA) | 26345 | 2116 | 11.5 | 62.13 | 122 | 126 | 62.00 | 90 | 43 |
| giant sequoia | mid | mid | bwa aln (default) | 1052 | 326 | 11.5 | 62.24 | 475 | 72 | 61.56 | 178 | 25 |
| giant sequoia | mid | mid | Bowtie2 e2e sens. | 310 | 26 | 11.0 | 63.32 | 12933 | 21 | 59.32 | 12524 | 21 |
| giant sequoia | mid | mid | strobealign-HRY (AS>60) | 1032 | 65 | 33.2 | 42.89 | 1307 | 116 | 38.36 | 840 | 79 |
| giant sequoia | mid | mid | BreWeRY fixed $\delta$ | 3736 | 237 | 14.1 | 60.08 | 18 | 225 | 60.08 | 18 | 225 |
| giant sequoia | mid | mid | strobealign-HRY (unfiltered) | 1032 | 65 | 33.2 | 42.89 | 1339 | 323117 | 38.36 | 859 | 286220 |
| giant sequoia | mid | high | BreWeRY | 3817 | 242 | 14.2 | 61.85 | 457 | 89 | 61.85 | 457 | 89 |
| giant sequoia | mid | high | bwa aln (aDNA) | 30198 | 2244 | 11.5 | 60.90 | 555 | 113 | 60.16 | 265 | 38 |
| giant sequoia | mid | high | bwa aln (default) | 1185 | 328 | 11.5 | 60.65 | 2168 | 80 | 58.34 | 670 | 24 |
| giant sequoia | mid | high | Bowtie2 e2e sens. | 315 | 26 | 11.0 | 52.57 | 17105 | 19 | 48.06 | 16198 | 18 |
| giant sequoia | mid | high | strobealign-HRY (AS>60) | 1145 | 73 | 33.2 | 40.50 | 2078 | 104 | 35.62 | 1366 | 78 |
| giant sequoia | mid | high | BreWeRY fixed $\delta$ | 3763 | 239 | 14.3 | 59.63 | 22 | 234 | 59.63 | 22 | 234 |
| giant sequoia | mid | high | strobealign-HRY (unfiltered) | 1145 | 73 | 33.2 | 40.50 | 2141 | 276913 | 35.62 | 1401 | 242549 |
| giant sequoia | high | low | BreWeRY | 3681 | 233 | 13.8 | 63.37 | 45 | 58 | 63.37 | 45 | 58 |
| giant sequoia | high | low | bwa aln (aDNA) | 23686 | 1829 | 11.5 | 63.18 | 16 | 142 | 63.17 | 11 | 45 |
| giant sequoia | high | low | bwa aln (default) | 922 | 318 | 11.5 | 63.23 | 60 | 69 | 63.10 | 26 | 23 |
| giant sequoia | high | low | Bowtie2 e2e sens. | 299 | 25 | 11.0 | 70.84 | 5932 | 30 | 68.10 | 5824 | 30 |
| giant sequoia | high | low | strobealign-HRY (AS>60) | 969 | 62 | 33.2 | 44.33 | 1510 | 115 | 39.62 | 991 | 84 |
| giant sequoia | high | low | BreWeRY fixed $\delta$ | 3718 | 236 | 14.0 | 60.20 | 60 | 185 | 60.20 | 60 | 185 |
| giant sequoia | high | low | strobealign-HRY (unfiltered) | 969 | 62 | 33.2 | 44.33 | 1548 | 346163 | 39.62 | 1011 | 308370 |
| giant sequoia | high | mid | BreWeRY | 3772 | 239 | 14.1 | 62.69 | 184 | 81 | 62.69 | 184 | 81 |
| giant sequoia | high | mid | bwa aln (aDNA) | 26787 | 2031 | 11.5 | 61.82 | 206 | 129 | 61.54 | 122 | 44 |
| giant sequoia | high | mid | bwa aln (default) | 1082 | 339 | 11.5 | 61.89 | 854 | 71 | 60.70 | 289 | 25 |
| giant sequoia | high | mid | Bowtie2 e2e sens. | 313 | 26 | 11.0 | 59.28 | 14161 | 21 | 54.87 | 13610 | 21 |
| giant sequoia | high | mid | strobealign-HRY (AS>60) | 1067 | 68 | 33.2 | 42.15 | 1754 | 118 | 37.50 | 1158 | 81 |
| giant sequoia | high | mid | BreWeRY fixed $\delta$ | 3796 | 241 | 14.3 | 59.83 | 67 | 223 | 59.83 | 67 | 223 |
| giant sequoia | high | mid | strobealign-HRY (unfiltered) | 1067 | 68 | 33.2 | 42.15 | 1820 | 323281 | 37.50 | 1192 | 286359 |
| giant sequoia | high | high | BreWeRY | 3904 | 247 | 14.3 | 61.45 | 660 | 94 | 61.45 | 660 | 94 |
| giant sequoia | high | high | bwa aln (aDNA) | 31005 | 2313 | 11.5 | 60.56 | 753 | 115 | 59.45 | 308 | 40 |
| giant sequoia | high | high | bwa aln (default) | 1236 | 367 | 11.5 | 60.04 | 3050 | 78 | 56.92 | 872 | 24 |
| giant sequoia | high | high | Bowtie2 e2e sens. | 315 | 26 | 11.0 | 48.76 | 17321 | 18 | 44.27 | 16316 | 17 |
| giant sequoia | high | high | strobealign-HRY (AS>60) | 1172 | 75 | 33.2 | 39.79 | 2488 | 101 | 34.78 | 1632 | 75 |
| giant sequoia | high | high | BreWeRY fixed $\delta$ | 3823 | 243 | 14.3 | 59.39 | 76 | 232 | 59.39 | 76 | 232 |
| giant sequoia | high | high | strobealign-HRY (unfiltered) | 1172 | 75 | 33.2 | 39.79 | 2574 | 277014 | 34.78 | 1679 | 242706 |
| T2T-CHM13 | low | low | BreWeRY | 6555 | 413 | 6.6 | 80.92 | 6 | 23 | 80.92 | 6 | 23 |
| T2T-CHM13 | low | low | bwa aln (aDNA) | 22358 | 1575 | 4.5 | 80.89 | 7 | 83 | 80.89 | 3 | 38 |
| T2T-CHM13 | low | low | bwa aln (default) | 698 | 138 | 4.5 | 80.89 | 7 | 22 | 80.88 | 4 | 8 |

| Genome | Div. | Dmg | Method | CPU | Wall | Mem | Corr.25 | Wr.25 | Bact.25 | Corr.30 | Wr.30 | Bact.30 |
|---|---|---|---|---:|---:|---:|---:|---:|---:|---:|---:|---:|
| T2T-CHM13 | low | low | Bowtie2 e2e sens. | 244 | 17 | 3.7 | 84.56 | 1477 | 5 | 84.19 | 1469 | 5 |
| T2T-CHM13 | low | low | strobealign-HRY (AS>60) | 1924 | 145 | 21.3 | 75.96 | 2373 | 120 | 73.33 | 1547 | 61 |
| T2T-CHM13 | low | low | BreWeRY fixed $\delta$ | 8679 | 544 | 8.1 | 79.82 | 9 | 697 | 79.82 | 9 | 697 |
| T2T-CHM13 | low | low | strobealign-HRY (unfiltered) | 1924 | 145 | 21.3 | 75.96 | 2397 | 12838 | 73.33 | 1568 | 1458 |
| T2T-CHM13 | low | mid | BreWeRY | 7782 | 490 | 7.5 | 80.66 | 43 | 45 | 80.66 | 43 | 45 |
| T2T-CHM13 | low | mid | bwa aln (aDNA) | 23544 | 1648 | 4.6 | 80.27 | 55 | 61 | 80.03 | 39 | 24 |
| T2T-CHM13 | low | mid | bwa aln (default) | 830 | 147 | 4.5 | 80.08 | 219 | 21 | 79.02 | 88 | 3 |
| T2T-CHM13 | low | mid | Bowtie2 e2e sens. | 252 | 18 | 3.7 | 75.88 | 7935 | 5 | 74.64 | 7578 | 5 |
| T2T-CHM13 | low | mid | strobealign-HRY (AS>60) | 2022 | 139 | 21.3 | 74.06 | 4258 | 100 | 70.87 | 3146 | 49 |
| T2T-CHM13 | low | mid | BreWeRY fixed $\delta$ | 9711 | 609 | 8.5 | 79.67 | 7 | 707 | 79.67 | 7 | 707 |
| T2T-CHM13 | low | mid | strobealign-HRY (unfiltered) | 2022 | 139 | 21.3 | 74.06 | 4337 | 12479 | 70.87 | 3202 | 1373 |
| T2T-CHM13 | low | high | BreWeRY | 9630 | 604 | 8.1 | 80.17 | 173 | 129 | 80.17 | 173 | 129 |
| T2T-CHM13 | low | high | bwa aln (aDNA) | 25931 | 1796 | 5.7 | 79.47 | 302 | 43 | 78.10 | 106 | 19 |
| T2T-CHM13 | low | high | bwa aln (default) | 956 | 154 | 4.5 | 77.91 | 1222 | 11 | 74.38 | 331 | 4 |
| T2T-CHM13 | low | high | Bowtie2 e2e sens. | 252 | 18 | 3.7 | 64.01 | 10292 | 4 | 62.72 | 9566 | 3 |
| T2T-CHM13 | low | high | strobealign-HRY (AS>60) | 2153 | 143 | 21.3 | 71.70 | 5252 | 63 | 67.37 | 3813 | 32 |
| T2T-CHM13 | low | high | BreWeRY fixed $\delta$ | 10614 | 665 | 8.9 | 79.50 | 11 | 684 | 79.50 | 11 | 684 |
| T2T-CHM13 | low | high | strobealign-HRY (unfiltered) | 2153 | 143 | 21.3 | 71.71 | 5348 | 12214 | 67.37 | 3876 | 1280 |
| T2T-CHM13 | mid | low | BreWeRY | 6553 | 413 | 6.7 | 80.92 | 9 | 24 | 80.92 | 9 | 24 |
| T2T-CHM13 | mid | low | bwa aln (aDNA) | 22282 | 1577 | 4.5 | 80.89 | 3 | 85 | 80.89 | 3 | 38 |
| T2T-CHM13 | mid | low | bwa aln (default) | 697 | 136 | 4.5 | 80.90 | 7 | 23 | 80.88 | 5 | 9 |
| T2T-CHM13 | mid | low | Bowtie2 e2e sens. | 245 | 17 | 3.7 | 84.53 | 1564 | 6 | 84.15 | 1553 | 6 |
| T2T-CHM13 | mid | low | strobealign-HRY (AS>60) | 1934 | 125 | 21.3 | 75.94 | 2499 | 116 | 73.30 | 1608 | 60 |
| T2T-CHM13 | mid | low | BreWeRY fixed $\delta$ | 8677 | 544 | 8.3 | 79.82 | 12 | 697 | 79.82 | 12 | 697 |
| T2T-CHM13 | mid | low | strobealign-HRY (unfiltered) | 1934 | 125 | 21.3 | 75.94 | 2529 | 12850 | 73.30 | 1630 | 1459 |
| T2T-CHM13 | mid | mid | BreWeRY | 7826 | 493 | 7.6 | 80.65 | 48 | 45 | 80.65 | 48 | 45 |
| T2T-CHM13 | mid | mid | bwa aln (aDNA) | 23535 | 1653 | 4.6 | 80.27 | 56 | 61 | 80.01 | 36 | 24 |
| T2T-CHM13 | mid | mid | bwa aln (default) | 829 | 146 | 4.5 | 80.07 | 206 | 21 | 78.99 | 88 | 3 |
| T2T-CHM13 | mid | mid | Bowtie2 e2e sens. | 252 | 18 | 3.7 | 75.76 | 7985 | 5 | 74.51 | 7623 | 5 |
| T2T-CHM13 | mid | mid | strobealign-HRY (AS>60) | 2028 | 135 | 21.3 | 74.04 | 4365 | 100 | 70.84 | 3227 | 49 |
| T2T-CHM13 | mid | mid | BreWeRY fixed $\delta$ | 9756 | 611 | 8.5 | 79.67 | 9 | 706 | 79.67 | 9 | 706 |
| T2T-CHM13 | mid | mid | strobealign-HRY (unfiltered) | 2028 | 135 | 21.3 | 74.04 | 4451 | 12456 | 70.84 | 3289 | 1377 |
| T2T-CHM13 | mid | high | BreWeRY | 9624 | 604 | 8.2 | 80.17 | 185 | 128 | 80.17 | 185 | 128 |
| T2T-CHM13 | mid | high | bwa aln (aDNA) | 25946 | 1809 | 5.6 | 79.46 | 321 | 44 | 78.08 | 113 | 20 |
| T2T-CHM13 | mid | high | bwa aln (default) | 956 | 154 | 4.5 | 77.88 | 1222 | 11 | 74.31 | 329 | 4 |
| T2T-CHM13 | mid | high | Bowtie2 e2e sens. | 255 | 18 | 3.7 | 63.88 | 10245 | 4 | 62.59 | 9500 | 3 |
| T2T-CHM13 | mid | high | strobealign-HRY (AS>60) | 2113 | 150 | 21.3 | 71.68 | 5263 | 65 | 67.34 | 3817 | 34 |
| T2T-CHM13 | mid | high | BreWeRY fixed $\delta$ | 10611 | 665 | 8.9 | 79.49 | 13 | 685 | 79.49 | 13 | 685 |
| T2T-CHM13 | mid | high | strobealign-HRY (unfiltered) | 2113 | 150 | 21.3 | 71.69 | 5358 | 12203 | 67.34 | 3880 | 1281 |
| T2T-CHM13 | high | low | BreWeRY | 6612 | 417 | 6.6 | 80.90 | 7 | 22 | 80.90 | 7 | 22 |
| T2T-CHM13 | high | low | bwa aln (aDNA) | 22342 | 1577 | 4.5 | 80.87 | 5 | 82 | 80.86 | 3 | 37 |
| T2T-CHM13 | high | low | bwa aln (default) | 706 | 138 | 4.5 | 80.87 | 8 | 22 | 80.83 | 5 | 8 |
| T2T-CHM13 | high | low | Bowtie2 e2e sens. | 244 | 17 | 3.7 | 84.08 | 2172 | 6 | 83.59 | 2138 | 6 |
| T2T-CHM13 | high | low | strobealign-HRY (AS>60) | 1889 | 120 | 21.3 | 75.78 | 2682 | 117 | 73.06 | 1742 | 60 |
| T2T-CHM13 | high | low | BreWeRY fixed $\delta$ | 8730 | 547 | 8.0 | 79.80 | 6 | 699 | 79.80 | 6 | 699 |
| T2T-CHM13 | high | low | strobealign-HRY (unfiltered) | 1889 | 120 | 21.3 | 75.78 | 2727 | 12855 | 73.06 | 1771 | 1461 |
| T2T-CHM13 | high | mid | BreWeRY | 7969 | 503 | 7.4 | 80.62 | 55 | 45 | 80.62 | 55 | 45 |
| T2T-CHM13 | high | mid | bwa aln (aDNA) | 23680 | 1642 | 4.7 | 80.23 | 62 | 61 | 79.93 | 44 | 24 |

| Genome | Div. | Dmg | Method | CPU | Wall | Mem | Corr.25 | Wr.25 | Bact.25 | Corr.30 | Wr.30 | Bact.30 |
|---|---|---|---|---:|---:|---:|---:|---:|---:|---:|---:|---:|
| T2T-CHM13 | high | mid | bwa aln (default) | 852 | 141 | 4.5 | 79.97 | 243 | 21 | 78.75 | 94 | 3 |
| T2T-CHM13 | high | mid | Bowtie2 e2e sens. | 252 | 18 | 3.7 | 74.88 | 8218 | 4 | 73.61 | 7812 | 4 |
| T2T-CHM13 | high | mid | strobealign-HRY (AS>60) | 1999 | 126 | 21.3 | 73.88 | 4385 | 100 | 70.60 | 3268 | 49 |
| T2T-CHM13 | high | mid | BreWeRY fixed $\delta$ | 9898 | 621 | 8.5 | 79.64 | 6 | 709 | 79.64 | 6 | 709 |
| T2T-CHM13 | high | mid | strobealign-HRY (unfiltered) | 1999 | 126 | 21.3 | 73.88 | 4487 | 12481 | 70.60 | 3339 | 1375 |
| T2T-CHM13 | high | high | BreWeRY | 9807 | 618 | 8.0 | 80.13 | 189 | 128 | 80.13 | 189 | 128 |
| T2T-CHM13 | high | high | bwa aln (aDNA) | 26848 | 1858 | 5.6 | 79.40 | 330 | 43 | 77.89 | 115 | 19 |
| T2T-CHM13 | high | high | bwa aln (default) | 993 | 155 | 4.5 | 77.66 | 1332 | 11 | 73.85 | 340 | 4 |
| T2T-CHM13 | high | high | Bowtie2 e2e sens. | 254 | 18 | 3.7 | 62.89 | 10425 | 4 | 61.61 | 9638 | 3 |
| T2T-CHM13 | high | high | strobealign-HRY (AS>60) | 2107 | 133 | 21.3 | 71.50 | 5349 | 63 | 67.08 | 3880 | 32 |
| T2T-CHM13 | high | high | BreWeRY fixed $\delta$ | 10675 | 669 | 8.8 | 79.47 | 14 | 683 | 79.47 | 14 | 683 |
| T2T-CHM13 | high | high | strobealign-HRY (unfiltered) | 2107 | 133 | 21.3 | 71.51 | 5457 | 12213 | 67.09 | 3946 | 1280 |

### S5 Extended discussion

The usual way to align aDNA is to relax the number of differences allowed by a general-purpose aligner. This treats damage as if it were divergence or sequencing error, that is, as differences that are equally likely at any position and for any substitution. Our simulations show that this assumption does not hold. On the GRCh38 datasets with the medium and high damage profiles, damage caused between 0.51 and 0.97 differences per read on average, while sequencing errors left after merging caused 0.013 and the divergence between a Neanderthal and GRCh38 0.084 (see Supplementary Figure S5). Damage and divergence were of the same magnitude only for the low damage profile, whose rates are consistent with a library treated with uracil-DNA-glycosylase, and for the most divergent yeast strains. We, therefore, argue that most of a budget of differences tuned for aDNA is spent on damage, and that this budget should be spent on the differences that damage cannot explain. On the GRCh38 datasets with high damage, BreWeRY placed correctly, with a mapping quality of at least 25, 60,980 endogenous reads that `bwa aln` with aDNA parameters did not, and 26.2% of them had divergence and sequencing errors within the budget of `bwa aln` but were pushed over it by their damage events. Conversely, `bwa aln` placed correctly 17,982 reads that BreWeRY did not (see Supplementary Table S15).

Searching on the RY alphabet has a second consequence that we did not anticipate when designing BreWeRY. Every transition is invisible in RY space, and transitions are about two thirds of the substitutions between closely related genomes (we simulated ratios of transitions to transversions of 2.1 for human, 2.75 for yeast and 2.5 for the giant sequoia). The search, therefore, only spends its budget on approximately one third of the true divergence. On the GRCh38 and T2T-CHM13 datasets, the three levels of divergence are small compared to damage, and their effect is best seen on yeast, whose most divergent level is ten times that of a Neanderthal. At that level, BreWeRY placed 93.0% of the endogenous reads correctly with a mapping quality of at least 25, against 92.9% for `bwa aln` with aDNA parameters, but placed 0.39 reads wrongly per 10,000 against 0.28 (see Supplementary Section S4.9). Transitions caused by divergence are, however, still scored in DNA space. A mismatch that cannot be explained by damage costs as much as in `bwa aln`, and only C to T and G to A substitutions are discounted. We note that, at the level of a single read, a C to T transition caused by divergence, which is frequent at CpG sites in mammals (Kong et al., 2012), cannot be distinguished from damage. Downstream analyses that are sensitive to this, such as genotype calling, should continue to model damage explicitly (Jónsson et al., 2013; Prüfer, 2018).

By default, BreWeRY estimates its damage model from the reads it aligns. On the three teeth, the estimated rate at the end of the molecules was 0.1166 (H4T), 0.1409 (H6T) and 0.2382 (V7T), and the estimated rate in the interior was between 0.0046 (H6T) and 0.0269 (V7T), far below the floor of 0.1 of the fixed model (`-damage 0.3`). A floor of 0.1 discounts every C to T and G to A substitution in the interior of the reads as if one cytosine in ten were deaminated, which is not the case for these libraries. On V7T, the most damaged tooth, the fixed model was faster than the estimated one (0.25 against 0.42 times the CPU time of `bwa aln` with aDNA parameters), but it was slower on H4T (0.38 against 0.32), on H6T (0.79 against 0.62) and on the nine GRCh38 datasets (0.45 against 0.37). Since BreWeRY discounts damage, it could also inflate the damage measured on its alignments, which is used to authenticate aDNA. On the nine GRCh38 datasets, the C to T and G to A frequencies measured on the alignments of BreWeRY differed from the simulated ones by 0.09 percentage points (root mean square error), against 0.16 for `bwa aln` with aDNA parameters (Supplementary Figure S14). On the yeast datasets with high damage, the error was larger for BreWeRY than for `bwa aln` (0.50 against 0.37).

Although BreWeRY performed well on these datasets, several limitations should be noted. First, our simulations only include substitutions; indels between the sample and the reference, regional variation of the mutation rate and structural variation were not simulated, and each dataset was aligned to the genome it was simulated from. On the teeth, there is no truth, and we could only count the reads aligned at each mapping quality and measure their damage pattern, their distribution over the chromosomes and their GC content. On V7T, the reads mapped by BreWeRY but not by `bwa aln` were richer in GC than those mapped by both. In the simulations, the gain of BreWeRY grew with the GC content of the reads with high damage, which is consistent with damaged endogenous reads, but its bacterial false positives were as rich in GC as the bacterial reads in general, so the simulations cannot tell these two explanations apart (Supplementary Section S4.14). Second, the bacterial reads carried the same damage as the endogenous reads, whereas in real samples part of the microbial DNA is recent and undamaged; damage-aware scoring could, therefore, separate them better than in our simulations, but we preferred not to rely on this. Third, on GRCh38, BreWeRY aligned more bacterial reads than `bwa aln` with aDNA parameters with the high damage profile, as many with the medium damage profile and fewer with the low damage profile. On T2T-CHM13, it aligned more with high damage and fewer with medium and low damage (Supplementary Section S4.11), and on the giant sequoia fewer at every damage level (Supplementary Section S4.10). On the GRCh38 dataset with medium divergence and high damage, it aligned 132 bacterial reads with a mapping quality of at least 25 against 38, that is 0.2 per 10,000 bacterial reads. These reads were short (39 bp on average on the datasets with high damage, against 56 bp for all bacterial reads) and carried about as many damage events as other bacterial reads of the same lengths, whereas those aligned by `bwa aln` carried fewer. We speculate that short bacterial reads match the reference by chance often enough for a few of them to be placed uniquely, and that `bwa aln` rejects most of them only because their damage events exceed its budget of differences. BreWeRY also placed slightly more endogenous reads wrongly than `bwa aln` with the low damage profile (19 against 12 reads over the three datasets) and on yeast (365 against 244 reads over the nine datasets), where it also placed fewer reads correctly with the low damage profile. On GRCh38, it placed correctly fewer of the 841 endogenous reads with three or more divergence substitutions than `bwa aln` (71.9% against 80.3%), which is consistent with its smaller budget of differences (Supplementary Section S4.13). Fourth, the damage model is estimated once per input and requires at least 10,000 informative reads (unique reads with a mapping quality of at least 25), below which the fixed model is used. Libraries with different treatments, such as with and without uracil-DNA-glycosylase, should, therefore, be aligned separately. Fifth, a read whose verification exceeds the work budget (`-max-work`) is reported at its best locus so far with a mapping quality of 0, or unmapped. These are mostly near-homopolymers on the RY alphabet and copies of repeats that differ by transitions, with $10^5$ to $10^7$ candidate positions. The default budget was chosen on development data only, where it changed at most

0.02% of the reads with a mapping quality of at least 25, and 0.03% of the reads of tooth V7T reached it. Lastly, BreWeRY inherits the backtracking search of `bwa aln`, whose cost grows with the number of allowed differences. Although it required less CPU time than `bwa aln` with aDNA parameters, it remains slower than seeded aligners such as Bowtie2 and strobealign-HRY (0.01 and 0.13 times the CPU time of `bwa aln` with aDNA parameters on GRCh38, against 0.37 for BreWeRY). It is, therefore, best suited for short molecules, which are precisely those that dominate aDNA libraries (Dabney et al., 2013; Glocke and Meyer, 2017).

We, therefore, recommend aligning aDNA with an aligner that scores damage separately from other differences rather than relaxing the parameters of a general-purpose aligner. BreWeRY accepts the options of `bwa aln` and the BAM files produced by leeHom, including merged reads and pairs, and replaces the `aln` and `samse`/`sampe` steps by a single command once its own index has been built. Users of single-stranded libraries should give `-ss-library`. In conclusion, we have shown that the differences between aDNA reads and the reference are dominated by damage, and that an index built on purines and pyrimidines, combined with a damage model estimated from the reads, aligns aDNA in less CPU time than `bwa aln` with aDNA parameters while placing more endogenous reads correctly on every GRCh38, T2T-CHM13 and giant sequoia dataset.

```
ExactSearch($W$)
    $k \leftarrow 0$; $l \leftarrow n$
    for $i \leftarrow L - 1$ down to $0$ do
        if $y(W[i]) = \mathrm{N}$ then return $\varnothing$
        $(k, l) \leftarrow \textsc{Ext}(k, l, y(W[i]))$; if $k > l$ then return $\varnothing$
    return $[k, l]$

CalculateBound($W$)
    $k \leftarrow 0$; $l \leftarrow n$; $z \leftarrow 0$
    for $j \leftarrow 0$ to $L - 1$ do
        $a \leftarrow \bar{y}(W[j])$    forward extension of $W$ as backward extension of its complement
        if $a \neq \mathrm{N}$ then $(k, l) \leftarrow \textsc{Ext}(k, l, a)$
        if $k > l$ or $a = \mathrm{N}$ then $k \leftarrow 0$; $l \leftarrow n$; $z \leftarrow z + 1$
        $\beta(j) \leftarrow z$

RYSearch($W$)
    $\beta \leftarrow \textsc{CalculateBound}(W)$; $s^* \leftarrow \infty$; $n^*_{diff} \leftarrow -1$; $c_1 \leftarrow 0$
    $\textsc{Push}(L, 0, n, 0, 0, 0, \mathsf{match})$
    while the queue is not empty do
        pop $(i, k, l, n_{mm}, n_{go}, n_{ge}, \sigma)$ of lowest score $r$    last in, first out within a score
        $K \leftarrow k_{RY}$
        if $r > s^*$ then
            if $r > s^* + s_{mm}$ or $c_1 > N_R$ then break
            $K \leftarrow \min(k_{RY}, n^*_{diff} + 1)$    reporting window
        $z \leftarrow K - (n_{mm} + n_{go} + n_{ge})$
        if $z < 0$ or ($i > 0$ and $z < \beta(i - 1)$) then continue
        if $i = 0$ then $\textsc{Verify}([k, l], \text{ path})$ (Figure S2); continue
        $i \leftarrow i - 1$; $q \leftarrow y(W[i])$
        if $z > 0$ and $\min(i, L - i) \geq i_{end} + n_{go} + n_{ge}$ then    indels
            if $\sigma = \mathsf{match}$ and $n_{go} < o$ then
                $\textsc{Push}(i, k, l, n_{mm}, n_{go} + 1, n_{ge}, \mathsf{ins})$    insertion
                for $a \in \{\mathrm{R}, \mathrm{Y}\}$ do $\textsc{Push}(i + 1, \textsc{Ext}(k, l, a), n_{mm}, n_{go} + 1, n_{ge}, \mathsf{del})$    deletion
            else if $\sigma = \mathsf{ins}$ and $n_{ge} < e$ then $\textsc{Push}(i, k, l, n_{mm}, n_{go}, n_{ge} + 1, \mathsf{ins})$
            else if $\sigma = \mathsf{del}$ and $n_{ge} < e$ then
                for $a \in \{\mathrm{R}, \mathrm{Y}\}$ do $\textsc{Push}(i + 1, \textsc{Ext}(k, l, a), n_{mm}, n_{go}, n_{ge} + 1, \mathsf{del})$
        if $z > 0$ then for $a \in \{\mathrm{R}, \mathrm{Y}\} \setminus \{q\}$ do    transversion or read N
            $\textsc{Push}(i, \textsc{Ext}(k, l, a), n_{mm} + 1, n_{go}, n_{ge}, \mathsf{match})$
        if $q \neq \mathrm{N}$ then $\textsc{Push}(i, \textsc{Ext}(k, l, q), n_{mm}, n_{go}, n_{ge}, \mathsf{match})$    RY match, damage is free
```

**Figure S1:** Exact search, lower bound and inexact search of one read. $y(\cdot)$ gives the RY symbol of a base and $\bar{y}(\cdot)$ that of its complement ($y(\mathrm{N}) = \bar{y}(\mathrm{N}) = \mathrm{N}$). $\textsc{Ext}(k, l, a)$ is the interval of Equations (S2) and (S3) and costs two rank queries. Push queues a state with the score of its counters and ignores empty intervals ($k > l$). $K$ is the budget of the popped state, $z$ the differences it has left and $\sigma$ its last operation. $o$, $i_{end}$ and $N_R$ are the values of `-o`, `-i` and `-R`, and $e$ is the maximum number of gap extensions (6 unless `-e` is given). The search is shown with backtracking, in the GAPE mode of `bwa aln` (`-e` not given). Omitted are the seed limit (`-l`, `-k`, applied to RY differences and inactive at `-l 16500`), the exact matching of the rest of $W$ once no difference is left, the pruning of children before they are queued, the limit `-d` on deletion extensions in large intervals, the cap `-m` on the queue and the early stop (see Section S1.4). The second, third and fourth do not change the alignments found (`-d` never applies in GAPE mode).

VERIFY($[k, l]$, path with $n_{ins}$ inserted and $n_{del}$ deleted bases)<br>
  $L_{ref} \leftarrow L + n_{del} - n_{ins}$<br>
  **for** each batch of at most 64 rows of $[k, l]$ **do**<br>
    locate the rows (Equation (S4), 16 interleaved walks); prefetch their reference bytes<br>
    **for** each located $p$ **do**<br>
      $pos \leftarrow p$ (reverse strand) **if** $p < |F|$, **else** $2|F| - p - L_{ref}$ (forward strand)<br>
      **if** $[pos, pos + L_{ref})$ crosses a contig end or the junction of $F$ and $\bar{F}$ **then continue**<br>
      **if** the path is ungapped **then** count $(n_{other}, n_{tv}, d, m)$ word by word against $F[pos, pos + L)$<br>
      **else** align by banded DP pinned at $pos$, after the bound of Myers (1999) with free damage<br>
      **if** ACCEPT **then** merge into the locus $(strand, pos)$; update $s^*$, $n^*_{diff}$ and $c_1$

ACCEPT($n_{other}, n_{tv}, n_{go}, n_{ge}, d, m$)<br>
  **if** $n_{tv} + n_{go} + n_{ge} > k_{RY}$ **then return** false    RY budget<br>
  $n_{diff} \leftarrow n_{other} + n_{go} + n_{ge}$<br>
  **return** $n_{diff} + d \leq D$ **or** ($n_{diff} \leq D$ **and** $P(X \geq d) \geq fnr$)    rules (a) and (b)

**Figure S2:** Verification and acceptance of the candidates of one interval of Figure S1. $n_{tv}$ is the number of transversions and read Ns, and $X$ the number of damage events over the $m$ sites that can carry damage. ACCEPT applies the RY budget and rules (a) and (b) (see Section S1.3).

ESTIMATEDAMAGE($U$)    $U$: the first $\min(10^6, |input|)$ units<br>
  $\theta \leftarrow (0.3, 0.1, 0.1)$; $\theta^* \leftarrow \theta$; $I \leftarrow 0$; $j \leftarrow 0$    fixed model; $j$: next unit of $U$<br>
  **loop**<br>
    $N \leftarrow 2{,}000$ **if** $I = 0$ **else** $N_{min}$    the first iteration is coarse<br>
    $m_x, d_x, m_\varnothing, d_\varnothing \leftarrow 0$; $u \leftarrow 0$    $u$: units aligned at $\theta$<br>
    **while** fewer than $N$ informative alignments have been counted **do**<br>
      **if** $u \geq |U|$ **then return** $\theta^*$    too few informative alignments<br>
      align the next $\min(4096, |U| - j, |U| - u)$ units of $U$ from $j$ at $\theta$<br>
      add the sites and events of their informative alignments to $m$ and $d$<br>
      advance $j$ and $u$; **if** $j = |U|$ **then** $j \leftarrow 0$<br>
    $\hat{\theta} \leftarrow \arg\max \ell$ (Equation (S11)) by coordinate ascent; $I \leftarrow I + 1$<br>
    **if** $I > 1$ **and** Equation (S12) holds **then return** $\theta$    keep this iteration's alignments<br>
    **if** $I > 1$ **then** $\theta^* \leftarrow \hat{\theta}$; **if** $I = 20$ **then return** $\hat{\theta}$<br>
    $\theta \leftarrow \hat{\theta}$; restart the engine with $\theta$

**Figure S3:** Estimation of the positional damage model (`-damage auto`, the default). $\theta = (\delta_{end}, \lambda, \delta_{floor})$, a unit is a single read or a pair, and $\delta_{end}$ and $\delta_{floor}$ are rounded to four decimals. Every unit of the input is then aligned at the returned $\theta$, except the unpaired units of a converged iteration, which keep their alignments.
